# C-fiber heat pain changes EEG responses to transcranial magnetic stimulation differently in the face, hand, and leg motor cortex

**DOI:** 10.64898/2026.12.20.775615

**Authors:** Negar Namdar, Marwa Ibrahim, Ava Manafi, Vimal Jai Kirithika Vimalanathan Sankarapandian, Alex Y Bekker, Elisa Kallioniemi

## Abstract

Acute pain alters motor evoked potentials, which combine cortical, spinal, and peripheral effects; whether pain changes the cortical response of different body-part representations of the primary motor cortex is unknown. Fourteen healthy adults received single transcranial magnetic stimulation pulses at 90% of resting motor threshold over the face, hand, and leg representations of the left primary motor cortex during electroencephalography. Three baseline blocks (32 °C) preceded three pain blocks of C-fiber-selective, ultra-slow sinusoidal heat (32.6–48.5 °C) to the corresponding skin; each pulse followed a heat peak by ∼1 s. Evoked potentials and oscillations were compared with cluster-based permutation tests. Peak pain was moderate, similar at all sites (mean 4.4–5.5 of 10; p = .14), and stable within blocks. Over the left dorsolateral prefrontal cortex, the evoked potential changed in the N45 window after face stimulation and in the N100 window after hand and leg stimulation (p = .003–.007). Inter-trial coherence was lower during pain after hand stimulation (beta and broadband, over most of the scalp; p < .001; beta decrease in 13 of 14 participants) and leg stimulation (beta, broadband, and theta; p = .004–.009), but not after face stimulation; the theta change differed between sites (p = .039). At the stimulated hand representation, the N100 was smaller (Cohen’s dz = 1.12) and the N45 larger (dz = −0.62) during pain. Despite similar pain, its effect on the cortical response depended on the stimulated representation. Pain effects measured at the hand representation may not generalize to other body parts.

## 1. Introduction

Acute pain has an influence over the primary motor cortex (M1) (Mercier and Léonard 2011), and transcranial magnetic stimulation (TMS) of the M1 combined with electromyography (EMG) has been widely used to study the connection (Burns et al. 2016; Chowdhury et al. 2022; Rohel et al. 2021). Pain in the hand typically reduces motor evoked potentials (MEPs), whether induced by contact heat (Mercier et al. 2016), cutaneous capsaicin (Wittkopf et al. 2023) or intramuscular hypertonic saline (Nishi et al. 2024; Winther et al. 2025). Outside the hand, the effect is less uniform. MEPs recorded from a hand muscle were reduced by pain in the hand but not in the knee (Neige et al. 2022; Rice et al. 2021), whereas MEPs from the vastus lateralis increased with both knee and hand pain (Rice et al. 2021). In the leg, contact heat over the tibialis anterior reduced its MEPs (Billot et al. 2018), whereas quadriceps pain increased them (Elder et al. 2025), and hamstring pain produced facilitation in about half of participants and depression in the other half (Cavaleri et al. 2023; Suhood et al. 2024). In the face, prolonged jaw-muscle pain depressed masseter MEPs in some individuals and facilitated them in others (Chowdhury et al. 2025). Responses also vary with kinesiophobia (Duport et al. 2022). MEPs, moreover, reflect the net sum of cortical, spinal, and peripheral activity, so they cannot show at which level pain acts, and they restrict investigation to the motor output of M1 (Chowdhury et al. 2023).

Electroencephalography (EEG) and magnetoencephalography studies show that pain is accompanied by changes in neuronal oscillations and synchrony at several frequencies (Ploner et al. 2017). During tonic heat pain, alpha and beta power decrease over the sensorimotor cortex contralateral to the stimulated hand (Nickel et al. 2017, 2020), whereas subjective pain intensity is encoded by gamma oscillations over the medial prefrontal cortex (Nickel et al. 2017; Schulz et al. 2015), and slower sensorimotor alpha activity before pain predicts higher sensitivity to prolonged pain (Furman et al. 2018, 2020). Slow, periodic heating of the skin evokes EEG activity conveyed essentially by C fibers, which peaks 1.0 ± 0.3 s after each heat peak and periodically modulates theta, alpha, and beta power (Colon et al. 2017). These findings are good indicators of pain timing and the related brain areas. EEG alone, however, cannot show how pain changes the response of a specific cortical area (Hernandez-Pavon et al. 2023). Most of this evidence comes from resting-state or ongoing recordings, which are not designed to reveal the oscillatory dynamics of a particular region (De Martino et al. 2024), and pain-evoked potentials mainly reflect quickly adapting Aδ input unless C-fibers are isolated (Colon et al. 2017), with a large part of the response related to stimulus saliency rather than to nociception specifically (Mouraux and Iannetti 2009).

Combining TMS with EEG overcomes both limitations. Rather than recording ongoing activity or the response to the painful stimulus, it records the response of a chosen cortical area to a brief, focal perturbation: the pulse activates the stimulated area, and the evoked activity spreads within milliseconds to connected regions, including the opposite hemisphere (Ilmoniemi et al. 1997). The resulting TMS-evoked potential (TEP) can be quantified locally, over electrodes near the stimulated site, or globally as the global mean field power (GMFP), the spatial standard deviation (SD) of the potential across all electrodes (Kähkönen et al. 2004; Tremblay et al. 2019). Individual TEP components are associated with specific neurotransmitter systems: the N45 is increased by positive modulators of GABA_A_ receptors (Premoli et al. 2014) and by an NMDA-receptor antagonist (Belardinelli et al. 2021), and the N100 by the GABA_B_ agonist baclofen (Premoli et al. 2014). TMS also evokes oscillations: stimulation of M1 transiently synchronizes beta-band activity near the stimulated site (Paus et al. 2001), and each cortical area responds at its own natural frequency (Rosanova et al. 2009). These oscillations can be described by two complementary measures (Tremblay et al. 2019). Event-related spectral perturbation (ERSP) is the change in total oscillatory power, including activity that is not phase-locked to the pulse, whereas inter-trial coherence (ITC) is the consistency of the oscillatory phase across trials, that is, how reproducibly the response is timed from one pulse to the next. TMS-EEG can therefore assess both the power and the phase synchronization of the response of a specific cortical region (Hernandez-Pavon et al. 2023).

A few studies have used TMS-EEG during experimental pain, all during tonic heat applied to the forearm and all stimulating the hand or forearm representation of M1; one dataset also stimulated the dorsolateral prefrontal cortex (DLPFC) (Chowdhury et al. 2023; De Martino et al. 2023). With TMS at 110% of resting motor threshold (rMT), pain increased the amplitude of the N45, and a larger increase was associated with higher pain ratings; the N45 increase was replicated in three experiments and was not explained by sensory potentials or by reafferent feedback from muscle twitches (Chowdhury et al. 2023). With TMS of M1 at 90% rMT (and of the DLPFC at 110% rMT) and compared with a non-painful warm condition, pain instead reduced the early TEP after stimulation of both M1 (an effect carried by the P30) and the DLPFC, but reduced GMFP only after M1 stimulation (De Martino et al. 2023). In the same paradigm, pain reduced alpha power near the stimulated M1 and alpha phase synchronization over parietal–occipital regions, the latter correlating with individual pain thresholds, whereas after DLPFC stimulation it only reduced low-beta power locally (De Martino et al. 2024). TMS-evoked oscillations may also be clinically relevant: in chronic pain, lower alpha ERSP and ITC over M1 before treatment predicted a better response to repetitive TMS of M1 (De Martino et al. 2026). These studies show that pain alters TMS-evoked activity, but they differ in which components change and in which direction, so how pain affects the response of M1 is not yet settled.

All of these studies probed the hand or forearm representation of M1, yet pain may affect the face, hand and leg representations differently. In MEP studies, the pain-related reduction in corticospinal excitability depended on where the pain was: it was found for pain in the hand and face but not, in the few studies available, for pain in the lower limb (Rohel et al. 2021). The cortical representations also differ: transcallosal inhibition is present between the hand representations of the two hemispheres but absent between the face representations (Ginatempo et al. 2025). Even without pain, single TMS pulses at 90% rMT evoke different TEPs and oscillatory responses in the face, hand, and leg representations (Namdar et al. 2026). The skin of the three sites differs as well; thermal and mechanical thresholds are generally lowest at the face, intermediate at the hand and highest at the foot (Rolke et al. 2006a; Rolke et al. 2006b), and facial skin is densely innervated (Nolano et al. 2013). Whether pain changes TMS-evoked activity in the same way in the face, hand, and leg representations has not been tested.

The pain models used so far also leave open which nociceptive input drives these effects. Noxious heat activates both thinly myelinated Aδ and unmyelinated C nociceptors, which give rise to a fast, well-localized first pain and a slower, burning second pain, respectively (Price et al. 1977; Price and Dubner 1977). In hairy skin, Aδ heat nociceptors with a median heat threshold of about 46 °C respond with a mean latency of about 120 ms (Treede et al. 1995), so the tonic contact heat of 45–46 °C used in previous TMS-EEG studies can engage both fiber classes. First and second pain are also represented differently in the cortex; first pain mainly in the primary somatosensory cortex, and second pain in the anterior cingulate cortex (Ploner et al. 2002). Slow sinusoidal heating, by contrast, evokes cortical responses conveyed essentially by C fibers, with a predictable peak about 1 s after each heat peak (Colon et al. 2017). This allows a C-fiber-selective pain to be applied repeatedly and TMS to be timed to its expected cortical response, which previous studies, using constant heat and TMS timed independently of it, did not do.

This study therefore asked whether sustained, C-fiber-selective heat pain changes the response of M1 to TMS, and whether this change differs between body-part representations. Healthy participants received slow sinusoidal heat and single TMS pulses at 90% rMT over the face, hand, and leg representations of the left M1. Each pulse was delivered about 1 s after a heat peak, when the C-fiber cortical response is expected (Colon et al. 2017), and was compared with a Baseline condition using the same pulse timing without painful heat. The TEP was quantified locally and globally (GMFP), and the TMS-evoked oscillations as ERSP and ITC. Because previous studies disagree on which components change and in which direction, no direction of change was predicted; the hypothesis was that C-fiber pain would affect TMS-evoked activity differently in the three body-part representations.

## 2. Materials and Methods

### 2.1. Participants

Fourteen healthy right-handed adults (4 female and 10 male participants; age 23.4 ± 5.5 years, range 19–40) participated. Sex was self-reported in the study questionnaire. Exclusion criteria were contraindications to TMS (personal or family history of epilepsy or seizures, implanted electronic devices or non-removable metal in the head, head injury with loss of consciousness) (Rossi et al. 2021; Rossini et al. 2015), a psychiatric or neurological disorder, chronic pain, migraine or frequent severe headaches, Raynaud’s syndrome, skin lesions at the stimulation sites, pregnancy or breastfeeding, and inability to detect a warm or cool stimulus during screening. All participants gave written informed consent. The study was approved by the Institutional Review Board of New Jersey Institute of Technology (IRB# 2508057721, approved 22 October 2025) and conducted in accordance with the Declaration of Helsinki.

### 2.2. Questionnaires and thermal thresholds

Before any experimental procedure, participants completed the Positive and Negative Affect Schedule (PANAS; Watson et al. 1988) and the Pain Catastrophizing Scale (PCS; Sullivan et al. 1995). Warm detection thresholds (WDT) and heat pain thresholds (HPT) were measured with a TSA-II AIR NeuroSensory Analyzer (Medoc, Ramat Yishai, Israel; 30 × 30 mm contact thermode) by the method of limits, at the three skin sites that were later heated: the wrist of the right hand, the midpoint of the right tibialis anterior, and the right side of the chin (mentalis muscle). From 32 °C, the temperature rose at 1 °C/s until the participant pressed a button at the first sensation of warmth or pain. Trials were separated by 30 s of rest; the first of four trials were discarded, and the remaining three were averaged. Thresholds were measured after the Baseline blocks (see Section 2.4).

### 2.3. TMS and EEG recordings

EEG was recorded with a 64-channel TMS-compatible system (NeurOne, Bittium, Oulu, Finland; 10–20 layout) at 5000 Hz, with impedances below 5 kΩ and the online reference at FCz electrode. EMG was recorded from the first dorsal interosseous (FDI), tibialis anterior, and mentalis muscles (D360R amplifier, Digitimer, Welwyn Garden City, UK). To reduce auditory responses to the coil click, participants wore earplugs through which white noise was played at a comfortable level (Hernandez-Pavon et al. 2023; ter Braack et al. 2015).

Single TMS pulses were delivered with a figure-of-eight coil connected to a MagPro X100 with MagOption stimulator (MagVenture, Farum, Denmark), inducing a posterior-to-anterior current. The coil position was guided and monitored with neuronavigation (BrainSight 2, Rogue Research, Montreal, QC, Canada; Montreal Neurological Institute (MNI) template). The hotspots of the right FDI (hand), mentalis (face), and tibialis anterior (leg) were defined as the scalp positions evoking the largest MEPs (Fig. 1). At each hotspot, the rMT, defined as the lowest stimulation intensity (as a percentage of maximum stimulator output, %MSO) evoking MEPs in the resting target muscle with 50% probability, was determined using the adaptive maximum-likelihood threshold-hunting procedure implemented in the TMS Motor Threshold Assessment Tool 2.0 (Awiszus 2003, 2011). All experimental pulses were delivered at 90% rMT of the stimulated site.

**Fig. 1.**
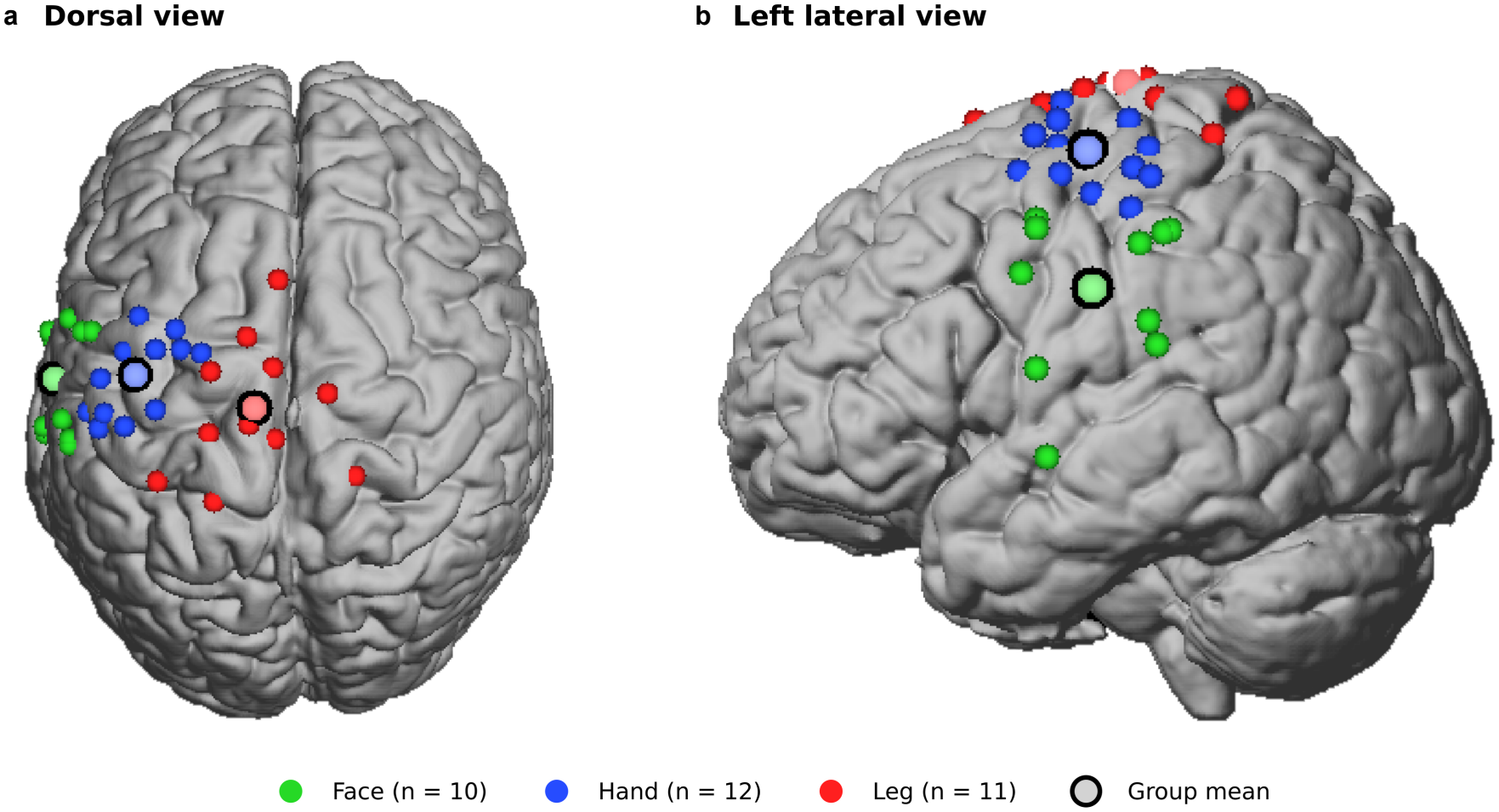
Stimulation sites. Neuronavigated stimulation sites of the face (green), hand (blue), and leg (red) representations of M1, shown on the MNI template brain in (**a**) dorsal and (**b**) left lateral view. Each small sphere is one participant’s site: the mean coil position recorded by the neuronavigation system during stimulation (MNI space), projected to the nearest point of the cortical surface. Large outlined spheres show the group mean of each site (face: −64, −13, 34; hand: −42, −12, 65; leg: −10, −21, 81). Sites without a valid neuronavigation record are not shown (face n = 10, hand n = 12, leg n = 11 of 14). One participant had no neuronavigation record. Abbreviations: M1, primary motor cortex; MNI, Montreal Neurological Institute

### 2.4. Heat stimulation and experimental procedure

Sustained, C-fiber-selective nociceptive input was induced with ultra-slow sinusoidal heat (Colon et al. 2017), delivered with the same thermode to the skin site of the stimulated representation. The temperature oscillated between 32.6 and 48.5 °C with a period of about 8 s (≈0.125 Hz; Fig. 2), slower than the 0.2 Hz used by Colon et al. (2017), at which an A-fiber conduction block left both the percept and the EEG response unchanged. Each Pain block comprised 100 heat cycles in four runs of 25 cycles (≈3.3 min each). After each run, during a ≈2.8 min break, participants rated the maximal and minimal pain of the heat cycle on a 0–10 numerical rating scale (NRS) and chose a descriptor of the pain quality by describing it as pricking, pressing, or dull (Beissner et al. 2010).

**Fig. 2.**
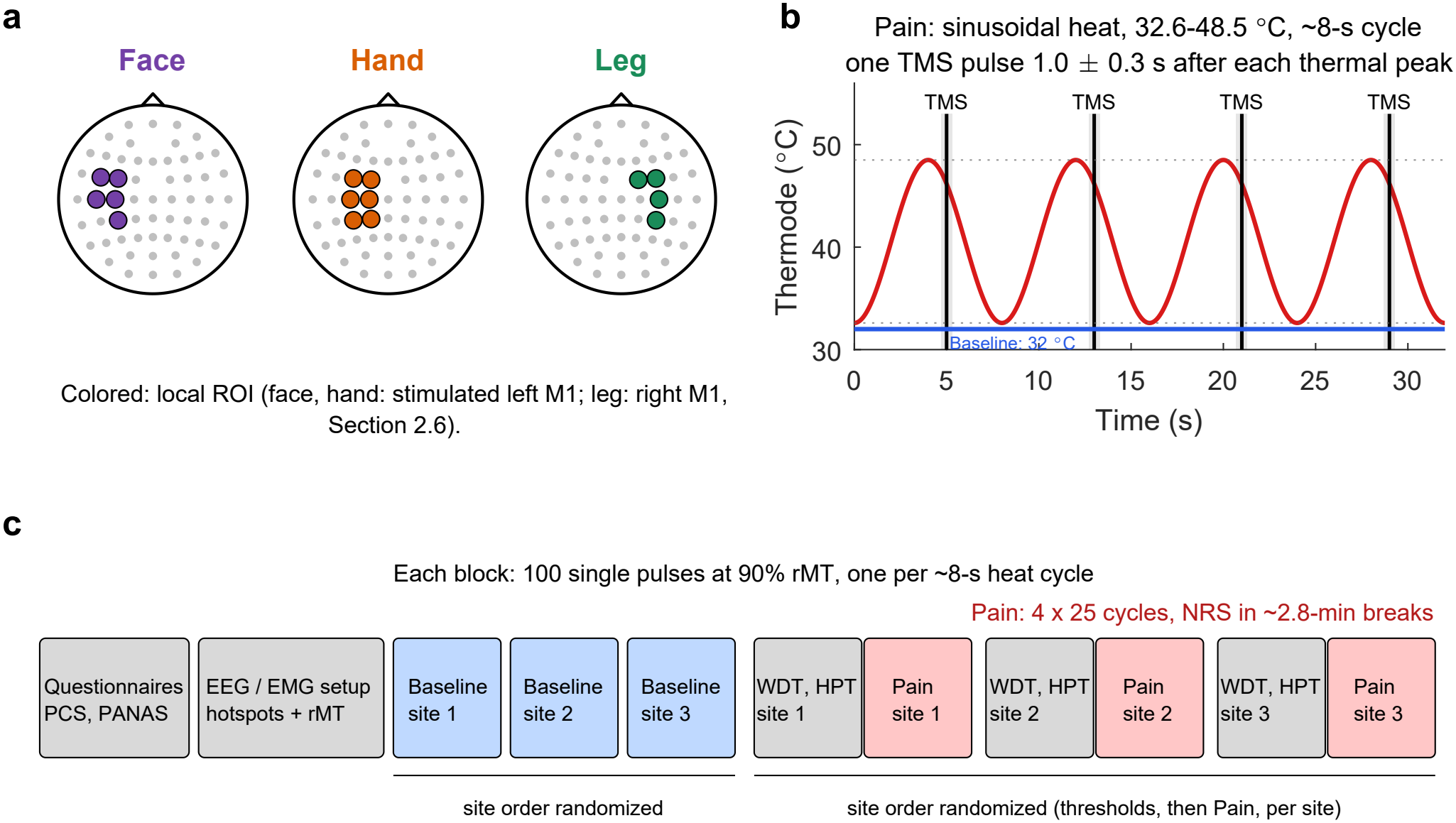
Electrode regions of interest (ROIs), heat paradigm, and session structure. **(a)** Electrode regions of interest (ROIs). Colored electrodes show the local ROI of each site: over the stimulated left primary motor cortex (M1) representation for the face (FC3, C3, C5, FC5, CP3) and hand (C1, C3, FC1, FC3, CP1, CP3), and over the right M1 for the leg (FC2, FC4, C4, CP4; see Section 2.6). **(b)** During Pain blocks, the thermode followed a sinusoid between 32.6 and 48.5 °C with a period of ∼8 s (≈0.125 Hz; red). One single TMS pulse was delivered 1.0 ± 0.3 s after each thermal peak (black lines; gray shading shows the jitter window). During Baseline blocks, the thermode was held at 32 °C (blue). **(c)** Session structure. After the questionnaires, electroencephalography (EEG) and electromyography (EMG) setup, and hotspot and resting motor threshold (rMT) determination, participants completed three Baseline blocks; thermal thresholds were measured before their own Pain block. Site order was randomized within each condition. Each block contained 100 transcranial magnetic stimulation (TMS) pulses at 90% rMT. Pain blocks were divided into four runs of 25 heat cycles, with a ∼2.8 min break after each run for pain ratings. Abbreviations: HPT, heat pain threshold; NRS, numerical rating scale; PANAS, Positive and Negative Affect Schedule; PCS, Pain Catastrophizing Scale; WDT, warm detection threshold

One TMS pulse was delivered in each heat cycle, 1.0 ± 0.3 s after the temperature peak, when the C-fiber-related cortical response is expected (Colon et al. 2017); a custom Python script triggered the stimulator via a TTL module. The median inter-pulse interval was 7.96 s (5th–95th percentile 7.60–8.59 s). In the Baseline blocks, the same pulse schedule was used with the thermode in place on the same skin site and held at 32 °C, close to skin temperature, so that thermode contact was the same in both conditions and only the heat differed. Each block contained 100 TMS pulses.

The session started with the questionnaires, EEG and EMG preparation, hotspot mapping, and rMT determination. Three Baseline blocks followed, one per site in randomized order, then the thermal thresholds followed by their own Pain block, again one per site in randomized order (Fig. 2). All Baseline blocks therefore preceded all Pain blocks.

### 2.5. EEG preprocessing

Data were analyzed in MATLAB R2023a (MathWorks, Natick, MA, USA) with EEGLAB 2025.0.0 (Delorme and Makeig 2004) and TESA 1.1.1 (Rogasch et al. 2017), following established TMS-EEG procedures (Rogasch et al. 2014, 2017). Pulses were detected on the electrode closest to the coil (C3, C5, and Cz for the hand, face, and leg sites), and the data were epoched from −1000 to 1000 ms. Data from −2 to 10 ms were removed and interpolated (cubic interpolation), the data were down-sampled to 1000 Hz, channels with abnormal kurtosis (> 5 SD) were removed, and trials with abnormal joint probability (> 5 SD) were rejected. Independent component analysis (FastICA; Hyvärinen and Oja 2000; Korhonen et al. 2011) was run twice. The first round removed TMS-evoked muscle components. Data from −2 to 15 ms were then interpolated and filtered (1–100 Hz band-pass and 58–62 Hz band-stop; fourth-order zero-phase Butterworth). The second round removed blink, eye-movement, persistent-muscle, electrode-noise, and decay components, identified with TESA’s semi-automated classification and verified by inspecting each component’s topography and time course (Rogasch et al. 2017). Removed channels were interpolated with spherical splines, and the data were re-referenced to the common average (62 channels).

### 2.6. TEPs

Epochs were averaged for each participant, site, and condition and baseline-corrected to −100 to −10 ms, a window that excludes the interpolated period (Hernandez-Pavon et al. 2023). The local ROI TEP was the mean of the electrodes over the stimulated representation for the face and hand and over the right M1 for the leg (face: FC3, C3, C5, FC5, CP3; hand: C1, C3, FC1, FC3, CP1, CP3; leg: FC2, FC4, C4, CP4; Fig. 2a). The leg representation lies on the mesial surface of the hemisphere, where generators can be oriented horizontally and project to the scalp over the opposite hemisphere, known as “paradoxical lateralization” (Baumgärtner et al. 1998; Cruse et al. 1982; Lesser et al. 1987). The leg ROI was therefore placed over the right M1, at the central electrodes of the right-hemisphere cluster in the leg Pain − Baseline map at the 114-ms GMFP peak (Online Resource 1, Fig. S1c). Because these electrodes were selected from the Pain − Baseline contrast, tests of the leg local ROI around 114 ms are not independent of the selection. To check this, the leg TEP was also tested at an ROI selected independently of the contrast: the four electrodes with the most negative potential among the right fronto-central, central, and centro-parietal electrodes at the N100 of the leg TEP averaged over Baseline and Pain (114 ms; FC2, FC4, FC6, C2). GMFP was the SD of the potential across all electrodes at each time point. The same TEP analyses were also carried out at Cz (Online Resource 1, Fig. S2) and at electrodes over the left DLPFC (F3, F1, F5, AF3); this DLPFC ROI is a recording site for the response to M1 stimulation, not a stimulation target or a source estimate.

The N45 and N100 amplitudes were the most negative values of the local ROI TEP at 35–55 and 80–140 ms. The N45 latency was the deepest trough within ±20 ms of the peak of the grand-average ROI TEP pooled over conditions. N100 latencies were picked semi-automatically on each participant’s ROI TEP, with the selection snapped to the nearest local minimum. Scalp maps (TEP averaged over ±5 ms) were drawn at latencies chosen independently of the condition contrast: the six largest peaks (15–300 ms) of the GMFP pooled over conditions, of which the five before 200 ms are shown (Online Resource 1, Fig. S1), and the P30, N45, P60, and N100 peaks of the local ROI TEP, identified separately in the Baseline and Pain grand averages (N100 window, 80–130 ms).

### 2.7. TMS-evoked oscillations

For the time-frequency analysis, single trials were convolved with complex Morlet wavelets (3.5 cycles, 4–45 Hz in 1-Hz steps). Because ITC depends on the number of trials, the same number of randomly selected trials (the smallest count across a participant’s six datasets; 76–90 trials) was used for every site and condition of a participant. At each electrode, the ERSP was the trial-averaged power in dB relative to the pre-stimulus mean (−600 to −200 ms for 8–45 Hz; −650 to −350 ms for 4–7 Hz), and the ITC was the length of the mean unit phase vector across trials, from 0 (random phase) to 1 (identical phase in every trial). Values were averaged within theta (4–7 Hz), alpha (8–12 Hz), beta (13–29 Hz), gamma (30–45 Hz), and broadband (8–45 Hz) ranges and over the local ROI; in Online Resource 1, also at Cz, the DLPFC ROI, a parieto-occipital ROI pooling the clusters of De Martino et al. (2024) (POz, Oz, PO3, PO4, PO7, O1, PO8, O2), and the whole scalp. The wavelets spread activity in time (±2 SD ≈ ±280 ms at 4 Hz and ±140 ms at 8 Hz), so the onsets of theta and alpha effects are not interpretable.

### 2.8. Statistical analysis

Questionnaire, threshold, rMT, and rating data were compared between sites with Friedman tests (effect size Kendall’s W) and pairwise Wilcoxon signed-rank tests, and ratings across the four rating points of a block with Friedman tests.

TMS-evoked activity was tested at two levels. (1) Whole-scalp effects were tested with cluster-based permutation tests (Maris and Oostenveld 2007) in FieldTrip, over all 62 electrodes and 15–300 ms for the TEP and 15–350 ms for the band-averaged ERSP and ITC. Neighbors were defined by triangulation; samples with p < .05 were clustered over at least two neighboring electrodes and adjacent time points, clusters were scored by the sum of their statistics, and p values were obtained from 10,000 Monte Carlo permutations. The site-dependence of the pain effect was tested by comparing the Pain − Baseline difference across the three sites with a dependent-samples F statistic (one-tailed), and Pain was compared with Baseline within each site with a dependent-samples t statistic (two-tailed). These tests control the family-wise error rate over electrodes and time points and are the basis for the conclusions about the pain effect at each site; for ERSP and ITC, a Bonferroni threshold over the 40 tests (2 measures × 5 bands × 4 tests; p < .00125) is also reported. (2) At the ROIs, Pain and Baseline, and the Pain − Baseline change between pairs of sites, were compared with paired-sample t-tests at every time point from 15 to 350 ms (1 ms for the TEP and GMFP, the sampling interval of the data; 5 ms for ERSP and ITC, whose wavelet estimates are smoothed over at least ±12 ms, one SD of the 45-Hz wavelet, so that finer steps would add no independent information). Consecutive points with p < .05 were grouped into segments, for which the peak t, the minimum p, the mean difference, and Cohen’s d_z_ (mean paired difference divided by the SD of the differences) are reported; d_z_ is also reported for the peak and latency comparisons. These tests, the electrode-wise comparisons of the scalp maps, and the N100 amplitude and latency comparisons (paired-sample t-tests, with Wilcoxon signed-rank tests as a check) were not corrected for multiple comparisons and are exploratory. The whole-scalp F test found no site-dependent cluster (see Section 3.3), so differences in the pain effect between sites are described from the point-by-point comparisons between pairs of sites. Time points before 15 ms were not tested.

GMFP averaged over 15–300 ms was compared between Pain and Baseline with Wilcoxon signed-rank tests, and its Pain − Baseline change between sites with a Friedman test. Because all Baseline blocks preceded all Pain blocks, the GMFP change was related to the position of the site’s Pain block with a repeated-measures correlation (Bakdash and Marusich 2017), which accounts for each participant contributing all three sites, and its dependence on response size was tested with Oldham’s method (Oldham 1962), correlating the change with the mean of Baseline and Pain. The analyses of interhemispheric signal propagation (ISP) and of individual differences in the ITC change are described in the Supplementary Methods (Online Resource 1). Significance was set at p < .05; in the figures, * p < .05, ** p < .01 and *** p < .001.

## 3. Results

### 3.1. Sustained C-fiber heat produced comparable pain across the face, hand, and leg

Before the TMS-EEG blocks. Pain catastrophizing was low to moderate (PCS 16.6 ± 9.1, range 0–29; maximum possible 52; Fig. 3a), and positive affect exceeded negative affect (PANAS positive 35.7 ± 7.1, negative 18.9 ± 7.8; Fig. 3b). rMT differed between sites (face 47.8 ± 14.4, hand 49.3 ± 6.3, leg 75.3 ± 11.5 %MSO; χ²(2) = 16.15, p < .001; Fig. 3c). Leg rMT was higher than face and hand rMT (both p < .001), and face and hand did not differ (p = .81; Wilcoxon signed-rank tests).

**Fig. 3.**
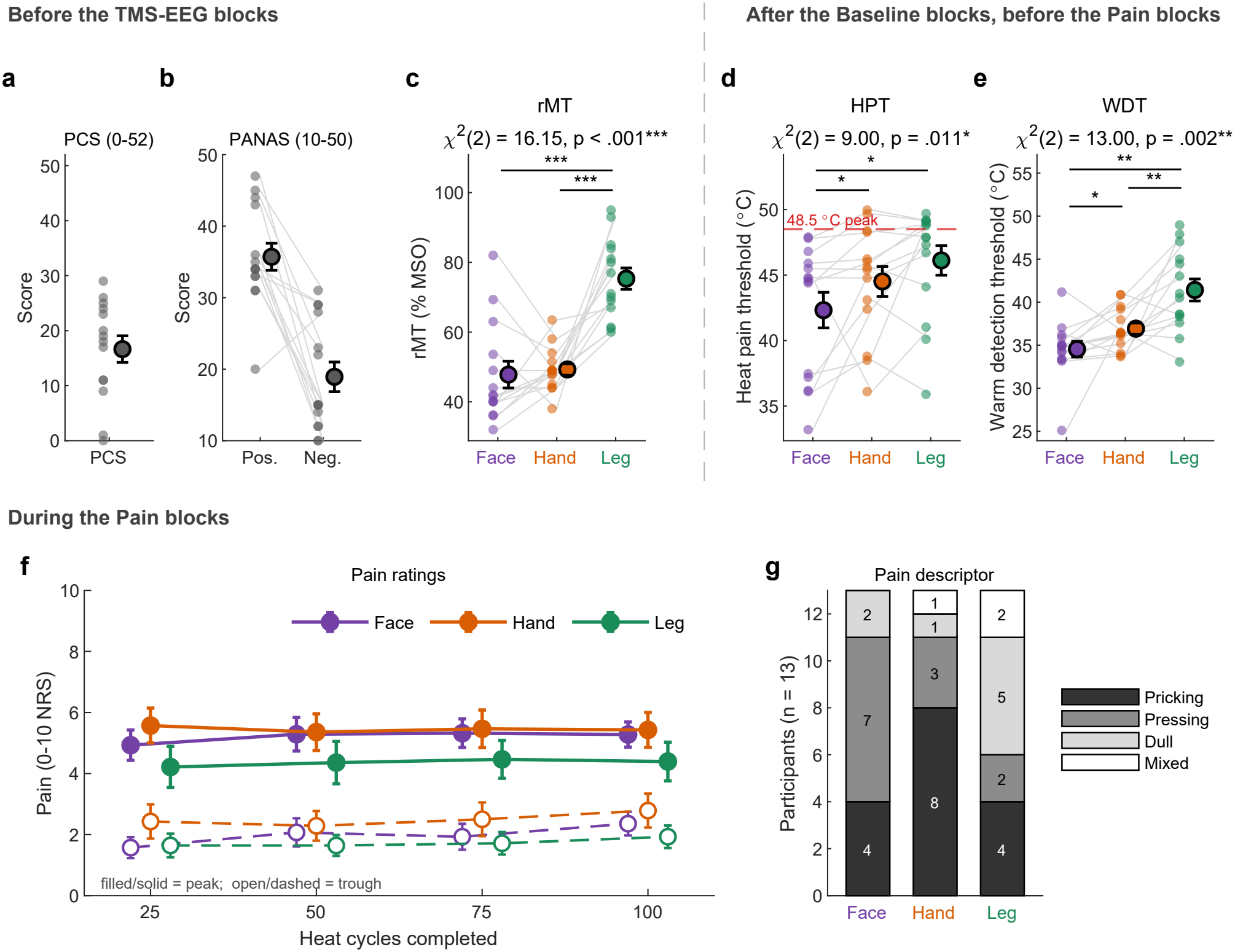
Sustained C-fiber heat stimulation produced stable, moderate pain at all three body sites. Before the TMS-EEG blocks (a–c). **(a)** Pain Catastrophizing Scale (0–52) and **(b)** Positive and Negative Affect Schedule (10–50 per subscale), one value per participant. **(c)** Resting motor threshold (% maximum stimulator output) at each site. **After the Baseline blocks, before the Pain blocks (d, e)**. **(d)** Heat pain threshold and **(e)** warm detection threshold at each site; the dashed red line in **(d)** marks the 48.5 °C peak of the heat cycle. In c–e, small symbols and gray lines show individual participants and large symbols the mean ± SE (n = 14); Friedman tests across sites are given above each panel, and brackets mark pairwise Wilcoxon signed-rank tests with p < .05. **During the Pain blocks (f, g). (f)** Pain ratings (0–10 numerical rating scale) collected after 25, 50, 75, and 100 heat cycles, for the peak (filled symbols, solid lines) and trough (open symbols, dashed lines) of the heat cycle. Symbols are offset horizontally for visibility. Mean ± SE, n = 14. **(g)** Pain descriptors: for each participant and site, the descriptor chosen most often over the four ratings; participants who chose two descriptors equally often are shown as mixed (n = 13; one participant gave no descriptors). * p < .05, ** p < .01, *** p < .001 (uncorrected). The paradigm and electrode regions of interest are shown in Fig. 2 (Methods). Abbreviations: EEG, electroencephalography; HPT, heat pain threshold; MSO, maximum stimulator output; Neg., negative affect; NRS, numerical rating scale; PANAS, Positive and Negative Affect Schedule; PCS, Pain Catastrophizing Scale; Pos., positive affect; rMT, resting motor threshold; SE, standard error of the mean; TMS, transcranial magnetic stimulation; WDT, warm detection threshold

After the Baseline blocks, before the Pain blocks.

Thermal thresholds were measured after all three Baseline blocks (see Section 2.4). HPTs differed between sites (face 42.3 ± 5.1 °C, hand 44.5 ± 4.3 °C, leg 46.1 ± 4.2 °C; χ²(2) = 9.00, p = .011, Kendall’s W = .32; Fig. 3d). The face threshold was lower than the hand (p = .017) and leg thresholds (p = .011), and hand and leg did not differ (p = .19). The 48.5 °C peak was at or below the participant’s HPT in 2 of 14 participants at the hand and 6 of 14 at the leg, and in none at the face. All eight of these participant–site pairs nevertheless reported pain at the heat-cycle peak (mean peak ratings 1.25–8.0). WDTs also differed between sites (face 34.5 ± 3.4 °C, hand 36.9 ± 2.4 °C, leg 41.4 ± 4.8 °C; χ²(2) = 13.00, p = .002; face vs hand p = .035, face vs leg p = .001, hand vs leg p = .005; Fig. 3e).

#### During the Pain blocks

All 14 participants completed the Baseline and Pain blocks at all three sites, and none missed a pain rating. The protocol was tolerated well. Peak pain during the heat cycle was moderate at every site (face 5.20 ± 1.67, hand 5.46 ± 2.12, leg 4.36 ± 2.38; mean ± SD, 0–10 NRS). Trough pain was lower (face 1.98 ± 1.31, hand 2.50 ± 1.95, leg 1.73 ± 1.28; Fig. 3f). Ratings did not change across the four rating points within a block, for peak pain (Friedman tests: face χ²(3) = 2.68, p = .44; hand χ²(3) = 1.06, p = .79; leg χ²(3) = 0.61, p = .90) or trough pain (face χ²(3) = 5.75, p = .12; hand χ²(3) = 7.15, p = .067; leg χ²(3) = 3.45, p = .33). Pain did not differ between sites, for peak (χ²(2) = 3.96, p = .14, Kendall’s W = .14) or trough ratings (χ²(2) = 0.12, p = .94). The most frequent descriptor over each participant’s four ratings differed by site: “pricking” at the hand (8/13 participants), “pressing” at the face (7/13) and “dull” at the leg (5/13; Fig. 3g). Three participant–site pairs used two descriptors equally often (hand 1, leg 2) and were counted as mixed. One participant gave no descriptors.

### 3.2. Pain reduced the response around N100 and the late GMFP after hand and leg, but not face stimulation

#### Waveforms at each site

TMS evoked a clear response at all three sites, with the same components in both conditions (Fig. 4) (Farzan and Bortoletto 2022).

**Fig. 4.**
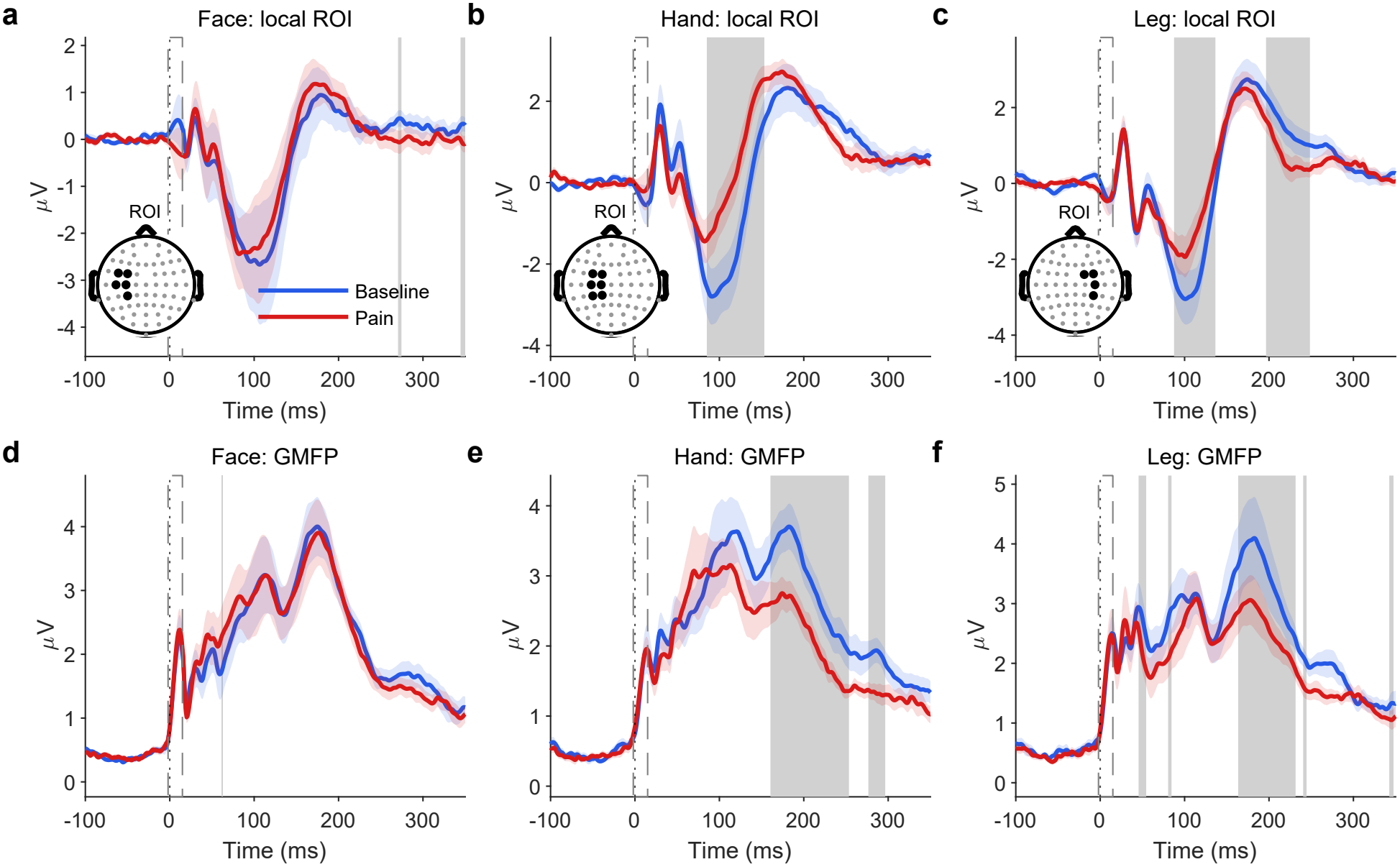
TMS-evoked potentials (TEPs) and global mean field power (GMFP) during Baseline and Pain at the face, hand, and leg motor representations. (a–c) Local region-of-interest (ROI) TEP for the face (a), hand (b), and leg (c) sites. Each is the mean of the local ROI electrodes (see Fig. 2a; for the leg, over the right M1, see Section 2.6). (d–f) GMFP, the standard deviation across all 62 electrodes, for the same sites. **Traces:** Baseline in blue, Pain in red. Lines show the group mean and shading ± SE (n = 14). **Statistics:** Pain and Baseline were compared with a two-tailed paired-sample t-test at every millisecond from 15 to 350 ms. Gray bands mark time points with p < .05 (uncorrected). **Preprocessing window:** the dashed box marks the −2 to 15 ms window that was removed and interpolated during preprocessing; it was not tested. **Baseline correction:** −100 to −10 ms. The head at the lower left of panels a–c marks the local ROI electrodes in black. Abbreviations: M1, primary motor cortex; SE, standard error of the mean; TMS, transcranial magnetic stimulation

Face: the local ROI TEP showed small P30, N45 and P60 peaks, followed by a large, broad N100 and a P180 (Fig. 4a).

Hand: the local ROI TEP showed P30, N45, P60, N100 and P180 peaks (Fig. 4b). Leg: the local ROI TEP showed P30, N45, P60, N100 and P180 peaks (Fig. 4c).

GMFP: at every site, GMFP had two main peaks, at ∼115 ms and ∼175–185 ms (grand average pooled over Baseline and Pain; Fig. 4d–f).

#### Face

Point-by-point paired t-tests (15–350 ms) showed no difference between Pain and Baseline in GMFP (Fig. 4d). The local ROI TEP differed only in one brief segment at 345–350 ms (6 ms; peak t(13) = −3.09, p = .009; Fig. 4a). The N100 amplitude did not differ (Baseline −3.58 ± 4.67 µV, Pain −3.43 ± 4.15 µV; t(13) = 0.26, p = .80), and neither did the N45 amplitude (Baseline −1.22 ± 2.81 µV, Pain −0.99 ± 2.87 µV; t(13) = 0.55, p = .59). N100 latencies are reported in Results, N100 latency.

#### Hand

The local ROI TEP differed in one segment, at 86–153 ms: Pain > Baseline (peak t(13) = 5.27, p < .001; mean difference +1.74 ± 1.17 µV, d_z_ = 1.49; Fig. 4b). It spans the N100 and its return to baseline. During Pain, the N100 was smaller (Baseline −3.77 ± 2.78 µV, Pain −1.90 ± 2.07 µV; t(13) = 4.18, p = .001, d_z_ = 1.12). The N45 was larger (more negative) during Pain (Baseline −0.12 ± 1.83 µV, Pain −0.92 ± 1.46 µV; t(13) = −2.32, p = .037, dz = −0.62; larger in 11 of 14 participants), although the point-by-point test showed no segment around 45 ms. Hand GMFP was lower during Pain at 161–253 ms (peak t(13) = −3.35, p = .005; mean difference −0.78 ± 0.85 µV, d_z_ = −0.91) and at 277–296 ms (peak t(13) = −2.92, p = .012; d_z_ = −0.75; Fig. 4e).

#### Leg

The local ROI TEP differed in two segments: at 88–136 ms, Pain > Baseline (peak t(13) = 3.58, p = .003; mean difference +1.15 ± 1.28 µV, dz = 0.90), spanning the N100, and at 197–248 ms, Pain < Baseline (peak t(13) = −3.60, p = .003; mean difference −0.77 ± 0.86 µV, dz = −0.89; Fig. 4c). Because the leg ROI was selected from the Pain − Baseline map at 114 ms (see Section 2.6), the first segment is not independent of the selection. The N100 amplitude did not differ significantly (Baseline −3.49 ± 2.38 µV, Pain −2.62 ± 1.78 µV; t(13) = 1.78, p = .099). The N45 amplitude did not differ (Baseline −1.70 ± 1.43 µV, Pain −1.50 ± 1.29 µV; t(13) = 0.48, p = .64). At the ROI selected independently of the contrast (FC2, FC4, FC6, C2; see Section 2.6), Pain was also greater than Baseline at 110–131 ms (peak t(13) = 2.87, p = .013; mean difference +1.06 ± 1.47 µV, d_z_ = 0.72) and smaller at 189–233 ms (peak t(13) = −3.31, p = .006; mean difference −0.85 ± 1.11 µV, d_z_ = −0.76), and the N100 amplitude did not differ (Baseline −4.02 ± 2.39 µV, Pain −3.44 ± 2.28 µV; t(13) = 1.21, p = .248). Leg GMFP was lower during Pain at 164–231 ms (peak t(13) = −3.50, p = .004; mean difference −0.84 ± 0.95 µV, d_z_ = −0.88; Fig. 4f). Two brief segments (46–54 and 343–347 ms) also reached p < .05.

#### Session order

All Baseline blocks preceded all Pain blocks, so all Pain − Baseline differences reported in the Results are confounded with time in session (see Section 4.12).

#### Topographies

Scalp maps were drawn at two sets of latencies. (1) At the five most prominent peaks of the pooled GMFP before 200 ms (Online Resource 1, Fig. S1), the clearest Pain − Baseline differences were after hand stimulation at 85 ms (23 electrodes with p < .05) and 114 ms (18 electrodes): a frontal negative difference together with a positive difference over left centro-parietal electrodes. After face stimulation, differences were largest at 46 ms (16 electrodes) and 82 ms (11 electrodes), and after leg stimulation at 114 ms (14 electrodes). (2) At the P30, N45, P60, and N100 peaks of the local ROI TEP (Fig. 5a–c), P30, N45, and P60 peaked at the same latency (within 2 ms) in both conditions, whereas the N100 peaked earlier during Pain after face and hand stimulation (face 106 vs 82 ms, hand 91 vs 82 ms; grand averages), so maps are shown at both N100 peaks; after leg stimulation, it peaked at 101 ms in both conditions. The N100 differences were largest after hand stimulation (30 electrodes at the Baseline peak, 14 at the Pain peak; frontal negative, left centro-parietal positive) and leg stimulation (22 electrodes at 101 ms; frontal negative, midline and right centro-parietal positive). After face stimulation, the N100 differed only at the Pain peak (82 ms; 11 posterior electrodes), and differences were found at the N45 (15 electrodes) and P60 (15 electrodes). P30 did not differ at the face and differed at 1 electrode at the leg and at 5 electrodes at the hand. These electrode-wise tests are uncorrected.

**Fig. 5.**
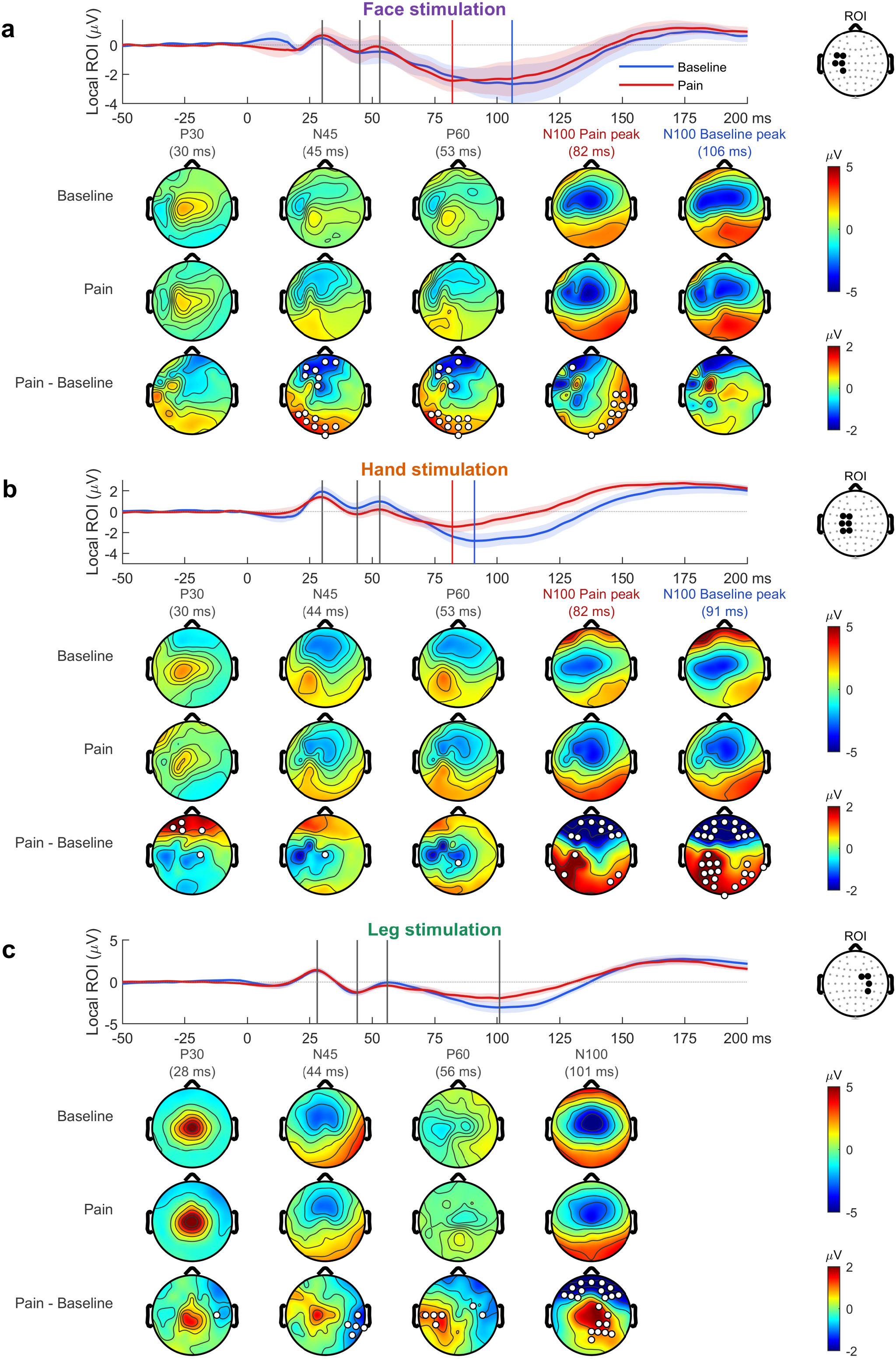
Scalp topographies of the TMS-evoked potential (TEP) at the P30, N45, P60, and N100 peaks of the local region of interest (ROI). (a–c) Face (a), hand (b), and leg (c) stimulation. Top: local ROI TEP (mean ± SE; Baseline blue, Pain red); vertical lines mark the latencies of the maps below (gray: same peak in both conditions; blue/red: Baseline/Pain peak). The head to the right of each trace marks the local ROI electrodes in black (face: FC3, C3, C5, FC5, CP3; hand: C1, C3, FC1, FC3, CP1, CP3; leg: FC2, FC4, C4, CP4). **Latencies:** each component’s peak was found separately in the Baseline and the Pain grand-average local ROI TEP (largest local peak of the expected polarity: P30 positive, 20–40 ms; N45 negative, 35–55 ms; P60 positive, from 5 ms after the N45 to 80 ms; N100 negative, 80–130 ms). When the two peaks were less than 3 ms apart, one column is shown at their mean latency (P30, N45, P60 at all sites; N100 at the leg); otherwise, two columns, one at each condition’s peak, in time order (N100 at the face and hand: the earlier Pain peak first, then the Baseline peak). Each column compares the baseline and Pain at the same time point. **Maps:** TEP averaged over ±5 ms around each latency, for Baseline (top row), Pain (middle), and Pain − Baseline (bottom). Baseline and Pain maps use a fixed scale of ±5 µV and difference maps ±2 µV (jet color scale with contour lines). White circles: electrodes where Pain and Baseline differed (paired-sample t-test, p < .05 uncorrected; n = 14). TEP baseline correction: −100 to −10 ms. Abbreviations: N45, N100, negative TEP peaks at about 45 and 100 ms; P30, P60, positive TEP peaks at about 30 and 60 ms; SE, standard error of the mean; TMS, transcranial magnetic stimulation

#### Left DLPFC

Over the left DLPFC ROI (F3, F1, F5, AF3), the TEP was more negative during Pain at 34–53 ms after face stimulation (peak t(13) = −3.64, p = .003; mean difference −1.03 ± 1.21 µV), at 81–116 ms after hand stimulation (peak t(13) = −3.22, p = .007; −2.58 ± 3.34 µV), and at 95–112 ms (peak t(13) = −3.67, p = .003; −0.87 ± 0.76 µV) and 211–227 ms after leg stimulation (Fig. 6a–c). After hand stimulation, a positive deflection at about 100 ms that was present at Baseline was absent during Pain (Fig. 6b). The face change thus fell in the N45 window, and the hand and leg changes in the N100 window.

**Fig. 6.**
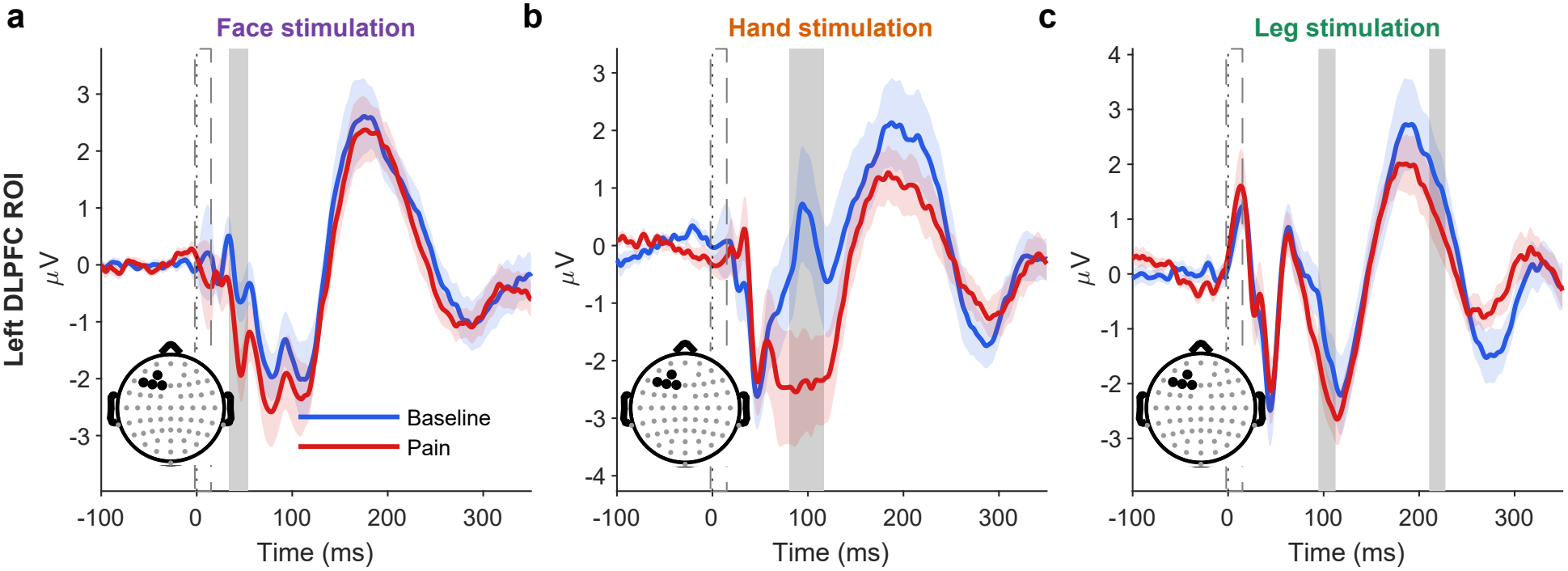
TMS-evoked potentials recorded at electrodes over the left dorsolateral prefrontal cortex (DLPFC) after M1 stimulation, during Baseline and Pain. (a–c) Mean TEP at the left DLPFC ROI (F3, F1, F5, AF3) after face (a), hand (b), and leg (c) stimulation. Baseline in blue, Pain in red; lines show the group mean and shading ± SE (n = 14). Statistics: Pain and Baseline were compared with a two-tailed paired-sample t-test at every millisecond from 15 to 350 ms; gray bands mark time points with p < .05 (uncorrected). Pain < Baseline at 34–53 ms (face), 81–116 ms (hand), and 95–112 and 211–227 ms (leg). Sensitivity of the hand effect: two participants had much larger decreases over 81–116 ms than the others (−10.6 and −8.8 µV; the other 12 ranged from −3.7 to +1.5 µV). Without them (n = 12), the decrease was smaller but still present (−1.39 ± 1.52 µV; t(11) = −3.16, p = .009; Wilcoxon p = .016; 9 of 12 participants with a decrease), and the point-by-point test over 15–350 ms again showed Pain < Baseline at 86–113 ms. The window mean also remained at p < .05 whichever two participants were removed (all 91 possible pairs; highest p = .046). Preprocessing window: the dashed box marks the −2 to 15 ms window that was removed and interpolated during preprocessing; it was not tested. Baseline correction: −100 to −10 ms. The head at the lower left of each panel marks the ROI electrodes in black. Abbreviations: DLPFC, dorsolateral prefrontal cortex; ROI, region of interest; SE, standard error of the mean; TEP, TMS-evoked potential; TMS, transcranial magnetic stimulation

### 3.3. The Pain effect on the TEP differed between sites around N45 and the N100

#### Site-dependence of the pain effect

To test whether the pain effect depended on the stimulated representation, the Pain − Baseline difference waves were compared across the face, hand, and leg sites with a cluster-based permutation F test over all 62 electrodes and 15–300 ms (Maris and Oostenveld 2007). No cluster was significant. The largest cluster lay over left centro-parietal electrodes (C3, CP1, CP3, P1, P3, P5) at 88–116 ms (p = .573; Fig. 7a). GMFP averaged over 15–300 ms gave the same result: the change in GMFP did not differ between sites (Friedman χ²(2) = 4.00, p = .135, Kendall’s W = .14; Online Resource 1, Fig. S3b). No pairwise comparison was significant (Wilcoxon signed-rank tests, uncorrected: face vs hand p = .104, face vs leg p = .217, hand vs leg p = 1.000).

**Fig. 7.**
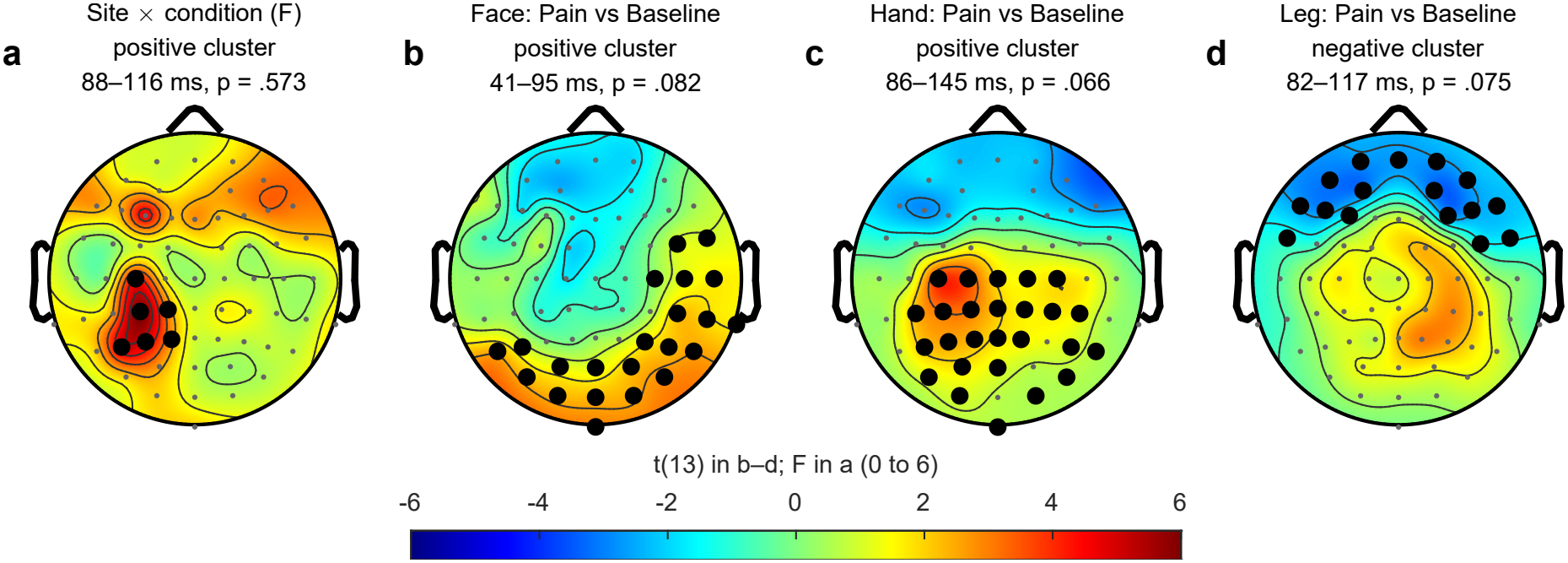
Whole-scalp cluster-based permutation tests at the face, hand, and leg motor representations. **(a)** Site-dependence of the pain effect: dependent-samples F statistic comparing the Pain − Baseline difference across the three sites, averaged over the time window of the largest cluster (88–116 ms). **(b–d)** Pain vs Baseline at the face (b), hand (c), and leg (d) sites: dependent-samples t statistic (t(13); red = Pain > Baseline, blue = Pain < Baseline), averaged over the time window of the lowest-p cluster at each site. **Maps:** black dots mark the electrodes that belonged to the cluster at any time point within its window; the cluster’s time window and p-value are given above each map. The color scale is shared by all maps; F in a is non-negative and uses only the red half. **Cluster tests:** 62 electrodes, 15–300 ms, cluster-forming threshold p < .05, cluster statistic = sum of the statistic within the cluster, at least two neighboring electrodes, 10,000 Monte Carlo permutations; two-tailed for t, one-tailed for F. n = 14. TMS-evoked potential baseline correction: −100 to −10 ms. Abbreviations: TMS, transcranial magnetic stimulation

#### Pain vs Baseline at each site

Face: a positive cluster (Pain > Baseline) at 41–95 ms covered 22 electrodes over the right hemisphere and the parieto-occipital region, away from the stimulated left face representation (peak t(13) = 5.05, p = .082; Fig. 7b). GMFP did not differ between conditions (Baseline 2.46 ± 0.99 µV, Pain 2.45 ± 1.07 µV; Wilcoxon p = .502; lower during Pain in 9 of 14 participants; Online Resource 1, Fig. S3a).

Hand: a positive cluster (Pain > Baseline) at 86–145 ms covered 26 central, centro-parietal, and parieto-occipital electrodes over both hemispheres (peak t(13) = 4.90, p = .066; Fig. 7c). In this window, a positive difference corresponds to the smaller N100 at the hand ROI (see Section 3.2). GMFP was numerically lower during Pain, but the difference was not significant (Baseline 2.68 ± 0.77 µV, Pain 2.24 ± 0.83 µV; difference −0.45 ± 0.95 µV; Wilcoxon p = .104; lower in 10 of 14 participants).

Leg: a negative cluster (Pain < Baseline) at 82–117 ms covered 16 frontal electrodes (peak t(13) = −6.08, p = .075; Fig. 7d). GMFP was lower during Pain (Baseline 2.70 ± 0.98 µV, Pain 2.25 ± 0.70 µV; difference −0.45 ± 0.77 µV; Wilcoxon p = .049; lower in 11 of 14 participants).

#### Site comparison at fixed ROIs

Point-by-point comparison of the Pain − Baseline difference between sites at the face, hand, and leg ROIs, Cz, the left DLPFC ROI, and in GMFP (Fig. 8a–f) showed differences in two windows. Around the N45 and P60, the change after face stimulation differed from that after leg stimulation over the DLPFC (34–48 ms; peak t(13) = −3.95, p = .002; face −1.03 vs leg +0.41 µV), and the change after hand stimulation differed from that after leg stimulation at the face ROI (38–65 ms; peak t(13) = −3.36, p = .005; hand −0.87 vs leg +0.74 µV) and the hand ROI (52–60 ms; p = .022). Around and after the N100, the change after hand stimulation differed from that after face stimulation at the hand ROI (97–150 ms; peak t(13) = −3.68, p = .003; face +0.16 vs hand +1.82 µV), over the DLPFC (89–107 ms; p = .021; face −0.50 vs hand −2.94 µV) and at Cz (125–139 ms; p = .027), and from that after leg stimulation at the hand ROI (131–178 ms; peak t(13) = 3.90, p = .002) and the face ROI (133–183 ms; p = .010); over the DLPFC, hand and leg also differed at 89–104 ms (p ≤ .035). Later, face and leg differed at the leg ROI (201–215 ms) and in GMFP (79–86 and 188–215 ms). These comparisons are uncorrected.

**Fig. 8.**
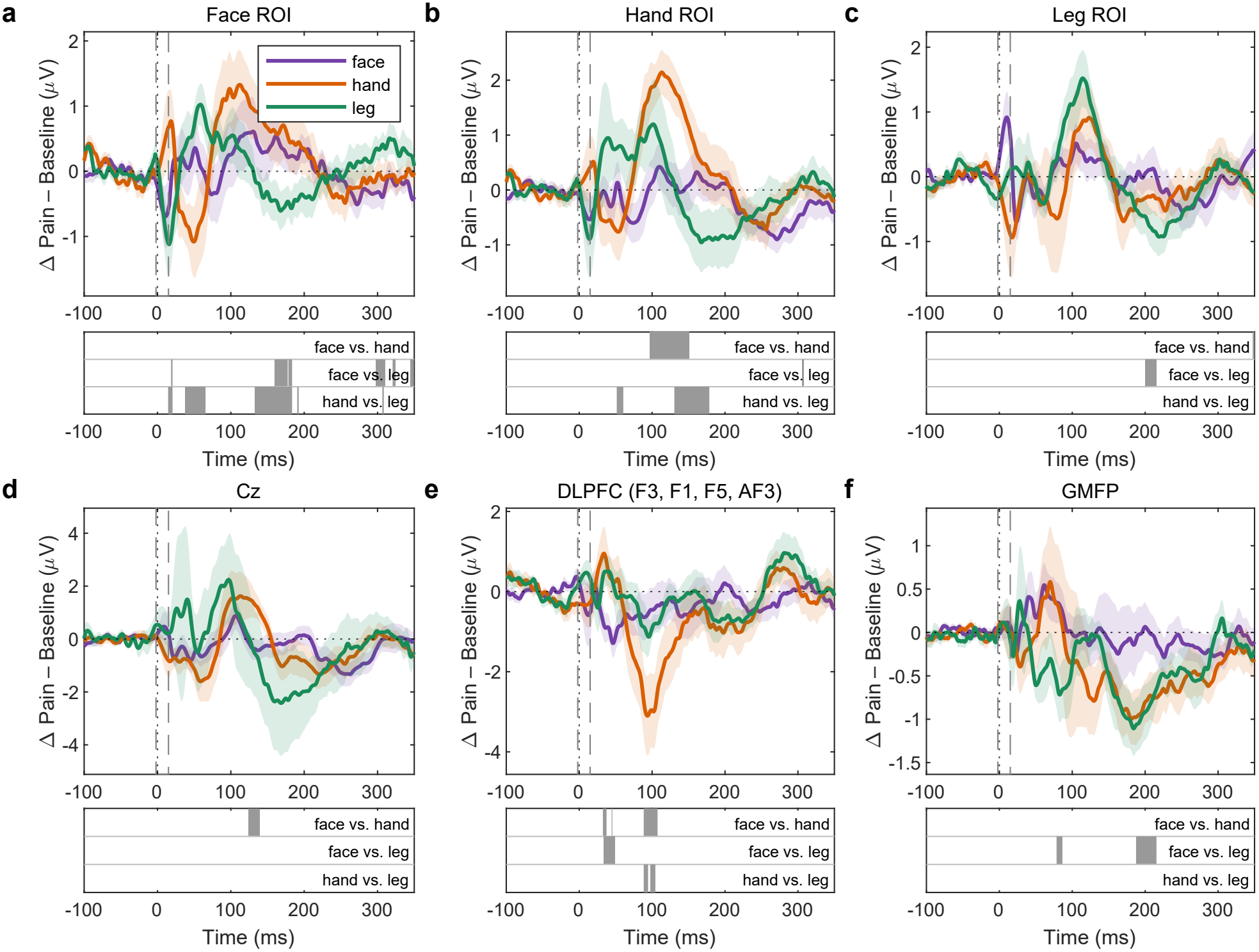
The pain effect compared between stimulation sites at each ROI. Lines show the Pain − Baseline difference (mean ± SE) after face (purple), hand (orange), and leg (green) stimulation, recorded at the face ROI (a), hand ROI (b), leg ROI (c), Cz (d), the left DLPFC ROI (e) and as GMFP (f); the same electrodes were used for all three sites. The strip under each panel has one row per site pair (face vs hand, face vs leg, hand vs leg); gray marks time points where the difference waves of that pair differ (paired-sample t-tests at 1-ms steps, 15–350 ms, p < .05 uncorrected). Longest segments: face vs hand at the hand ROI, 97–150 ms (peak t(13) = −3.68); hand vs leg at the hand ROI, 131–178 ms (t(13) = 3.90); hand vs leg at the face ROI, 133–183 ms and 38–65 ms; face vs leg at the leg ROI, 201–215 ms; face vs leg at the DLPFC ROI, 34–48 ms; face vs leg in GMFP, 188–215 ms. Abbreviations: DLPFC, dorsolateral prefrontal cortex; GMFP, global mean field power; ROI, region of interest; SE, standard error of the mean

### 3.4. The N100 peaked earlier during pain after face and hand stimulation

N100 latencies were measured at the local ROI of each site (see Section 2.6; Fig. 9).

**Fig. 9.**
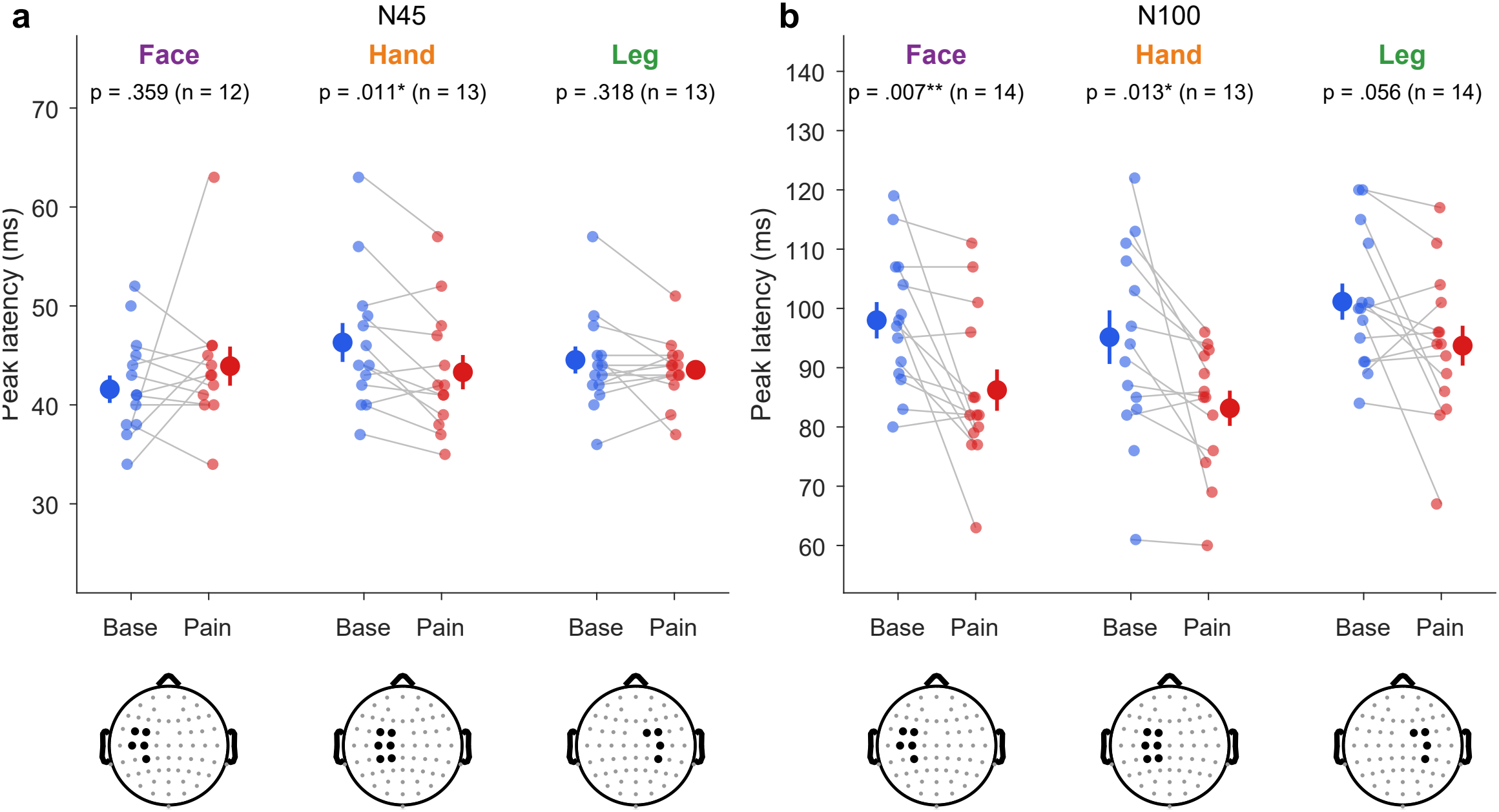
N45 and N100 peak latencies at the face, hand, and leg motor representations during Baseline and Pain. (a) N45 latency, the deepest trough within ±20 ms of the grand-average peak pooled over conditions, and (b) N100 latency, picked semi-automatically, on each participant’s local region-of-interest (ROI) TMS-evoked potential (TEP) (see Section 2.6). **Symbols:** small dots are participants (gray lines connect a participant’s Baseline and Pain values); large markers show mean ± SE. Baseline in blue, Pain in red. **Statistics:** paired-sample t-tests, Pain vs Baseline; n = participants with a peak in both conditions. p values are uncorrected. TEP baseline correction: −100 to −10 ms. * p < .05, ** p < .01, *** p < .001. Heads below each site mark the local ROI electrodes (black) on which the latencies were measured. Abbreviations: Base, Baseline; SE, standard error of the mean; TMS, transcranial magnetic stimulation

Face: earlier during Pain, 98.0 ± 11.5 vs 86.2 ± 13.1 ms (difference −11.8 ± 13.8 ms; t(13) = −3.19, p = .007, d_z_ = −0.85; Wilcoxon p = .002; n = 14).

Hand: earlier during Pain, 95.2 ± 16.3 vs 83.2 ± 10.7 ms (difference −12.0 ± 14.9 ms; t(12) = −2.91, p = .013, d_z_ = −0.81; Wilcoxon p = .004; n = 13).

Leg: numerically earlier during Pain, but not significantly, 101.1 ± 11.4 vs 93.7 ± 12.6 ms (difference −7.4 ± 13.3 ms; t(13) = −2.10, p = .056, dz = −0.56; Wilcoxon p = .076; n = 14).

*N*45: the N45 latency (see Section 2.6) was earlier during Pain after hand stimulation, 46.3 ± 7.1 vs 43.3 ± 6.3 ms (difference −3.0 ± 3.6 ms; t(12) = −3.02, p = .011, d_z_ = −0.84; Wilcoxon p = .016; n = 13), but not after face (41.6 ± 4.8 vs 43.9 ± 6.9 ms; t(11) = 0.96, p = .36; n = 12) or leg stimulation (44.5 ± 4.9 vs 43.5 ± 3.3 ms; t(12) = −1.04, p = .32; n = 13). Participants without a trough in the window were excluded. In the grand averages, the N45 peaked at the same latency (within 2 ms) in both conditions at every site (Fig. 5). Individual N45 latencies are shown in Fig. 9a.

### 3.5. Pain reduced the phase consistency of TMS-evoked oscillations after hand and leg, but not face, stimulation

ERSP and ITC were computed in five frequency bands, averaged over the whole scalp (Figs 10–13) and at the local ROI of each site (Online Resource 1, Fig. S4), and compared between Pain and Baseline at each 5-ms time point from 15 to 350 ms (see Sections 2.7 and 2.8). These analyses were exploratory and are reported uncorrected.

**Fig. 10.**
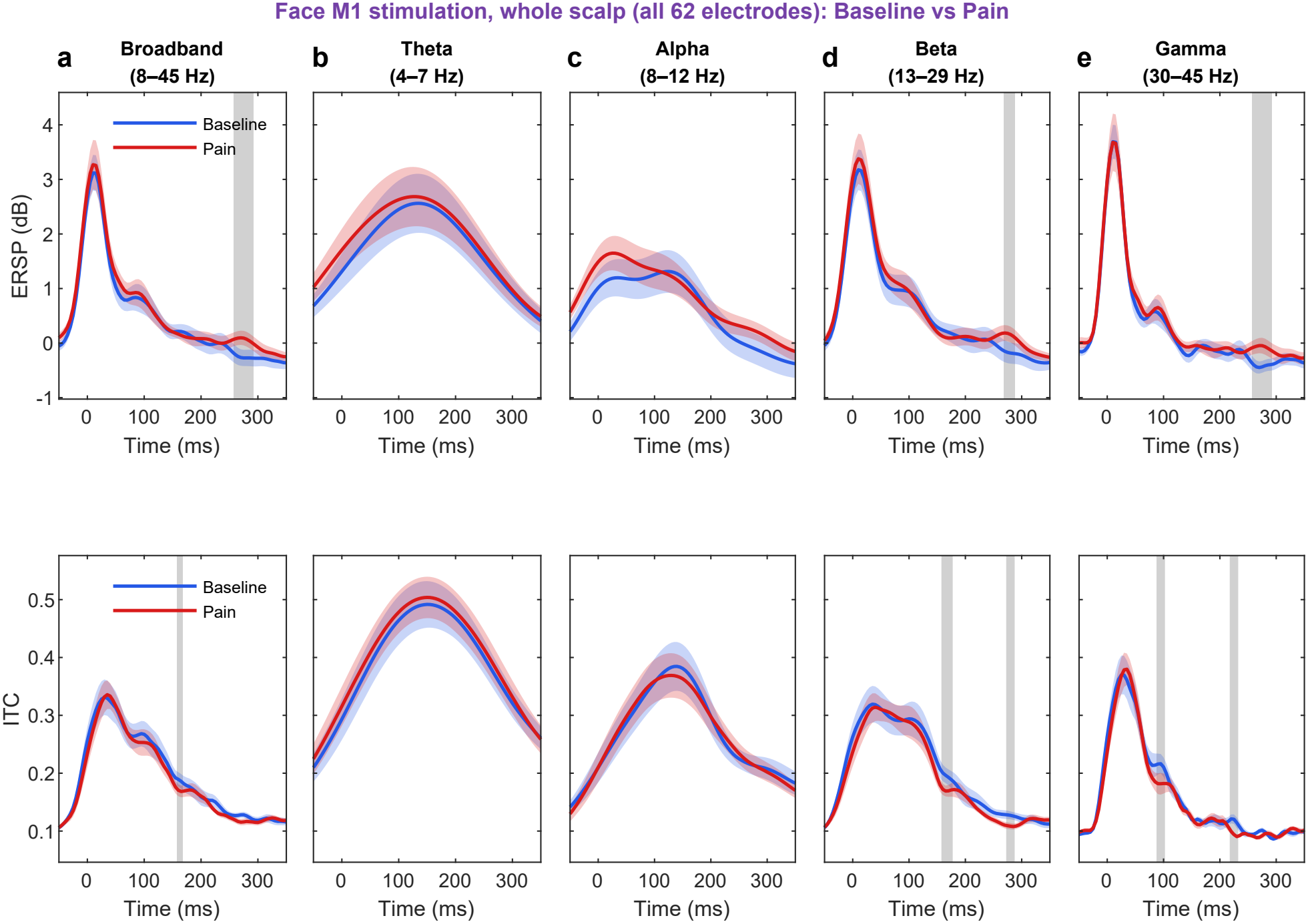
Event-related spectral perturbation (ERSP) and inter-trial coherence (ITC) averaged over the whole scalp (all 62 electrodes) after face stimulation, Baseline vs Pain. (a–e) Broadband (8–45 Hz; a), theta (4–7 Hz; b), alpha (8–12 Hz; c), beta (13–29 Hz; d) and gamma (30–45 Hz; e). Top: ERSP (dB relative to the pre-stimulus baseline); bottom: ITC. Baseline in blue, Pain in red; lines show the mean and shading the SE (n = 14). Gray bands inside each panel mark time points where Pain and Baseline differed (paired-sample t-tests at 5-ms steps, 15–350 ms, uncorrected p < .05). Morlet wavelets (3.5 cycles); ERSP baseline −600 to −200 ms (8–45 Hz) or −650 to −350 ms (4–7 Hz). Trial counts were equalized within each participant. Values before ∼15 ms, and theta and alpha values within ∼140–280 ms of the pulse, include the interpolated −2 to 15 ms period (see Section 2.7). Broadband and gamma ERSP were higher during Pain at 260–290 ms (min p < .001); no ITC segment lasted 25 ms or longer. ERSP and ITC were computed at each electrode and then averaged, as for the global ERSP of Rosanova et al. (2009), who averaged the ERSPs of all channels. Abbreviations: ERSP, event-related spectral perturbation; ITC, inter-trial coherence; M1, primary motor cortex; SE, standard error of the mean

**Fig. 11.**
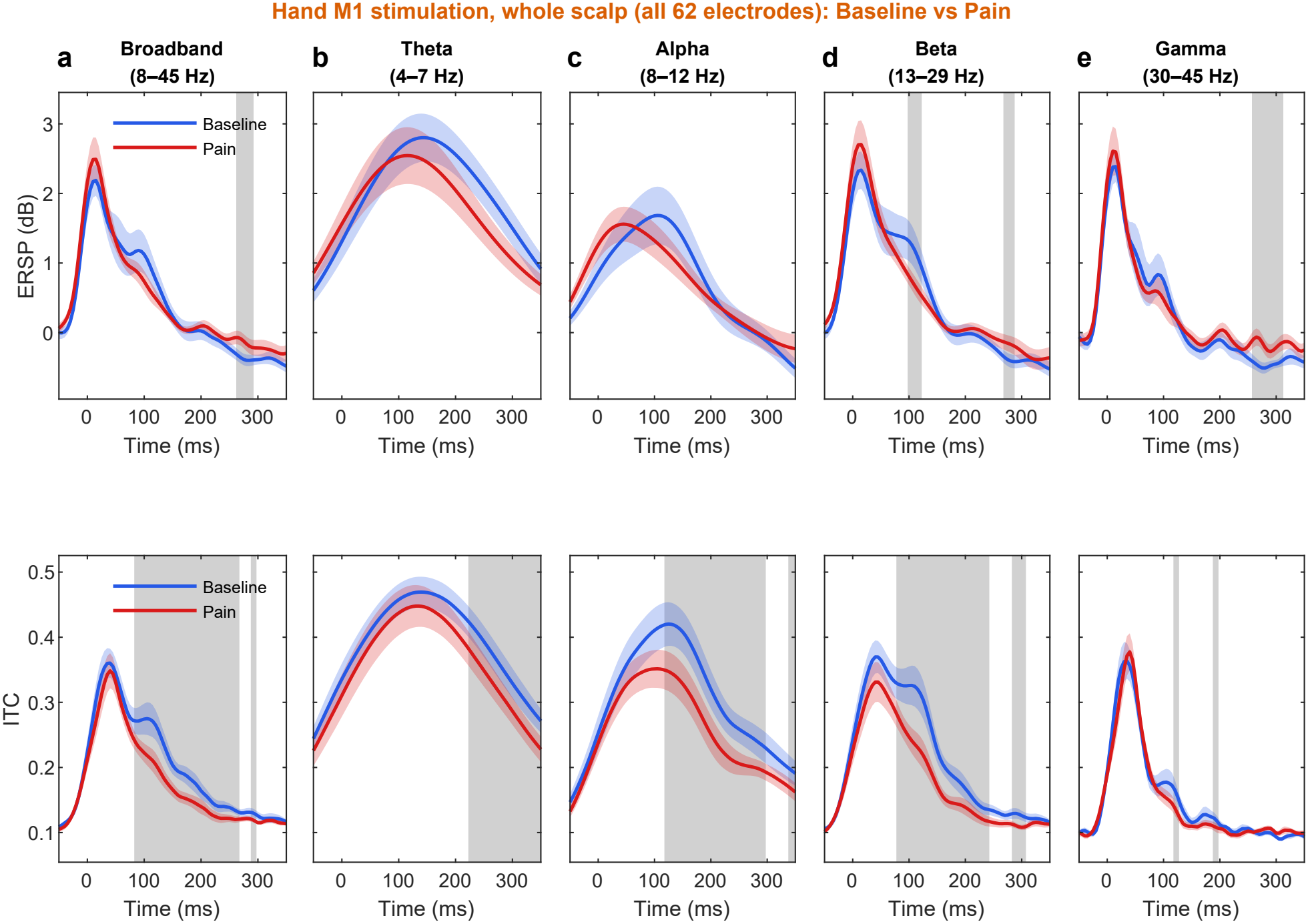
ERSP and ITC averaged over the whole scalp after hand stimulation, Baseline vs Pain. Layout, statistics, and settings as in Fig. 10 (n = 14). ITC was lower during Pain in the beta (80–240 ms; min p < .001), alpha (120–295 ms; min p < .001), broadband (85–265 ms; min p < .001) and theta ranges (225–350 ms); beta ERSP lower at 100–120 ms and broadband and gamma ERSP higher at about 260–310 ms. Abbreviations: ERSP, event-related spectral perturbation; ITC, inter-trial coherence; M1, primary motor cortex; SE, standard error of the mean

**Fig. 12.**
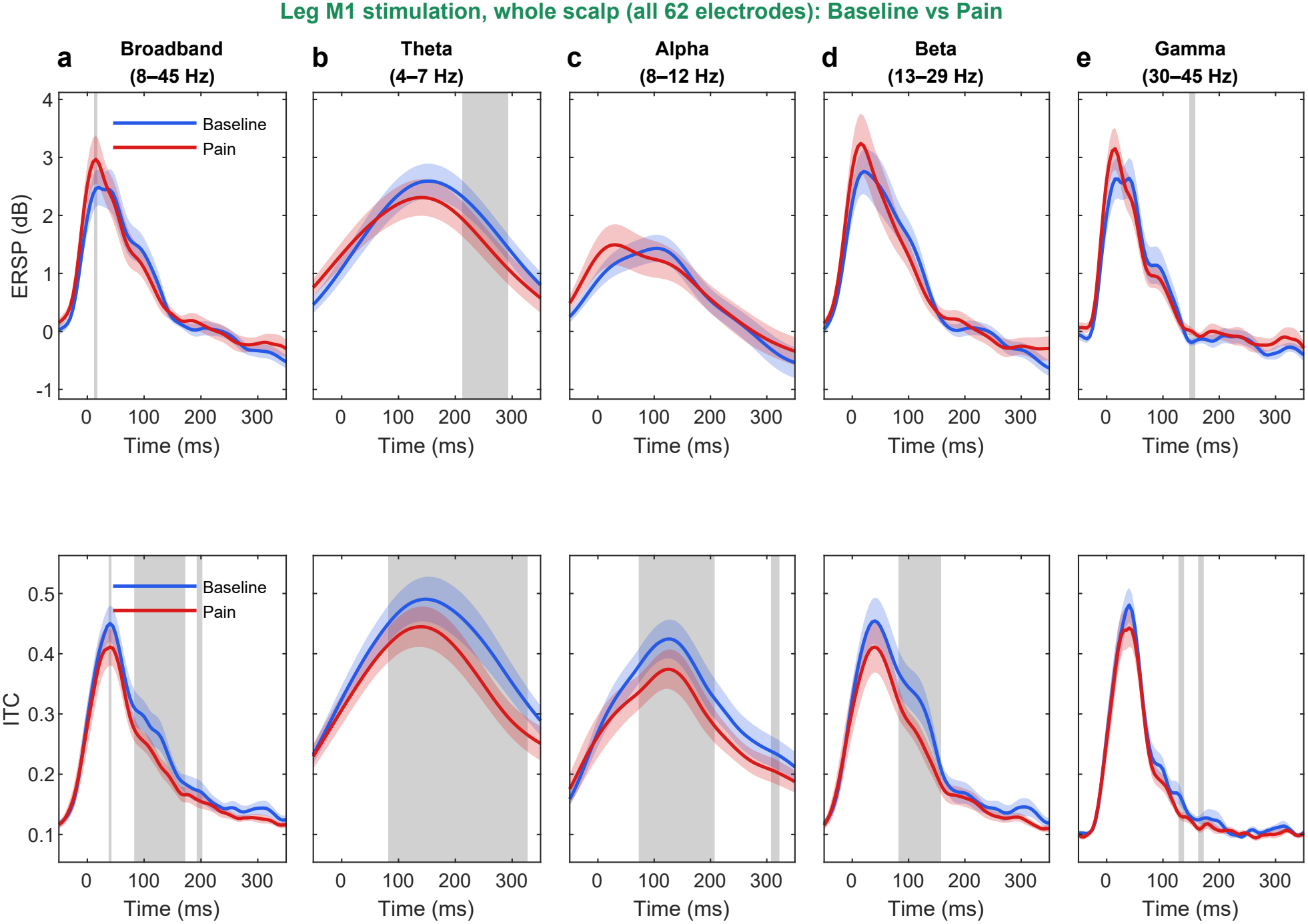
ERSP and ITC averaged over the whole scalp after leg stimulation, Baseline vs Pain. Layout, statistics, and settings as in Fig. 10 (n = 14). ITC was lower in the broadband (85–170 ms; min p = .002), beta (85–155 ms), alpha (75–205 ms), and theta ranges (85–325 ms); theta ERSP lower at 215–290 ms. Abbreviations: ERSP, event-related spectral perturbation; ITC, inter-trial coherence; M1, primary motor cortex; SE, standard error of the mean

**Fig. 13.**
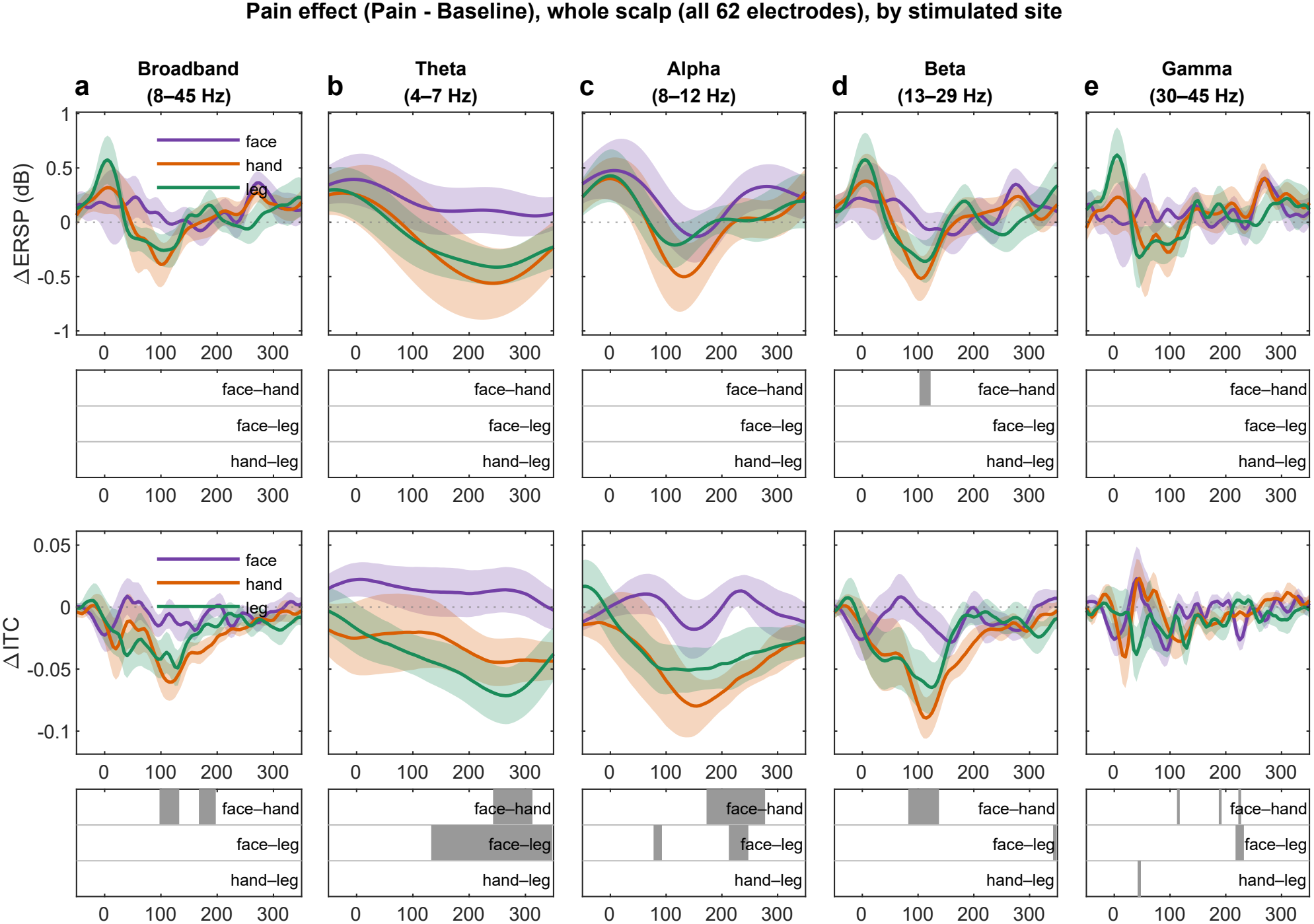
Pain-related change (Pain − Baseline) in ERSP and ITC averaged over the whole scalp, by stimulated site. (a–e) Broadband (a), theta (b), alpha (c), beta (d), and gamma (e). Top: ΔERSP (dB); bottom: ΔITC. Face in purple, hand in orange, leg in green; lines show the mean and shading the SE (n = 14). The dotted line marks zero change. Strips below each panel: gray marks time points where the change differed between the two sites named in each row (paired-sample t-tests at 5-ms steps, 15–350 ms, uncorrected p < .05). Settings as in Fig. 10. The change in ITC differed between face and hand in the beta (85–135 ms; min p < .001), alpha (175–275 ms), and broadband ranges, and between face and leg in theta ITC (135–345 ms; min p = .001). Abbreviations: ERSP, event-related spectral perturbation; ITC, inter-trial coherence; SE, standard error of the mean; Δ, change from Baseline to Pain (Pain − Baseline)

#### Whole scalp

Averaged over all 62 electrodes (Figs. 10–12), ITC was lower during Pain after hand stimulation in the beta (80–240 ms; min p < .001), broadband (85–265 ms; min p < .001), alpha (120–295 ms; min p < .001), and theta ranges (225–350 ms; min p = .013; Fig. 11), and after leg stimulation in the broadband (85–170 ms; Baseline 0.25 vs Pain 0.22, lower in 13 of 14 participants; min p = .002), beta (85–155 ms; 0.31 vs 0.25; min p = .004), alpha (75–205 ms; min p = .011), and theta ranges (85–325 ms; min p = .008; Fig. 12). After face stimulation, ITC differed only in segments of 15 ms or less (Fig. 10). ERSP changed little: after hand stimulation, beta power was lower at 100–120 ms (min p = .023) and broadband and gamma power were higher at about 260–310 ms; after leg stimulation, theta power was lower at 215–290 ms (min p = .025); and after face stimulation, broadband and gamma power were higher at 260–290 ms (min p < .001). The pain-related change in ITC differed between face and hand stimulation in the beta (85–135 ms; min p < .001), broadband (100–130 ms; min p = .002), and alpha ranges (175–275 ms; min p = .002), and between face and leg stimulation in theta ITC (135–345 ms; min p = .001; Fig. 13); the change in ERSP differed between sites only in a beta segment at 105–120 ms (face vs hand).

#### ITC

At the local ROI, ITC was lower during Pain after hand and leg stimulation, but not after face stimulation.

Hand: ITC was lower in the alpha (100–190 ms; Baseline 0.45 vs Pain 0.35 over this window; min p = .006), beta (100–170 ms; 0.27 vs 0.20; min p = .001) and broadband ranges (105–160 ms; 0.25 vs 0.20; min p = .003; Online Resource 1, Fig. S4b). Theta ITC did not differ (only a single time point at 350 ms reached p < .05).

Leg: ITC was lower in the theta (105–345 ms; 0.47 vs 0.40; min p < .001), alpha (90–160 ms; 0.45 vs 0.39; min p = .012), beta (130–170 ms; 0.25 vs 0.19; min p = .009; and 320–340 ms) and broadband ranges (125–180 ms; 0.22 vs 0.19; min p = .003), with a brief gamma segment (135–145 ms; Online Resource 1, Fig. S4c). Because the theta wavelets spread activity over about ±280 ms, the start of the theta segment does not show when the change began (see Section 2.7).

Face: only brief segments differed, all after 180 ms: lower broadband ITC at 220–235 ms (0.15 vs 0.13; min p = .002) and lower gamma ITC at 220–235 ms (min p < .001; Online Resource 1, Fig. S4a).

#### Spectral perturbation

At the local ROI, ERSP changed mainly after hand stimulation, and late in the epoch.

Hand: the late decrease in power below the pre-stimulus level seen at Baseline was smaller during Pain in the broadband (205–330 ms; Baseline −0.38 dB vs Pain 0.00 dB; min p = .001), beta (205–285 ms; min p = .014) and gamma ranges (245–270 and 295–330 ms; min p = .003). Theta power was lower during Pain at 250–350 ms (2.04 vs 1.21 dB; min p = .018; Online Resource 1, Fig. S4b). Alpha ERSP did not differ.

Leg: theta ERSP was lower during Pain at 110–305 ms (2.50 vs 1.98 dB; min p = .012); otherwise, ERSP differed only at 15–20 ms (broadband and beta), immediately after the interpolated window (Online Resource 1, Fig. S4c).

Face: broadband and beta power were higher during Pain at 260–275 ms (min p = .015), and gamma power at 85–90 ms (min p = .036; Online Resource 1, Fig. S4a).

#### Comparison between sites

At the local ROI, the Pain − Baseline change differed between sites in a few segments (Online Resource 1, Fig. S4d). The clearest was theta ITC, which decreased after leg stimulation but not after face stimulation (face vs leg, 165–350 ms; change +0.02 vs −0.07; min p < .001). Face and leg also differed in brief broadband (220–230 ms), beta (65–75 ms), and gamma ITC segments (180–185 and 220–230 ms). Hand and leg did not differ in any band except brief ITC and ERSP segments (10 ms or less), and the hand–face comparison was limited to brief ERSP segments (theta 285–345 ms, gamma 300–325 ms; min p = .003).

#### Other ROIs

The same analysis at Cz, the left DLPFC, and the parieto-occipital ROI is shown in Online Resource 1, Figs. S5–S7. After hand stimulation, the ITC reduction was present at all three (e.g., parieto-occipital beta ITC 85–145 ms, min p < .001). After leg stimulation, it was strongest at Cz (theta ITC 15–275 ms and broadband ITC 70–175 ms, both min p < .001); at the parieto-occipital ROI, only brief segments (≤ 15 ms, e.g., broadband ITC 120–135 ms) differed. After face stimulation, ITC differed at these ROIs only in brief segments of 15 ms or less.

#### Whole-scalp cluster tests

Cluster-based permutation tests over all electrodes (see Section 2.8) confirmed the ITC reductions after hand and leg stimulation (Fig. 14a–h).

**Fig. 14.**
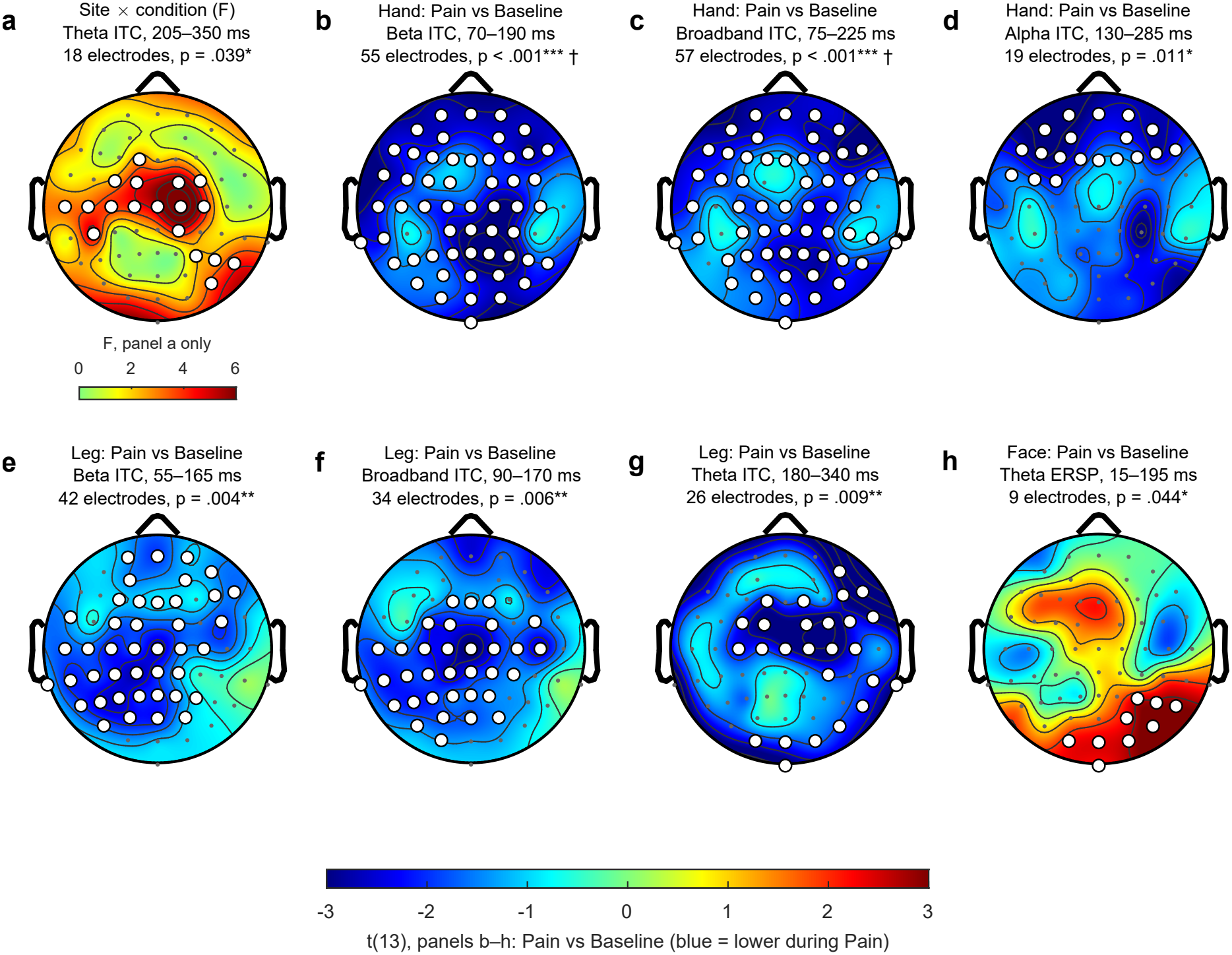
Pain reduced inter-trial coherence (ITC) across the scalp after hand and leg stimulation, but not after face stimulation (whole-scalp cluster-based permutation tests on event-related spectral perturbation (ERSP) and ITC). Each map shows one cluster with p < .05: the test statistic averaged over the cluster’s time window, with the cluster’s electrodes marked by white circles. **(a)** Site-dependence of the pain effect: dependent-samples F on the Pain − Baseline change in theta ITC across face, hand, and leg (one-tailed). **(b–d)** Hand, Pain vs Baseline: beta (b), broadband (c), and alpha (d) ITC. **(e–g)** Leg, Pain vs Baseline: beta (e), broadband (f), and theta (g) ITC. **(h)** Face, Pain vs Baseline: theta ERSP. Negative t (blue): lower during Pain. **Statistics:** FieldTrip cluster-based permutation tests on band-averaged values of all 62 electrodes, 15–350 ms (cluster-forming p < .05, ≥ 2 neighboring electrodes, maxsum, 10,000 permutations); t(13) for b–h (color scale ±3, chosen for contrast; values beyond ±3 are shown in the darkest color), F for a (own scale, 0 to 6). The time window and electrodes of a cluster are descriptive. n = 14. * p < .05, ** p < .01, *** p < .001 (cluster p). † Cluster p below the Bonferroni threshold over the 40 ERSP/ITC cluster tests (p < .00125)

Hand: ITC was lower during Pain in broad clusters in the beta (70–190 ms, 55 electrodes, p < .001), broadband (75–225 ms, 57 electrodes, p < .001), and alpha ranges (130–285 ms, 19 frontal electrodes, p = .011; Fig. 14b–d). The beta and broadband clusters remained significant after Bonferroni correction over the 40 tests.

Leg: ITC was lower during Pain in the beta (55–165 ms, 42 electrodes, p = .004), broadband (90–170 ms, 34 electrodes, p = .006), and theta ranges (180–340 ms, 26 electrodes, p = .009; Fig. 14e–g).

Face: no ITC cluster reached p < .05. Theta ERSP was higher during Pain over right parieto-occipital electrodes (15–195 ms, 9 electrodes, p = .044; Fig. 14h).

Site-dependence: the Pain − Baseline change in theta ITC differed between sites in a central and right parieto-occipital cluster (205–350 ms, 18 electrodes, F cluster p = .039; Fig. 14a); an alpha ITC cluster did not reach significance (p = .058). No ERSP cluster differed between sites.

- ERSP did not differ between Pain and Baseline in any cluster after hand or leg stimulation (lowest p = .068, hand broadband, 230–295 ms).

## 4. Discussion

This study tested whether sustained, C-fiber-selective heat pain changes the TMS-evoked response of the face, hand, and leg representations of M1 differently. Pain was moderate and did not differ between sites, although thermal thresholds did. Over the DLPFC, pain changed the response in the N45 window after face stimulation and in the N100 window after hand and leg stimulation. At the stimulated hand representation, the N100 was smaller and the N45 larger during Pain, and after leg stimulation the response around the N100 was smaller. During Pain, ITC decreased over much of the scalp after hand and leg stimulation but not after face stimulation, and the change in theta ITC differed between sites.

### 4.1. The same sinusoidal heat produced similar and stable pain at all three sites, despite different thresholds and pain quality

Despite different HPT and WDT across body sites, applying the same sinusoid (32.6–48.5 °C) at all sites did not result in different pain ratings between sites (Fig. 3). The same face-to-lower-limb order of HPT and WDT has been reported previously (Rolke et al. 2006a; Rolke et al. 2006b). Part of these threshold differences may reflect a reaction-time artifact, which grows with the distance from the stimulated site to the brain (Rolke et al. 2006b). Sensitivity differences between sites may also contribute: facial skin is densely innervated by epidermal nerve fibers, which has been proposed as the basis for its low thermal and pain thresholds compared with the rest of the body (Nolano et al. 2013). Because a larger pain-related N45 increase has been associated with higher pain ratings (Chowdhury et al. 2023), comparable ratings across sites argue against pain intensity as the source of site differences in the TMS-EEG pain effect, although pain quality differed between sites (see Section 3.1). However, the absence of a significant difference does not establish equivalence: with 14 participants, a difference of about one NRS point, such as the numerically lower leg ratings, may have gone undetected.

Peak and trough pain ratings did not change across the four rating points of each Pain block, from 25 to 100 heat cycles, at any site. This absence of temporal summation is consistent with the stimulation rate. Temporal summation of second, C-fiber-mediated pain occurs only when stimuli are repeated at intervals of about 3 s or less (≥ 0.3 Hz) (Price 1972; Price et al. 1977), and heat pulses delivered at 0.33 Hz, but not at 0.17 Hz, produce it (Staud et al. 2007); the sinusoid used here, at ≈0.125 Hz, was slower still. This summation, known as wind-up, arises centrally from the growing response of dorsal-horn wide-dynamic-range neurons to successive C-fiber volleys, whereas the C nociceptors themselves respond progressively less to repeated heat (Price and Dubner 1977). With about 8 s between cycles, this facilitation would be expected to decay before the next cycle, so pain would not grow from one cycle to the next. Likewise, ultra-slow (0.2 Hz) sinusoidal heat produced a stable percept and a stable EEG response across 25–75 s of stimulation (Colon et al. 2017). However, the ≤ 3-s criterion was established with brief heat or electrical pulses, whereas the thermode in the present paradigm remained above 37 °C, the lower end of C-fiber heat thresholds (Schepers and Ringkamp 2010), for about 5 s of each cycle; in addition, ratings were collected only once every 25 cycles, so changes within a run would not have been detected.

Pain quality differed between sites. Using the descriptors that discriminate fiber-specific pain — “pricking” for Aδ-mediated pain, and “dull” or “pressing” for C-mediated pain (Beissner et al. 2010) — the most frequent descriptors at the face (“pressing”) and leg (“dull”) were consistent with C-fiber-mediated pain, whereas the hand was most often described as “pricking”, suggesting an Aδ contribution at this site. The sinusoidal paradigm was chosen because, at the hand dorsum, an A-fiber conduction block left both the EEG response and the percept evoked by 0.2 Hz sinusoidal heat unchanged, indicating that they were conveyed essentially by C fibers (Colon et al. 2017). That evidence, however, was obtained with a temperature-controlled laser, a 50 °C peak and a 0.2 Hz cycle, and at the hand only, whereas the present paradigm used a contact thermode, a 48.5 °C peak and a ≈0.125 Hz cycle, and its C-fiber selectivity has not been tested at the face or leg. An Aδ contribution is also plausible on peripheral grounds: in monkey hairy skin, type II A-fiber mechano-heat nociceptors respond quickly to heat and have a median heat threshold of 46 °C (Treede et al. 1995), and all three sites in this study were hairy skin exposed to 48.5 °C peaks. Although repeated heat suppresses first (Aδ) pain, first pain declined over the first few pulses and then leveled off rather than disappearing (Price and Dubner 1977), which may suggest that an Aδ component persists across repeated cycles. These descriptor-based inferences are nonetheless limited: the three-descriptor test was validated with mechanical, laser, and electrical stimuli at the finger, not with slow contact heat or at the face and leg, and the present analysis reports each participant’s most frequent descriptor rather than applying the test’s classification rule to every rating.

In eight participant–site pairs (2 of 14 at the hand, 6 of 14 at the leg), the 48.5 °C peak was at or below the participant’s HPT, yet all eight reported pain at the peak of the heat cycle. The two measures are not directly comparable. The temperatures that evoke warmth, heat, and pain depend on stimulus characteristics such as ramp rate, duration, and stimulus history (Schepers and Ringkamp 2010), and the HPT was obtained from single 1 °C/s ramps stopped at the first report of pain, whereas the sinusoid brought the skin to its peak repeatedly over about 13 min. Ramped thresholds also include a reaction-time artifact that grows with the distance from the stimulated site to the brain (Rolke et al. 2006b), which would overestimate the threshold most at the leg, where most of these cases occurred. Moreover, C-fiber heat thresholds in hairy skin (37–49 °C) lie below the pain threshold of about 45 °C, suggesting that HPT depends on temporal summation of afferent activity (Schepers and Ringkamp 2010). In each 8-s cycle, the thermode remained above 37 °C for about 5 s, above the median heat threshold of C-fiber nociceptors in monkey skin, 41 °C (Treede et al. 1995), for about 4 s, and above 45 °C for about 2.5 s; this within-stimulus summation of afferent activity may explain why peaks at or below the ramped HPT were still painful. Consistent with afferent drive falling between cycles, the 32.6 °C trough lay below this activation range, and trough ratings were much lower than peak ratings.

### 4.2. Site-dependent timing of the frontal change

Over the left DLPFC electrodes, pain changed a component at about 100 ms after hand and leg stimulation but left the early frontal response (15–50 ms) unchanged. After hand stimulation, a component present at Baseline was reduced during Pain in the TEP (81–116 ms), in beta power (about 90–110 ms), and in beta phase consistency (90–140 ms), and the TEP reduction remained when the two participants with the largest decreases were excluded (Fig. 6b; Online Resource 1, Fig. S6b). After leg stimulation, the frontal TEP was more negative at 95–112 ms (Fig. 6c), and beta ITC was lower at 115–135 ms without a change in power. TMS of M1 activates connected areas beyond the stimulated site (Ilmoniemi et al. 1997), and areas engaged in this way oscillate at their own natural frequency, which for frontal cortex lies in the fast beta to gamma range (Rosanova et al. 2009), so a frontal beta response about 100 ms after M1 stimulation is consistent with such engagement. The DLPFC is also sensitive to pain: its activity has been linked to the top-down control of pain (Lorenz et al. 2003), the early TEP evoked by stimulation of the DLPFC itself, mainly its P25, is reduced during heat pain relative to non-painful warmth, and about half of participants show their main pain-related reduction in excitability either over the DLPFC or over M1, rarely at both (De Martino et al. 2023). However, from about 60 ms onwards, responses to M1 TMS correlate with those to a sensory control stimulus, most strongly over fronto-central electrodes (Biabani et al. 2019), and late sensory responses depend on context and saliency (Mouraux and Iannetti 2009; Ross et al. 2022). Without a sensory control condition, a less salient TMS stimulus during Pain cannot be excluded (see Section 4.12), and the DLPFC ROI is a set of scalp electrodes rather than a localized source. The change at about 100 ms over the DLPFC is therefore interpreted as a pain-related frontal process engaged after hand and leg stimulation.

After face stimulation, the frontal TEP changed earlier, at 34–53 ms in the N45 window, and not at about 100 ms (Fig. 6a), so the timing of the frontal change depended on the stimulated representation. Of the three targets, the face representation lies nearest to the left frontal electrodes, and an earlier frontal change after its stimulation is consistent with activity propagating from the stimulated representation to connected areas (Ilmoniemi et al. 1997). A pain effect that depends on the stimulated body part also parallels MEP studies, in which the pain-related reduction in corticospinal excitability depended on the location of the pain (Rohel et al. 2021). In contrast, the frontal changes coincided with the frontal pole of the Pain − Baseline maps at each site: after face stimulation, the N45 and P60 difference maps were negative frontally and positive over parieto-occipital electrodes (Fig. 5a), and after hand and leg stimulation, the N100 field was weaker at both of its poles during Pain (Fig. 5b, c). Early responses after face stimulation are also the most exposed to artifacts from the cranial muscles activated by the coil. The DLPFC change is therefore interpreted as a pain-related frontal process whose latency depended on the stimulated representation, although at the sensor level it cannot be fully separated from the field of the stimulated representation.

### 4.3. Where and when the TEP change differed between sites

After hand stimulation, the TEP change lay in the N100 window (86–145 ms) over central, centro-parietal, and parieto-occipital electrodes of both hemispheres, and after leg stimulation in a similar window (82–117 ms) over frontal electrodes, where the TEP was more negative during Pain (Fig. 7c, d); neither cluster was significant (p = .066 and .075). The GMFP-peak topographies show how these changes relate to the stimulated representation: after hand stimulation, the 114-ms map showed at Baseline a left-central negativity with a positive frontal pole, and during Pain both poles were weaker (Online Resource 1, Fig. S1b); after leg stimulation, the map at the same latency showed a similar but weaker difference (Online Resource 1, Fig. S1c). Two distinct negativities occur about 100 ms after M1 stimulation: one close to the stimulated site, attributed to direct cortical activation and not suppressed by noise masking, and one centered at the vertex and followed by a P200, interpreted as a saliency-related response to sensory input (Rocchi et al. 2021). The hand N100 at Baseline was centered over left central electrodes rather than the vertex, consistent with a previous study at the same relative intensity (Namdar et al. 2026), closer to the first type, and TMS-evoked activity spreads from the stimulated site to connected areas (Ilmoniemi et al. 1997), so a weaker local N100 would be expected to change the signal at distant electrodes as well. However, TEPs evoked from different cortical targets converge at about 100–180 ms (Sulcova et al. 2022), and responses to M1 TMS resemble those to a sensory control stimulus from about 60 ms onwards (Biabani et al. 2019), so part of the change in this window may not be specific to the stimulated representation. Around the N100, pain therefore weakened a field centered on the stimulated hand representation and, after leg stimulation, changed the response most over frontal electrodes.

After face stimulation, the change was earlier and lay away from the stimulated left face representation: a positive cluster at 41–95 ms covered 22 right-hemisphere and parieto-occipital electrodes (p = .082; Fig. 7b), and the GMFP-peak maps differed most at 46 and 82 ms, with a positivity over right parieto-occipital electrodes at 82 ms (Online Resource 1, Fig. S1a). TMS-evoked activity reaches the contralateral hemisphere and connected areas within tens of milliseconds (Ilmoniemi et al. 1997), so a change away from the stimulated site may reflect activity propagated from it. In contrast, the direct test of site-dependence found no cluster, the largest lying over left centro-parietal electrodes at 88–116 ms (p = .573; Fig. 7a), and early responses after face stimulation are the most exposed to scalp-muscle artifacts. Pain therefore changed the TEP at different electrodes and latencies after each site, early and away from the stimulated representation after face stimulation and around the N100 after hand and leg stimulation, although no cluster survived correction.

### 4.4. Site differences in the TEP change at each ROI

Comparing the Pain − Baseline difference between sites at each ROI showed two windows in which the effect of pain depended on the stimulated representation (Fig. 8). Around the N45 and P60, the change after leg stimulation differed from that after face stimulation over the DLPFC (34–48 ms) and from that after hand stimulation at the face ROI (38–65 ms) and the hand ROI (52–60 ms; Fig. 8a, b, e): the change was negative after face and hand stimulation but positive after leg stimulation. At the hand ROI, the negative change corresponds to a larger N45 during Pain. A larger N45 is the most consistent TEP change reported during tonic heat pain: with TMS of M1 at 110% rMT during 40-s heat stimuli at 46 °C on the forearm, compared with a preceding block of non-painful warmth, it was found in all three experiments of one study, in which it also appeared with subthreshold TMS but not with sham TMS, and its increase was larger in participants who rated the pain higher (Chowdhury et al. 2023). The N45 is increased by benzodiazepines that enhance GABAA-mediated inhibition (Premoli et al. 2014) and by an NMDA-receptor antagonist (Belardinelli et al. 2021), so a larger N45 during Pain would be consistent with stronger GABAA-mediated inhibition or weaker NMDA-mediated excitation at the stimulated representation. In contrast, with constant forearm heat compared against non-painful warmth in randomized order, the pain-related reduction of the local M1 response was carried by the P30, and the N45 evoked by stimulation of the DLPFC did not change (De Martino et al. 2023). The N45 effect here was also weak: the amplitude difference did not appear as a segment in the point-by-point test, and the N45 did not change at the face or leg ROIs. Around the N45 and P60, pain therefore separated the leg from the face and hand, with a negative change after face and hand stimulation and a positive one after leg stimulation.

Around the N100, the change after hand stimulation differed from that after face stimulation at the hand ROI (97–150 ms) and over the DLPFC (89–107 ms), and from that after leg stimulation over the DLPFC (89–104 ms; Fig. 8b, e). At the hand ROI, this reflects an N100 that was about half its Baseline amplitude during Pain and was not matched after face stimulation. The N100 of M1 TEPs is increased by the GABAB agonist baclofen and has been linked to GABAB-mediated long-interval inhibition (Premoli et al. 2014; Rogasch et al. 2013), so a smaller N100 could indicate weaker GABAB-mediated inhibition. However, benzodiazepines, which enhance GABAA-mediated inhibition, also reduce the N100 (Premoli et al. 2014), and together with the larger N45, the hand changes resemble the effect of alprazolam and diazepam, which increase the N45 and reduce the N100, rather than that of baclofen. Diazepam, however, reduced the N100 after both real and sham TMS (Gordon et al. 2023), suggesting that its effect on the N100 is at least partly sensory. Previous pain studies do not show a consistent N100 change: an early N100 peak at about 85 ms was larger during tonic heat pain in one experiment but not in two follow-up experiments (Chowdhury et al. 2023), and the N100 did not change with constant forearm heat (De Martino et al. 2023). Because pain ratings did not differ between sites and stimulator output was highest at the leg, a general attentional or sensory effect would be expected to be at least as large after leg and face stimulation. Around the N100, pain therefore separated the hand from the face and leg, consistent with a change specific to the stimulated hand representation, although its receptor basis cannot be determined from these data.

### 4.5. Latency of the N100 and N45

The N100 peaked earlier during Pain after face stimulation (by 11.8 ms; p = .007) and hand stimulation (by 12.0 ms; p = .013), and numerically but not significantly after leg stimulation (by 7.4 ms; p = .056; Fig. 9b); in the grand averages, the N100 peaked at 82 ms during Pain after both face and hand stimulation, compared with 106 and 91 ms at Baseline, and at 101 ms in both conditions after leg stimulation (Fig. 5). At the face, the N100 peaked earlier although its amplitude did not change (Fig. 4a). The N100 window contains two overlapping negativities, one near the stimulated site and one at the vertex (Rocchi et al. 2021; see Section 4.3). A change in the relative contribution of these two negativities would move the peak of their sum without a change in the timing of either, and the face difference map at the Pain N100 peak lay over right lateral and posterior electrodes rather than over the stimulated representation (Fig. 5a), consistent with a change in the composition of the N100 rather than in its size. In contrast, with constant forearm heat compared against non-painful warmth in randomized order, pain did not change the latency of the N100 or of the P30 after M1 stimulation (De Martino et al. 2023). In the present design, all Baseline blocks preceded all Pain blocks, and a shift that appears at every site, significant at two and close to significance at the third, is what an effect of time in session would produce (see Section 4.12). The earlier N100 was therefore the most consistent latency change across sites, although it may partly reflect time in session.

The N45 peaked about 3 ms earlier during Pain after hand stimulation only (p = .011), and not after face or leg stimulation (Fig. 9a). At the hand representation, the N45 was also larger during Pain (see Section 4.4), so both its amplitude and its latency changed, and the N45 is the TEP component most consistently increased by tonic heat pain after stimulation of M1 (Chowdhury et al. 2023). In contrast, the latencies of the early components did not change with pain after M1 or DLPFC stimulation in a design with a warm control (De Martino et al. 2023), and the shift here was small: in the grand averages, the N45 peaked within 2 ms in both conditions at every site (Fig. 5), and participants without a trough in the window were excluded. The N45 latency change was therefore specific to the hand representation but small and visible only in the individual peaks.

### 4.6. The leg ROI and paradoxical lateralization

The leg ROI was placed over the right M1, opposite to the stimulated left-hemisphere leg representation, at the central electrodes of the right-hemisphere cluster in the leg Pain − Baseline map at 114 ms (Online Resource 1, Fig. S1c). At this ROI, the TEP was more positive during Pain at 88–136 ms, spanning the N100, and less positive at 197–248 ms, whereas the N100 amplitude itself did not differ significantly (p = .099; Fig. 4c). The leg representation lies on the mesial surface of the hemisphere, where generators can be oriented horizontally and project to the scalp over the opposite hemisphere. After tibial-nerve stimulation, the early somatosensory evoked potentials are larger over the hemisphere ipsilateral to the stimulated leg (Cruse et al. 1982), recordings within the interhemispheric fissure show that this paradoxical lateralization arises from a horizontal dipole in the fissure (Lesser et al. 1987), and source analysis places the generator of the P40 in the contralateral foot area, close to the midline, with its positivity pointing toward the ipsilateral hemisphere (Baumgärtner et al. 1998). The leg N100 difference map was consistent with it, negative frontally and positive over midline and right centro-parietal electrodes (Fig. 5c). However, this geometry has been shown for the early somatosensory components (within about 80 ms) rather than for TMS-evoked responses, and it may not apply to every component: the earliest leg component, the P30, was largest at the vertex in both conditions (Fig. 5c). The right-hemisphere leg ROI is therefore justified by the geometry of the mesial leg representation, although for TEPs this geometry is assumed rather than demonstrated.

Because the leg ROI was selected from the Pain − Baseline contrast, tests around 114 ms at this ROI are not independent of the selection. At an ROI selected independently of the contrast, the four electrodes with the most negative potential at the N100 of the leg TEP pooled over conditions (FC2, FC4, FC6, C2), the TEP was also more positive during Pain at 110–131 ms (p = .013; dz = 0.72) and less positive at 189–233 ms, with no significant change in N100 amplitude (p = .248), and the whole-scalp ITC clusters after leg stimulation did not depend on any ROI (Fig. 14e–g). The TMS-EEG studies of experimental pain to date all stimulated the hand or forearm representation (Chowdhury et al. 2023; De Martino et al. 2023, 2024), so these leg results have no direct precedent. The leg ROI lies away from the vertex, where saliency-related responses are largest (Mouraux and Iannetti 2009; Rocchi et al. 2021), but leg stimulation required the highest stimulator output (see Section 4.12). The leg effect around the N100 therefore does not depend on the contrast-based ROI selection, although it has no direct precedent and is the most exposed to sensory input.

### 4.7. Oscillations after face stimulation

After face stimulation, ITC averaged over the whole scalp changed only in segments of 15 ms or less; the only one near the N100 was a lower gamma ITC at 90–100 ms (0.21 vs 0.18; lower in 12 of 14 participants; p = .014), between the Pain and Baseline N100 peaks (82 and 106 ms; Fig. 10e), and at the local ROI, gamma power was briefly higher at 85–90 ms (Online Resource 1, Fig. S4a). Gamma oscillations over the medial prefrontal cortex encode the intensity of tonic heat pain lasting several minutes (Nickel et al. 2017; Schulz et al. 2015), areas engaged by a TMS pulse oscillate at their own natural frequency, which for frontal cortex lies in the fast beta to gamma range (Rosanova et al. 2009), and of the three targets, the face representation lies nearest to frontal cortex. However, those studies measured ongoing gamma activity rather than the phase consistency of a TMS-evoked response, and scalp gamma activity is the most exposed to the cranial-muscle activity evoked by face stimulation (Hernandez-Pavon et al. 2023); the segment was also brief, uncorrected, and not part of any cluster. The gamma ITC change around the N100 after face stimulation is therefore best regarded as a brief, possibly muscle-related deviation rather than a change in phase consistency.

No ITC cluster differed between Pain and Baseline after face stimulation, and the beta ITC decrease was present in only 9 of 14 participants (Online Resource 1, Fig. S8a). The changes after face stimulation were in power instead: theta power was higher during Pain over nine right parieto-occipital electrodes (15–195 ms, p = .044; Fig. 14h), and broadband and gamma power were higher at 260–290 ms over the whole scalp (Fig. 10a, e). ERSP measures total power, including activity that is not phase-locked to the pulse, whereas ITC measures how consistently the phase of the evoked oscillation is aligned to the pulse across trials (Tremblay et al. 2019), so pain can change one without the other. A late M1-specific desynchronization at 200–350 ms scales with the amplitude of motor evoked potentials (Fecchio et al. 2017), so late power changes may also reflect changes in muscle responses, which were not analyzed here. In contrast, a reduction of TMS-evoked phase synchronization during heat pain has been reported after stimulation of the hand representation (De Martino et al. 2024), and was found here after hand and leg stimulation; the theta power cluster was not corrected across tests, and given the length of the theta wavelets, its onset is not interpretable. After face stimulation, pain therefore changed oscillatory power briefly and left the phase consistency of TMS-evoked oscillations unchanged.

### 4.8. Oscillations after hand stimulation

After hand stimulation, pain changed the power of TMS-evoked oscillations only briefly but their phase consistency for much longer. Averaged over the whole scalp, beta power was lower during Pain only at 100–120 ms (p = .023), whereas beta ITC was lower at 80–240 ms and broadband ITC at 85–265 ms (both p < .001), followed by alpha (120–295 ms) and theta ITC (225–350 ms); broadband and gamma power were higher only late, at about 260–310 ms (Fig. 11). Single-pulse TMS of M1 evokes a transient synchronization of beta activity near the stimulated site (Paus et al. 2001), and at 90% rMT an increase in alpha and beta power between about 50 and 200 ms (Gordon et al. 2018), the period in which ITC decreased here. A loss of phase consistency with little change in power indicates that this evoked beta response was still present during Pain but less consistently timed to the pulse across trials (Tremblay et al. 2019). In contrast, during constant forearm heat, pain reduced alpha power near the stimulated M1 (De Martino et al. 2024), which was not observed in this window. After hand stimulation, pain therefore reduced the power of the beta response only briefly at about 100 ms, but its phase consistency, and that of the broadband response, for more than 150 ms.

The loss of phase consistency was also present at the stimulated representation. At the hand ROI, ITC was lower during Pain in the alpha (100–190 ms; 0.45 vs 0.35), beta (100–170 ms; 0.27 vs 0.20), and broadband ranges (105–160 ms), whereas power in these bands did not change in this window (Online Resource 1, Fig. S4b), and this reduction coincided with the smaller N100 at the same ROI (see Section 4.4). At Cz, beta ITC at Baseline showed a second peak at about 100–120 ms that was reduced during Pain (95–115 ms), together with a brief reduction in broadband ITC, whereas beta power did not change (Online Resource 1, Fig. S5b). At 90% rMT, M1 stimulation evokes larger N45, N100, and P180 components than realistic sham stimulation, with differences centered around the vertex (Gordon et al. 2018), indicating that vertex responses in this window are not purely sensory. However, the vertex is also where saliency-related responses to sensory input are largest (Mouraux and Iannetti 2009; Rocchi et al. 2021), so part of the change at Cz may reflect a less salient TMS stimulus during Pain (see Section 4.12). The reduction in phase consistency after hand stimulation was therefore present at the stimulated representation, where it coincided with the smaller N100, and extended to the vertex.

Over the parieto-occipital region, defined by pooling the three clusters of De Martino et al. (2024), beta power and beta ITC at Baseline showed a second peak at about 100–120 ms that was absent during Pain, so that beta power was lower at 85–125 ms, beta ITC at 85–145 ms, and gamma ITC at 105–130 ms; alpha power was lower later, at 130–170 ms, and alpha ITC at 175–270 ms (Online Resource 1, Fig. S7b). The beta change matched the one over the DLPFC in both power and phase consistency (Online Resource 1, Fig. S6b), and these electrodes were part of the hand beta ITC cluster in the whole-scalp test (Fig. 14b). TMS-evoked activity reaches areas connected to the stimulated site (Ilmoniemi et al. 1997), and areas engaged in this way oscillate at their own natural frequency, in the beta range (13–20 Hz) for parietal and in the alpha range for occipital cortex (Rosanova et al. 2009), so the Baseline beta peak at about 100–120 ms is consistent with parietal cortex engaged by the M1 pulse, and its loss during Pain with weaker, or less consistently timed, propagation to this region. However, volume conduction from central sources cannot be excluded at the sensor level, and the present data do not show whether the change lay in the response propagated from M1 or in the state of the receiving region (see Section 4.10). After hand stimulation, pain therefore reduced the phase consistency of beta activity both at the stimulated representation and over remote parietal electrodes, consistent with less consistently timed propagation from M1.

### 4.9. Oscillations after leg stimulation

After leg stimulation, phase consistency around the N100 was lower across more frequency bands than after hand stimulation, without a sustained change in power. Broadband ITC was already lower during Pain around the N45, at 40 ms (0.45 vs 0.41; lower in 12 of 14 participants; Fig. 12a), and at Cz at 20–50 ms (Online Resource 1, Fig. S5c), although over the whole scalp this was a single time point close to the interpolated window. Over the whole scalp, ITC was lower during Pain around and after the N100 in the broadband, beta, alpha, and theta ranges, whereas power changed only in the theta band, later (Fig. 12). At the local ROI, ITC was lower in the theta, alpha, beta, and broadband ranges at about 90–180 ms (Online Resource 1, Fig. S4c); the reduction was strongest at Cz (broadband 70–175 ms, beta 85–160 ms) and appeared over the parieto-occipital region only briefly (120–135 ms; Online Resource 1, Figs. S5c and S7c). As after hand stimulation, the reduction fell in the window of the TMS-evoked beta response (Paus et al. 2001; Gordon et al. 2018), which was therefore likely less consistently timed during Pain. In contrast to the hand, however, the reduction was centered on the vertex, where saliency-related responses to sensory input are largest (Mouraux and Iannetti 2009; Rocchi et al. 2021), and leg stimulation required the highest stimulator output (see Section 4.12). After leg stimulation, pain therefore reduced the phase consistency of TMS-evoked oscillations around the N100 across theta to beta frequencies, centered on the vertex rather than extending to parietal electrodes.

### 4.10. Why the pain effect differed between sites

The timing of the nociceptive input relative to the TMS pulse also differed between sites. TMS was delivered about 1 s after each heat peak at all three sites, and the pain effect differed between sites in timing: over the DLPFC, the change fell in the N45 window after face stimulation and in the N100 window after hand and leg stimulation (see Section 4.2), and the ITC reduction began at about 80 ms after hand and leg stimulation but was absent after face stimulation. The latency of C-fiber-mediated pain depends on conduction distance (Price and Dubner 1977), being about 1 s from the hand (Ploner et al. 2002) and longer from the lower limb (Staud et al. 2007), so the pulse probed a different phase of C-fiber processing at each site, presumably later relative to the C-fiber volley at the face and earlier at the leg, where it may have preceded the arrival of the volley. In contrast, the thermode remained above C-fiber heat thresholds for several seconds in each cycle (Schepers and Ringkamp 2010), so the afferent drive was not a single volley, and stimulator output also differed between sites (see Section 4.12). The gap between the rMT and the cortical excitability threshold measured with EEG is also wider for the leg than for the hand representation (Nazarova et al. 2026), so 90% rMT may have stimulated the leg representation further above its cortical threshold. The fixed delay after the heat peak therefore probed a different phase of C-fiber processing at each site, which may contribute to the site differences in the timing of the pain effect.

The bands in which pain changed the response also differed between sites: beta and broadband ITC after hand stimulation, theta to beta ITC after leg stimulation, and only a brief gamma segment after face stimulation, with a loss of the posterior beta–gamma response at about 100–120 ms after hand stimulation alone (see Sections 4.7–4.9). Areas engaged by a TMS pulse oscillate at their own natural frequency, alpha for occipital, beta for parietal, and fast beta to gamma for frontal cortex (Rosanova et al. 2009), so changes in propagation from different representations to different areas may appear in different bands. The three representations also differ in the location and timing of their TMS-evoked responses without pain (Namdar et al. 2026), so pain may alter a different response at each site. The state of the receiving areas may also change, since pain suppresses alpha and beta oscillations over sensorimotor and occipital areas (Ploner et al. 2017), attention to painful stimuli further reduces parietal alpha (May et al. 2012), and tonic muscle pain increases parietal alpha-1 power (Le Pera et al. 2000). Because pain demands attention (Eccleston and Crombez 1999), sustained pain could change the ongoing state of posterior cortex, so that activity reaching it from M1 is aligned less consistently with the pulse, and a related account, in which pain disengages posterior areas through the corticothalamic loops that pace posterior alpha, was proposed for the alpha ITC decrease after M1 stimulation (De Martino et al. 2024). In contrast, most mental processes suppress alpha, so this effect is not specific to pain (Ploner et al. 2017), and the posterior change occurred after hand but not after face stimulation although pain intensity did not differ between sites, so a general change in brain state would not by itself explain the site dependence; whether ongoing activity before the pulse changed during Pain was not tested here. The band differences therefore more likely reflect the stimulated representation and the areas its activity reaches than a general change in brain state with pain.

### 4.11. Phase consistency across the scalp and between sites

After hand stimulation, pain reduced phase consistency over almost the entire scalp. In the whole-scalp cluster tests, beta ITC (13–29 Hz) was lower during Pain at 70–190 ms over 55 of the 62 electrodes and broadband ITC (8–45 Hz) at 75–225 ms over 57 electrodes (both p < .001; Fig. 14b, c), and both clusters remained significant after Bonferroni correction across the 40 whole-scalp tests; alpha ITC was lower later, over 19 frontal electrodes at 130–285 ms (p = .011; Fig. 14d), and no ERSP cluster differed. TMS-evoked activity spreads from the stimulated site to connected areas (Ilmoniemi et al. 1997), and global measures of the TEP index how far the response to the pulse engages distant areas; during constant forearm heat, the global response to M1 stimulation decreased relative to non-painful warmth, whereas that to DLPFC stimulation did not (De Martino et al. 2023). A less consistently timed response of the stimulated hand representation would therefore be expected to lower phase consistency at distant electrodes as well. However, at the sensor level, a widespread cluster can also arise by volume conduction from a few strong sources, responses to M1 TMS resemble sensory-evoked responses from about 60 ms onwards (Biabani et al. 2019). The widespread reduction in beta and broadband ITC after hand stimulation was therefore the most robust pain effect in this study.

After leg stimulation, the ITC clusters were smaller and extended to a lower frequency. Beta ITC was lower during Pain at 55–165 ms over 42 electrodes (p = .004), broadband ITC at 90–170 ms over 34 electrodes (p = .006), and theta ITC at 180–340 ms over 26 electrodes (p = .009; Fig. 14e–g), and the beta decrease was present in 12 of 14 participants (Online Resource 1, Fig. S8a). As after hand stimulation, the beta and broadband clusters fell in the window of the TMS-evoked beta response (Paus et al. 2001). In contrast, the reduction was strongest at the vertex (see Section 4.9), where saliency-related responses are largest (Mouraux and Iannetti 2009; Rocchi et al. 2021), and the latency of the theta cluster is not interpretable. After leg stimulation, pain therefore reduced phase consistency over fewer electrodes than after hand stimulation, but across a wider range of frequencies, from theta to beta.

Comparisons between sites located the site difference mainly in the beta response at about 100 ms (Fig. 13). Over the whole scalp, the pain-related change in beta power (105–120 ms; hand −0.49 vs face −0.05 dB) and beta ITC (85–135 ms; hand −0.08 vs face −0.01) differed between hand and face stimulation, as did beta power and ITC over the parieto-occipital region (95–130 ms; Online Resource 1, Fig. S7d), and at Cz the beta ITC change after face stimulation differed from that after both hand and leg stimulation (95–115 ms; Online Resource 1, Fig. S5d). This corresponds to the beta response evoked by TMS of M1 (Paus et al. 2001), which pain reduced after hand but not after face stimulation. Other differences were brief: alpha ITC differed between face and leg stimulation near the P60 (80–90 ms; face +0.01, leg −0.05), and gamma ITC between hand and leg stimulation near the N45 (45 ms; hand +0.02, leg −0.03; at Cz 35–50 ms). However, ERSP was expressed relative to each condition’s own pre-stimulus power, which tonic pain may itself change (Ploner et al. 2017), the gamma difference lay close to the interpolated window, and the face data are the most exposed to muscle artifacts. Between sites, pain therefore differed mainly in the beta response at about 100 ms, which it reduced after hand but not after face stimulation.

The only site difference that survived cluster correction was in theta ITC. The pain-related change in theta ITC differed between sites in a cluster over 18 central and right parieto-occipital electrodes (205–350 ms, p = .039; Fig. 14a), consistent with the theta ITC reduction after leg but not face stimulation over the whole scalp (135–345 ms; face +0.01, leg −0.06; Fig. 13) and at Cz (Online Resource 1, Fig. S5d), whereas no cluster in the whole-scalp TEP (largest p = .573; Fig. 7a) and no ERSP cluster differed between sites, and the change in GMFP did not differ either (Friedman p = .135, Kendall’s W = .14; Online Resource 1, Fig. S3b). The bands in which phase consistency decreased, theta to beta but not gamma, are those whose power was periodically modulated by the same type of slow sinusoidal heat (Colon et al. 2017), although that study measured ongoing power rather than the phase consistency of evoked responses. However, the theta cluster was not corrected across tests, and with 14 participants, the absence of site dependence in the TEP and GMFP does not show that the pain effect was the same at all three sites. The only corrected evidence that the pain effect depended on the stimulated representation was therefore the theta ITC, which decreased after leg but not after face stimulation.

A pain-related reduction in TMS-evoked phase synchronization has been reported once before: during constant forearm heat, M1 stimulation at 90% rMT evoked less alpha phase synchronization than during non-painful warmth over parieto-occipital clusters between about 6 and 300 ms, a decrease that the authors related to the corticothalamic loops that pace posterior alpha and that correlated with heat and cold pain thresholds (De Martino et al. 2024). The present results agree that pain reduces the phase consistency of the response to stimulation of the hand representation, and extend this to the beta and broadband ranges, to most of the scalp, and to the leg representation. In contrast, the clearest reduction here was in the beta rather than the alpha band, it was absent after face stimulation, and it was not related to thermal thresholds (see below); these differences may follow from the designs, since De Martino et al. applied constant forearm heat that engages both Aδ and C nociceptors, timed TMS independently of the heat, used a randomized warm control, and tested predefined clusters in the alpha and beta bands, whereas the sinusoidal heat used here favored C-fiber input (Colon et al. 2017), was applied to the body part of each stimulated representation, was time-locked to the heat peak, and was tested over the whole scalp. Reduced phase consistency of TMS-evoked oscillations is therefore a replicated pain effect after hand stimulation, but its frequency band and extent depend on the paradigm.

Across participants, the pain-related decrease in beta ITC was consistent and reliable but was not tied to pain sensitivity. It occurred in 13 of 14 participants after hand stimulation and in 12 of 14 after leg stimulation, but in only 9 of 14 after face stimulation (Online Resource 1, Fig. S8a), and at the hand and leg it was moderately reliable across independent halves of the trials (Spearman–Brown corrected .72 and .78; Online Resource 1, Fig. S8b). After hand stimulation, participants with stronger overall phase-locking showed a larger decrease (ρ = −.64; Online Resource 1, Fig. S8c), a dependence on the baseline level that was not explained by regression to the mean, which Oldham’s method avoids (Oldham 1962). The change was not related to thermal or motor thresholds, questionnaire scores, pain ratings, or the position of the Pain block (Online Resource 1, Fig. S8d), unlike the posterior alpha ITC decrease during forearm heat, which correlated with heat and cold pain thresholds (De Martino et al. 2024), and unlike resting sensorimotor peak alpha frequency, which predicts individual sensitivity to prolonged pain (Chowdhury et al. 2025; Furman et al. 2020). A participant’s change at one site also did not predict their change at another (ρ = −.28 to .27), so the participants with the largest decrease differed between representations, as during acute heat pain, when about half of participants showed their main reduction in excitability at either M1 or the DLPFC (De Martino et al. 2023). The ITC change therefore behaved as a reliable within-person state change rather than as a marker of individual pain sensitivity.

### 4.12. Sensory input and time in session

Sensory input from the TMS pulse is unlikely to explain the ITC reduction as a whole. No ITC reduction occurred after face stimulation, although the click was present and pain ratings were equal; the change at about 100 ms was largest after hand stimulation, although stimulator output was highest for the leg; and after hand stimulation the reduction extended to parieto-occipital electrodes, away from the vertex (see Sections 4.8 and 4.11). Despite padding and masking, responses to M1 stimulation resemble those to a sensory control stimulus from about 60 ms onwards (Biabani et al. 2019), and over parietal and frontal sites real and realistic sham stimulation can evoke similar potentials (Conde et al. 2019); with appropriate masking, however, lateralized responses near the stimulated site reflect cortical activation, whereas sensory responses appear as vertex components at about 100–200 ms (Rocchi et al. 2021) whose size depends on stimulus saliency (Mouraux and Iannetti 2009), and at 90% rMT M1 stimulation evokes larger potentials and oscillatory responses than realistic sham (Gordon et al. 2018). In contrast, because pain demands attention (Eccleston and Crombez 1999), a less salient TMS stimulus during Pain could reduce such a sensory contribution, the masking used earplugs and white noise rather than noise matched to the click (Rocchi et al. 2021), and no sham or sensory control condition was included. A sensory or attentional contribution therefore cannot be excluded, particularly at the vertex and after leg stimulation, but it does not account for the site pattern of the ITC reduction.

Time in session affected the late and latency effects more than the ITC reduction. All Baseline blocks preceded all Pain blocks, and the decrease in GMFP, which began after 150 ms after hand (161–253 ms) and leg stimulation (164–231 ms; Fig. 4e, f), grew with the position of the Pain block within the session (Online Resource 1, Fig. S9), whereas the ITC change was not related to block position after hand or leg stimulation (Online Resource 1, Fig. S8d); after face stimulation, a larger change for later blocks was one of 36 uncorrected correlations. During constant forearm heat compared with non-painful warmth in randomized order, pain reduced GMFP after M1 stimulation but did not change N100 latency (De Martino et al. 2023), so the earlier N100 here may partly reflect time in session (see Section 4.5). Other late effects, a smaller P180 after hand and leg stimulation from about 160 ms (Online Resource 1, Fig. S1b, c) and alpha ITC reductions over the DLPFC and parieto-occipital region from about 150 ms after hand stimulation (Online Resource 1, Figs. S6b and S7b), fall in the window most exposed to sensory contributions (Biabani et al. 2019; Rocchi et al. 2021); the smaller late power decrease at the hand ROI at 205–330 ms (Online Resource 1, Fig. S4b) falls in the window of an M1-specific desynchronization at 200–350 ms that scales with MEP amplitude (Fecchio et al. 2017), so changes in muscle responses, which were not analyzed, could contribute. The late GMFP and component changes and the N100 latency shift therefore cannot be separated from time in session or sensory input, whereas the ITC reduction at about 100 ms after hand and leg stimulation can be more readily attributed to pain.

### 4.13. Future directions and implications

Studies with a non-painful warm control, counterbalanced conditions, and a sensory control condition are needed to confirm that these changes reflect pain rather than time in session or sensory input (see Section 4.12). Pulses timed at several delays after the heat peak would test whether the site differences in timing reflect the phase of C-fiber processing probed at each site (see Section 4.10), and source-level analyses would show whether the widespread ITC reduction after hand stimulation lies in the stimulated representation or in the areas its activity reaches (see Section 4.11). Because TMS-evoked oscillations over M1 before treatment predicted the response to repetitive TMS of M1 in chronic pain (De Martino et al. 2026), the site dependence observed here suggests that such markers may need to be established for each body-part representation rather than generalized from the hand.

### 4.14. Limitations

This study has several limitations. First, with 14 participants, moderate differences between stimulated sites may have gone undetected (see Sections 4.1 and 4.11). Second, all Baseline blocks preceded all Pain blocks and there was no non-painful warm condition, so the Pain − Baseline contrast cannot separate pain from time in session, or from the sensation of heat and the attention it draws (see Section 4.12). For the same reason, thermal thresholds were measured after the Baseline blocks, and the repeated painful ramps of threshold testing fell between the two conditions. Third, the design included no sham or sensory control condition, and auditory masking used white noise rather than noise matched to the TMS click, so sensory contributions cannot be excluded, particularly for late components and at the vertex (see Section 4.12). Fourth, although the stimulus was C-fiber selective by design, pain descriptors suggested some Aδ contribution at the hand, and the TMS delay of 1 s after the heat peak suited C-fiber input from the hand (Ploner et al. 2002) but may have preceded the C-fiber volley from the leg (Staud et al. 2007; see Section 4.10). Fifth, HPTs were obtained with ramped stimuli, which include a reaction-time artifact that grows with the distance from the brain (Rolke et al. 2006b) and do not correspond directly to the repeated sinusoidal stimulus. Sixth, each Pain block was divided into four runs of 25 heat cycles separated by ≈2.8 min breaks. This was necessary because the thermode heated up after about 25 consecutive cycles and had to cool down before the next run, but it meant that the heat stimulus was not continuous over the whole block. Seventh, more caution was used to remove scalp-muscle and decay artifacts from the face data. Eighth, N100 latencies were picked semi-automatically; the wavelets spread activity in time by about ±280 ms for theta, ±140 ms for alpha, and ±37 ms at the lowest gamma frequency, which limits the timing of theta, alpha, and early effects; point-by-point ROI segments were not corrected for multiple comparisons, and cluster tests were corrected across electrodes and time points but, except where Bonferroni correction is stated, not across the 40 tests; and interhemispheric propagation (Supplementary Results in Online Resource 1) was assessed at the sensor level after stimulation of the left hemisphere only, with the leg estimate not interpretable because its paramedian electrodes on either side of the midline may both record the stimulated leg area (Supplementary Methods S1 in Online Resource 1). Ninth, sex was self-reported, the sample included more male (n = 10) than female participants (n = 4), and gender was not assessed, so sex or gender differences in the pain effect could not be examined and the results may not generalize equally to all participants. Finally, ERSP was expressed relative to each condition’s own pre-stimulus power, and ongoing oscillatory activity may itself differ between Pain and Baseline. ERSP differences may therefore partly reflect pre-stimulus state; ITC does not depend on a baseline.

## 5. Conclusions

C-fiber-selective, ultra-slow sinusoidal heat produced similar and stable pain at the face, hand, and leg, yet its effect on the TMS-evoked response depended on the stimulated M1 representation. Over the DLPFC, the change fell in the N45 window after face stimulation and in the N100 window after hand and leg stimulation, consistent with a pain-related frontal process whose latency depended on the stimulated representation. After hand and leg stimulation, pain reduced the phase consistency of TMS-evoked oscillations around the N100 without a cluster-level change in their power, whereas after face stimulation phase consistency was unchanged; after hand stimulation, the reduction extended over most of the scalp. At both sites, the reduction was reliable within participants but did not track individual pain sensitivity. In the TEP, pain reduced the N100 and increased the N45 at the stimulated hand representation and reduced the response around the N100 after leg stimulation. Because all Baseline blocks preceded all Pain blocks, the late and latency effects cannot be separated from time in session, whereas the reduction in phase consistency at about 100 ms is more readily attributed to pain. Pain therefore affects the response of different body-part representations of M1 differently, so motor cortex markers of pain may need to be established for each representation.

## Supporting information

Online Resource 1

## Acknowledgements

The authors thank all research participants for their time and contribution to this study.

## Statements and Declarations

### Ethics approval

This study was performed in line with the principles of the Declaration of Helsinki. Approval was granted by the Institutional Review Board of New Jersey Institute of Technology (IRB# 2508057721, approved 22 October 2025).

### Consent to participate

Written informed consent was obtained from all individual participants included in the study.

Consent to publish Not applicable.

### Data availability

The data supporting the findings of this study are available from the corresponding author upon reasonable request.

### Code availability

The code can be made available on reasonable request from the corresponding author.

### Author contributions

Negar Namdar: Conceptualization; Methodology; Investigation; Data curation; Formal analysis; Visualization; Writing – original draft; Writing – review & editing.

Marwa Ibrahim: Investigation; Writing – review & editing.

Ava Manafi: Investigation; Writing – review & editing.

Vimal Jai Kirithika Vimalanathan Sankarapandian: Formal analysis; Writing – review & editing.

Alex Y. Bekker: Methodology; Writing – review & editing.

Elisa Kallioniemi: Conceptualization; Methodology; Resources; Supervision; Project administration; Funding acquisition; Writing – review & editing

### Declaration of generative AI and AI-assisted technologies in the manuscript preparation process

During the preparation of this work, the authors used Claude (Anthropic) in order to edit the language and format the manuscript. After using this tool, the authors reviewed and edited the content as needed and take full responsibility for the content of the publication.

