## Supplementary material for "C-fiber heat pain changes EEG responses to transcranial magnetic stimulation differently in the face, hand, and leg motor cortex": Online Resource 1

Journal: Brain Topography

Corresponding author: Elisa Kallioniemi, Department of Biomedical Engineering, New Jersey Institute of Technology, Newark, NJ 07102, USA. E-mail: elisa.kallioniemi@njit.edu

*Citations in this file refer to the reference list of the main article.*

### Supplementary Information

#### Supplementary Methods

##### S1. Contralateral M1 responses and interhemispheric signal propagation

Interhemispheric signal propagation (ISP) was computed following Ginatempo et al. (2025). The TEP was rectified and averaged over six electrodes around the stimulated (left) M1 representation and the homologous electrodes over the contralateral (right) M1:

- Hand: FC1, FC3, C1, C3, CP1, CP3 and FC2, FC4, C2, C4, CP2, CP4;
- Face: FC3, FC5, C3, C5, F3, F5 and FC4, FC6, C4, C6, F4, F6.

TMS-evoked activity was the mean rectified amplitude from 15 to 150 ms at the stimulated M1 and from 20 to 160 ms at the contralateral M1; the later window allows for transcallosal conduction. The original stimulated-M1 window starts at 10 ms (Ginatempo et al. 2025); it was started at 15 ms here because the data before 15 ms had been removed and interpolated. ISP was the ratio of contralateral to stimulated activity. For the leg, which Ginatempo et al. did not test and whose M1 representation lies on the mesial surface, paramedian electrodes on either side of the midline were used (FC1, C1, CP1 and FC2, C2, CP2); the leg ISP is therefore exploratory. Because the leg representation projects to the scalp over the opposite hemisphere (see Section 2.6), the right-hemisphere electrodes may also record the stimulated leg area, so the leg ISP cannot separate stimulated from contralateral activity. Because only the left hemisphere was stimulated, the interhemispheric balance (the ratio of left- to right-hemisphere ISP) could not be computed, and interhemispheric inhibition measured with paired-pulse MEPs was not recorded. Stimulated activity, contralateral activity, and ISP were compared between Pain and Baseline, the change in ISP between the three site pairs, and contralateral with stimulated activity within each condition, all with paired-sample t-tests (Wilcoxon signed-rank tests as a check; uncorrected p < .05). To test whether the pain effect differed between the hemispheres (hemisphere × condition), the Pain − Baseline change in stimulated activity was compared with the change in contralateral activity with a paired-sample t-test for each site. Because the absence of a significant change does not show that a response is unchanged, the 95% confidence interval of the contralateral change is reported.

##### S2. Individual differences in the ITC change

For each participant and site, the Pain − Baseline change in beta ITC (13–29 Hz) was averaged over all 62 electrodes and 70–190 ms, the band and window of the strongest whole-scalp cluster (Fig. 14b); using a group-level window to measure individual variation does not bias correlations between participants. Its split-half reliability was estimated by recomputing ITC separately from the odd and even trials of the trial set used for the main analysis (Spearman correlation between halves, with the Spearman–Brown correction for full length). Dependence on the size of the response was tested with Oldham's method (Oldham 1962), correlating the change with the mean of Baseline and Pain ITC. The change was correlated (Spearman) with heat pain and warm detection thresholds, rMT, PCS, PANAS positive and negative affect, the mean peak and trough pain ratings, and the position of the site's Pain block, separately for each site (n = 14) and pooled over sites after ranking within each site. The number of participants with a decrease was compared with chance using a two-sided sign test. p values are uncorrected.

#### Supplementary Figures and Results

Point-by-point paired-sample t-tests at 1 ms resolution, 15–350 ms (n = 14); uncorrected p < .05 (see Section 2.8). Dashed box = removed/interpolated window (−2 to 15 ms); baseline −100 to −10 ms.

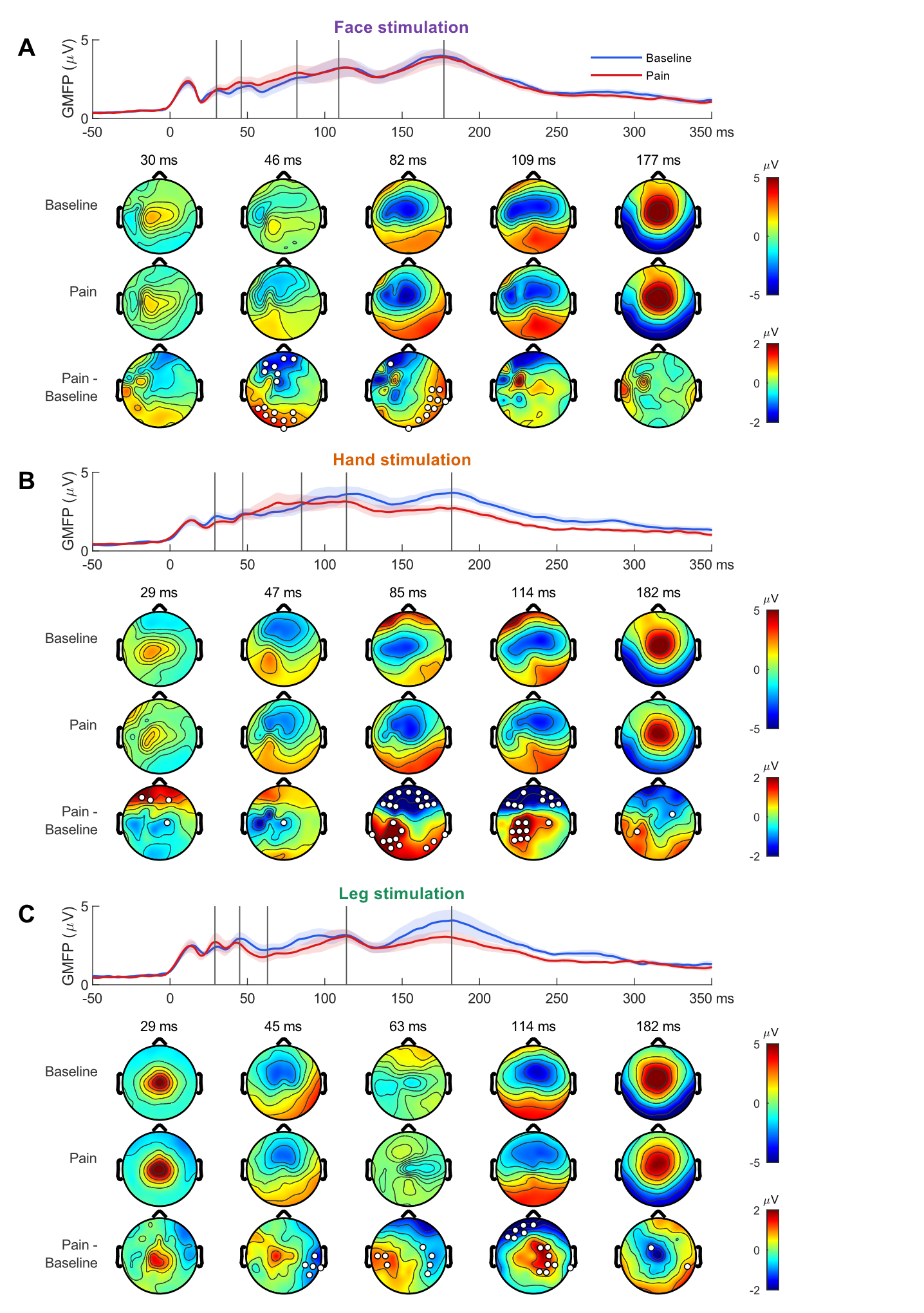

**Fig. S1 Scalp topographies of the TMS-evoked potential (TEP) during Baseline and Pain at the main global mean field power (GMFP) peaks.** **(a–c)** Face (a), hand (b), and leg (c) stimulation. Top: GMFP (mean ± SE; Baseline blue, Pain red); vertical lines mark the latencies of the maps below. **Latencies:** the six most prominent peaks (15–300 ms) of the GMFP of the grand average pooled over Baseline and Pain, chosen independently of the Pain − Baseline contrast; the five before 200 ms are shown. Face 30, 46, 82, 109, and 177 ms; hand 29, 47, 85, 114, and 182 ms; leg 29, 45, 63, 114, and 182 ms. **Maps:** TEP averaged over ±5 ms around each latency, for Baseline (top row), Pain (middle), and Pain − Baseline (bottom). Baseline and Pain maps use a fixed scale of ±5 µV and difference maps ±2 µV (jet color scale with contour lines). White circles: electrodes where Pain and Baseline differed (paired-sample t-test, p < .05 uncorrected; n = 14). TEP baseline correction: −100 to −10 ms.

Abbreviations: SE, standard error of the mean; TMS, transcranial magnetic stimulation

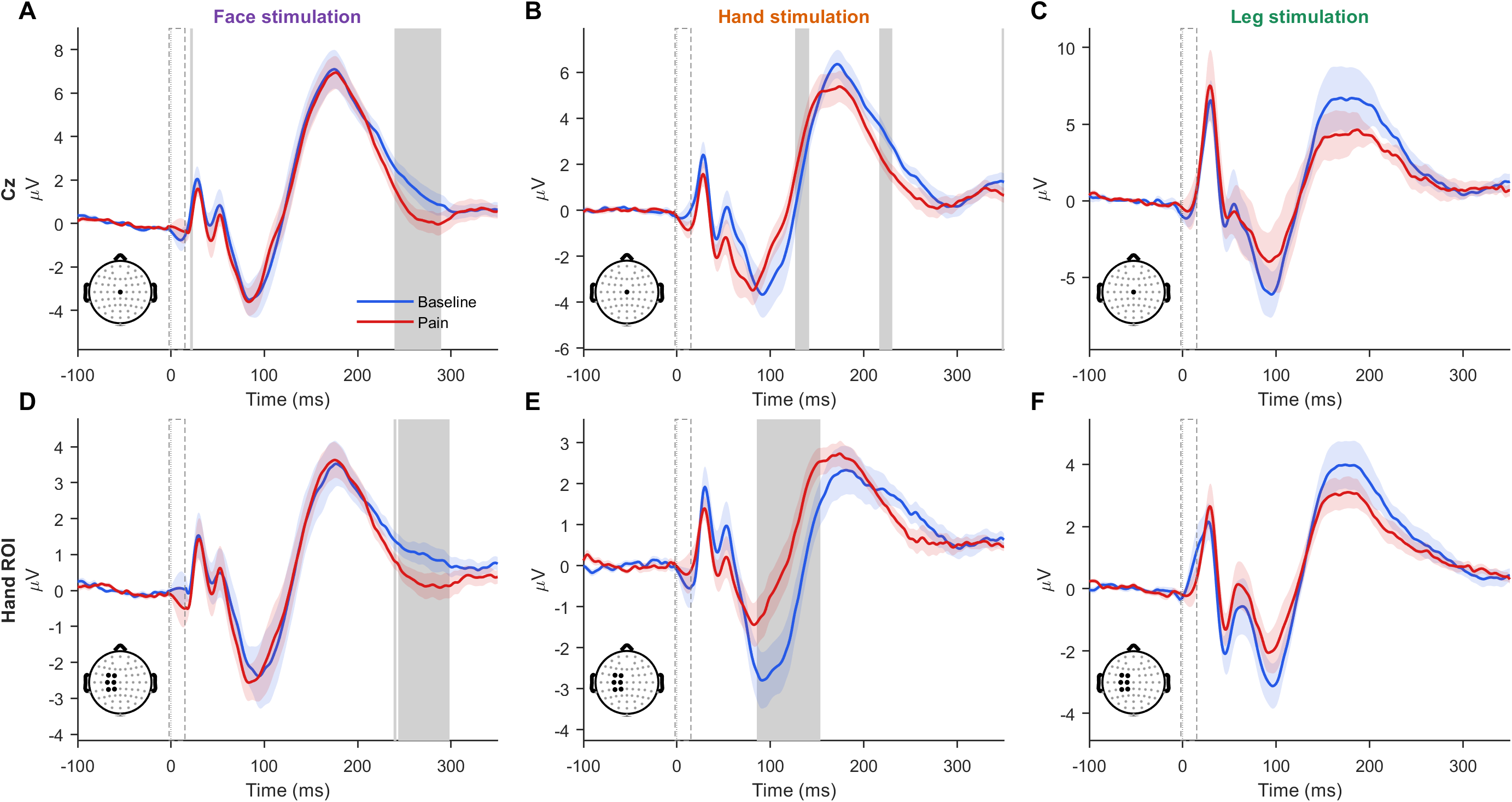

**Fig. S2 TMS-evoked potentials at two fixed recording ROIs after face (left column), hand (middle), and leg (right) stimulation, Baseline vs Pain.** Rows: Cz (a–c) and the hand ROI (C1, C3, FC1, FC3, CP1, CP3; d–f). Gray bands: p < .05. The head at the lower left of each panel marks the ROI electrodes of that row in black. Cz: face, Pain < Baseline at 21–23 and 240–289 ms; hand, Pain > Baseline at 127–141 ms and Pain < Baseline at 217–230 and 348–350 ms; leg, no time point with p < .05. Hand ROI: panel E repeats Fig. 4b (Pain > Baseline at 86–153 ms); face, Pain < Baseline at 239–241 and 244–298 ms; leg, no time point with p < .05.

Abbreviations: ROI, region of interest; TMS, transcranial magnetic stimulation

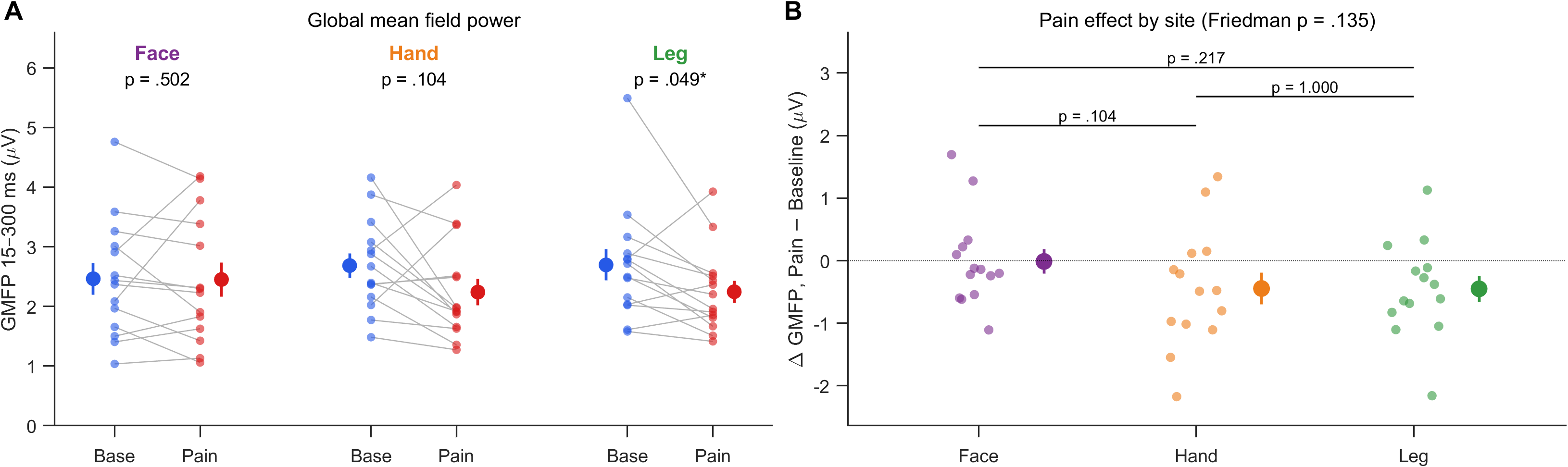

**Fig. S3 Global mean field power (GMFP) during Baseline and Pain at the face, hand, and leg motor representations.** (a) GMFP averaged over 15–300 ms for each participant (small dots; gray lines connect a participant's Baseline and Pain values). Large markers show mean ± SE. p-values: Wilcoxon signed-rank test, Pain vs Baseline. (b) Pain − Baseline difference in GMFP by site. Dots show participants (jittered horizontally); large markers show mean ± SE. The title gives the Friedman test across sites; brackets give uncorrected pairwise Wilcoxon signed-rank tests. n = 14. TMS-evoked potential baseline correction: −100 to −10 ms. * p < .05.

Abbreviations: Base, Baseline; GMFP, global mean field power; SE, standard error of the mean; TMS, transcranial magnetic stimulation

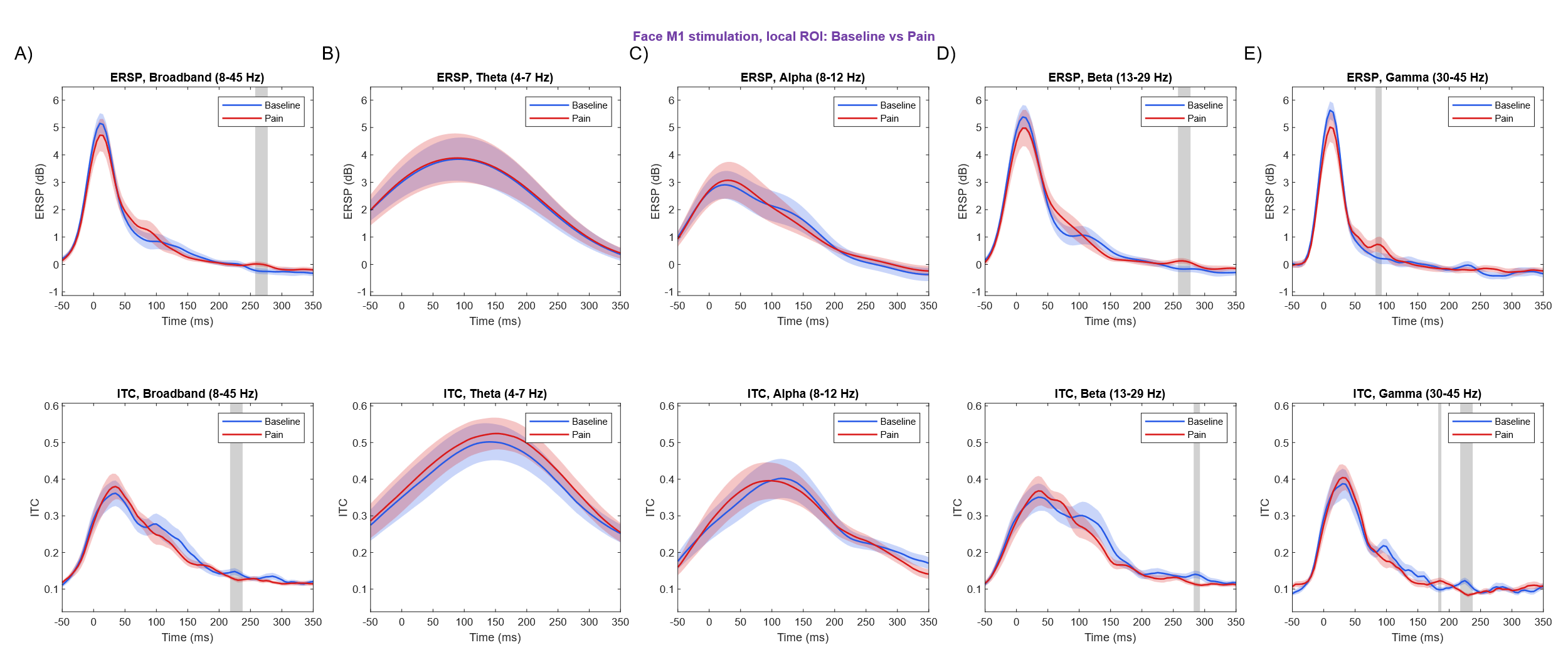

**Fig. S4a Event-related spectral perturbation (ERSP) and inter-trial coherence (ITC) at the local region of interest after face stimulation, Baseline vs Pain.** **(a–e)** Broadband (8–45 Hz; a), theta (4–7 Hz; b), alpha (8–12 Hz; c), beta (13–29 Hz; d) and gamma (30–45 Hz; e). Top: ERSP (dB relative to the pre-stimulus baseline); bottom: ITC. Baseline in blue, Pain in red; lines show the mean and shading the SE (n = 14). **Gray bands** inside each panel mark time points where Pain and Baseline differed (paired-sample t-tests at 5-ms steps, 15–350 ms, uncorrected p < .05). Morlet wavelets (3.5 cycles); ERSP baseline −600 to −200 ms (8–45 Hz) or −650 to −350 ms (4–7 Hz). Trial counts were equalized within each participant. Values before ~15 ms, and theta and alpha values within ~140–280 ms of the pulse, include the interpolated −2 to 15 ms period (see Section 2.7).

Abbreviations: M1, primary motor cortex; ROI, region of interest; SE, standard error of the mean

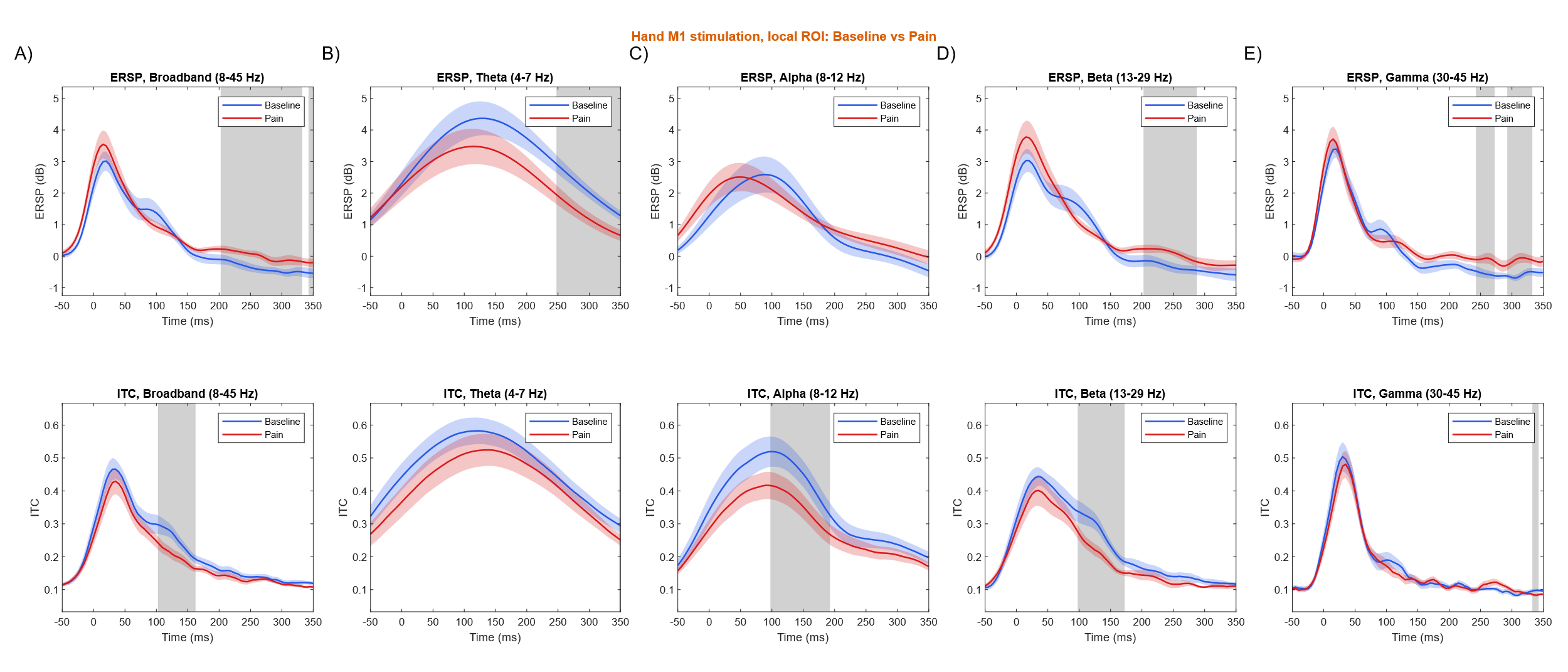

**Fig. S4b Event-related spectral perturbation and inter-trial coherence at the local region of interest after hand stimulation, Baseline vs Pain.** Layout, statistics, and settings as in Fig. S4a (n = 14).

Abbreviations: ERSP, event-related spectral perturbation; ITC, inter-trial coherence; M1, primary motor cortex; ROI, region of interest; SE, standard error of the mean

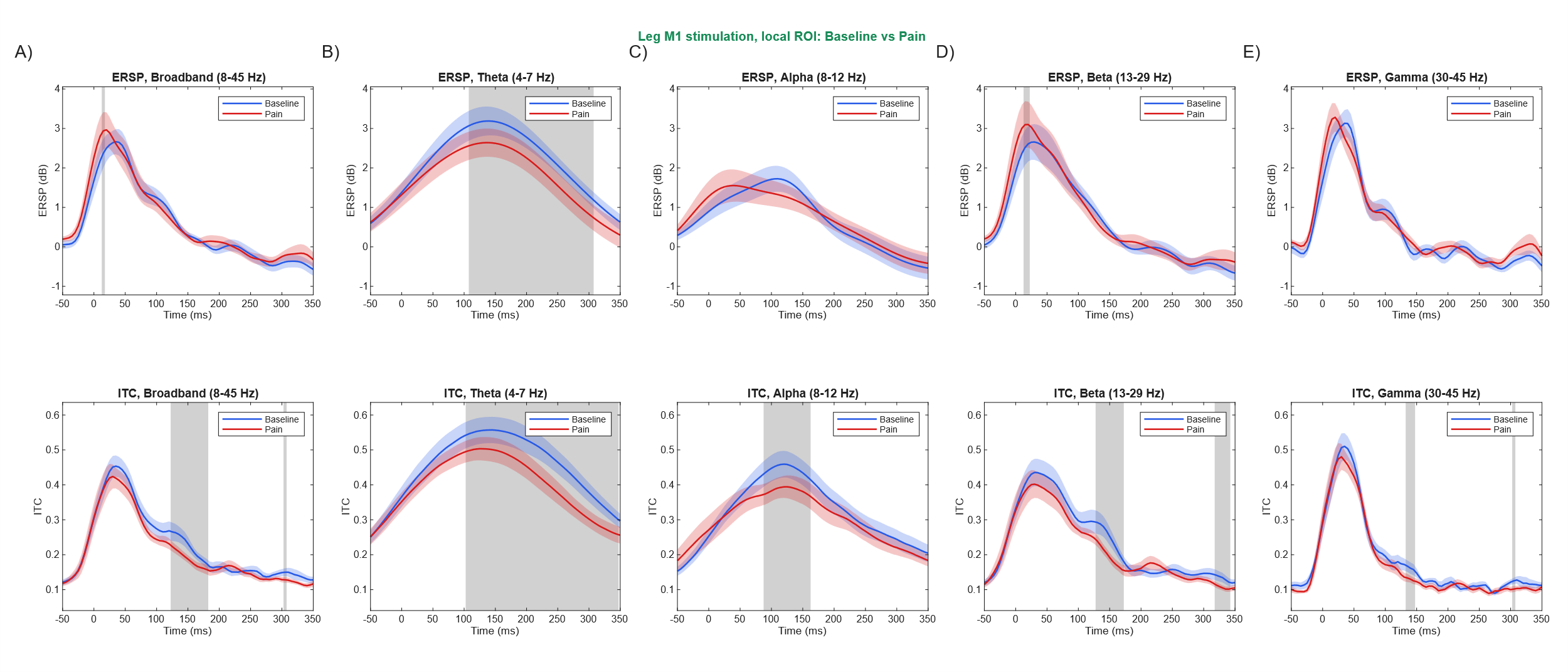

**Fig. S4c Event-related spectral perturbation and inter-trial coherence at the local region of interest after leg stimulation, Baseline vs Pain.** Layout, statistics, and settings as in Fig. S4a (n = 14).

Abbreviations: ERSP, event-related spectral perturbation; ITC, inter-trial coherence; M1, primary motor cortex; ROI, region of interest; SE, standard error of the mean

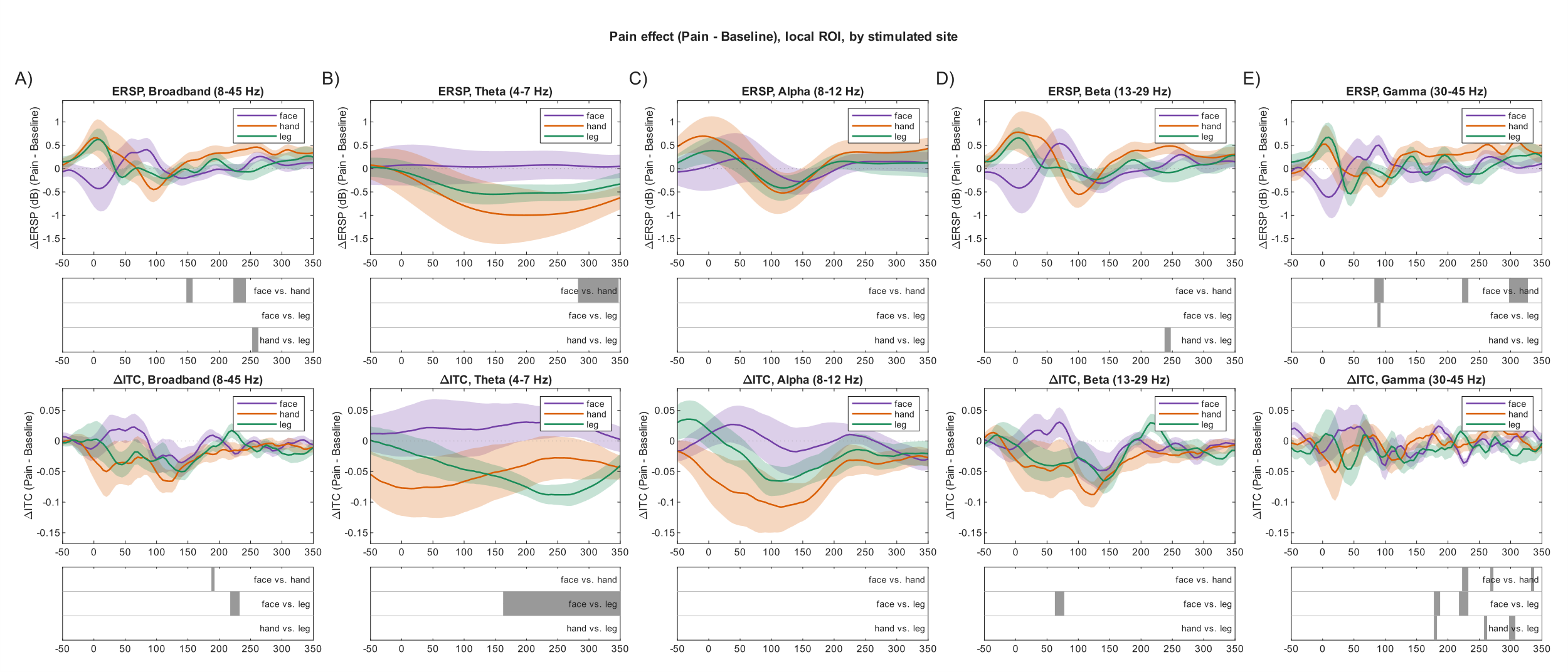

**Fig. S4d Pain-related change (Pain − Baseline) in event-related spectral perturbation (ERSP) and inter-trial coherence (ITC) at the local region of interest, by stimulated site.** **(a–e)** Broadband (a), theta (b), alpha (c), beta (d), and gamma (e). Top: ΔERSP (dB); bottom: ΔITC. Face in purple, hand in orange, leg in green; lines show the mean and shading the SE (n = 14). The dotted line marks zero change. **Strips** below each panel: gray marks time points where the change differed between the two sites named in each row (paired-sample t-tests at 5-ms steps, 15–350 ms, uncorrected p < .05). Settings as in Fig. S4a.

Abbreviations: ROI, region of interest; SE, standard error of the mean; Δ, change from Baseline to Pain (Pain − Baseline)

Figs. S5–S7: ERSP and ITC at Cz, the left DLPFC ROI, and the parieto-occipital ROI, with the same layout, settings, and statistics as Figs 10–13 (see Section 2.7). Parts (a–c) show Baseline vs Pain after face, hand, and leg stimulation; part (d) compares the Pain − Baseline change between sites. Columns: broadband (8–45 Hz), theta (4–7 Hz), alpha (8–12 Hz), beta (13–29 Hz), gamma (30–45 Hz); top row ERSP, bottom row ITC. Mean ± SE, n = 14. Significance (paired-sample t-tests at 5-ms steps, 15–350 ms, uncorrected p < .05) is shown as gray bands inside the panels in parts a–c and as gray ribbons in the strips under the panels in part d. Segments shorter than 25 ms are not listed below.

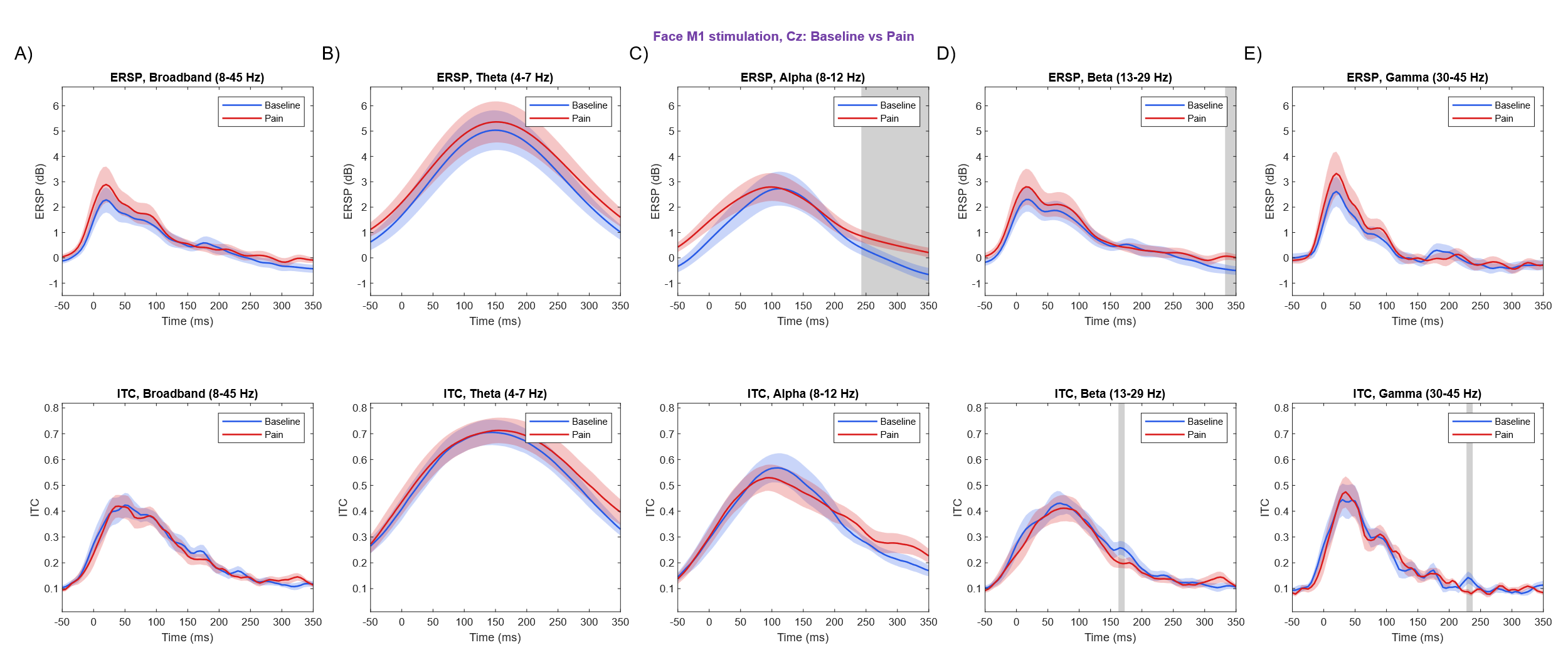

**Fig. S5a ERSP and ITC at Cz.** (a) Face: alpha ERSP higher during Pain at 245–350 ms (min p = .002).

Abbreviations: ERSP, event-related spectral perturbation; ITC, inter-trial coherence; M1, primary motor cortex; SE, standard error of the mean

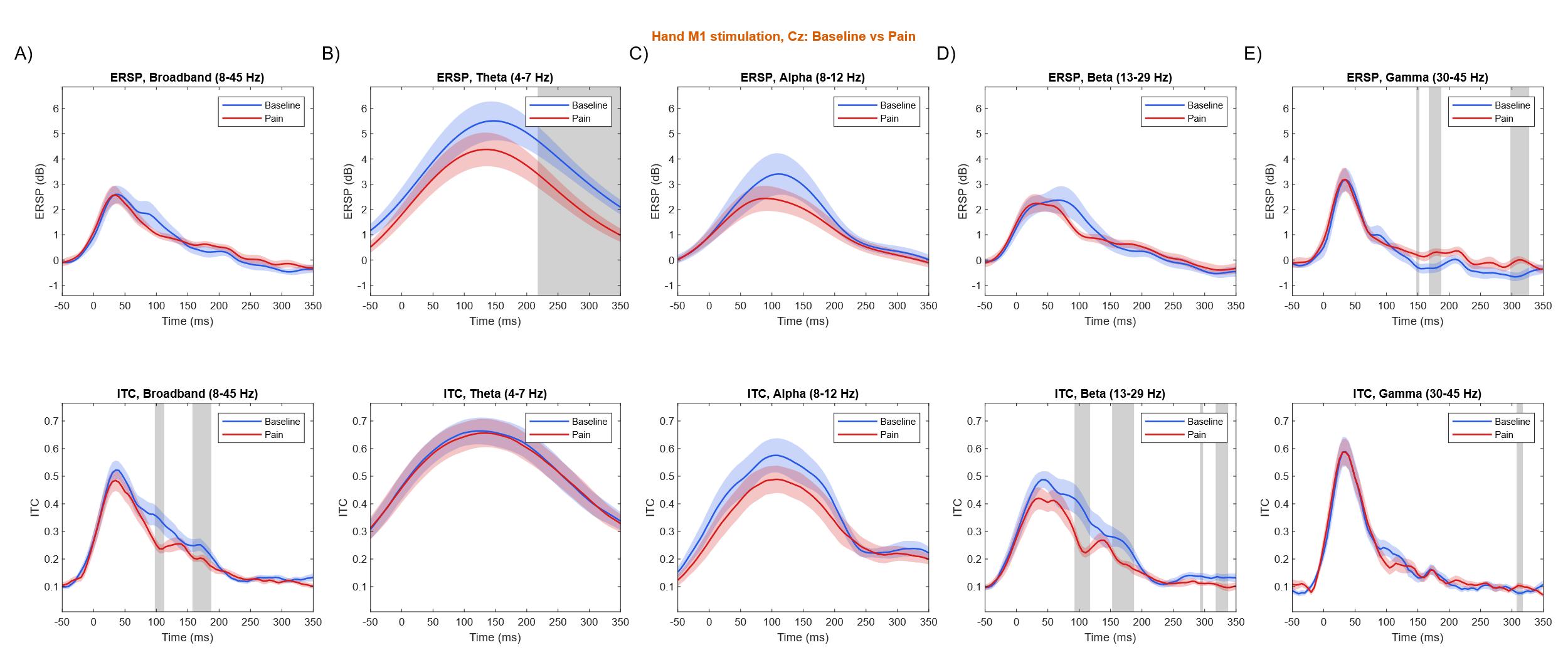

**Fig. S5b ERSP and ITC at Cz.** (b) Hand: ITC lower during Pain in the beta (95–115 and 155–185 ms; min p = .002) and broadband ranges (160–185 ms); theta ERSP lower at 220–350 ms (min p = .003).

Abbreviations: ERSP, event-related spectral perturbation; ITC, inter-trial coherence; M1, primary motor cortex; SE, standard error of the mean

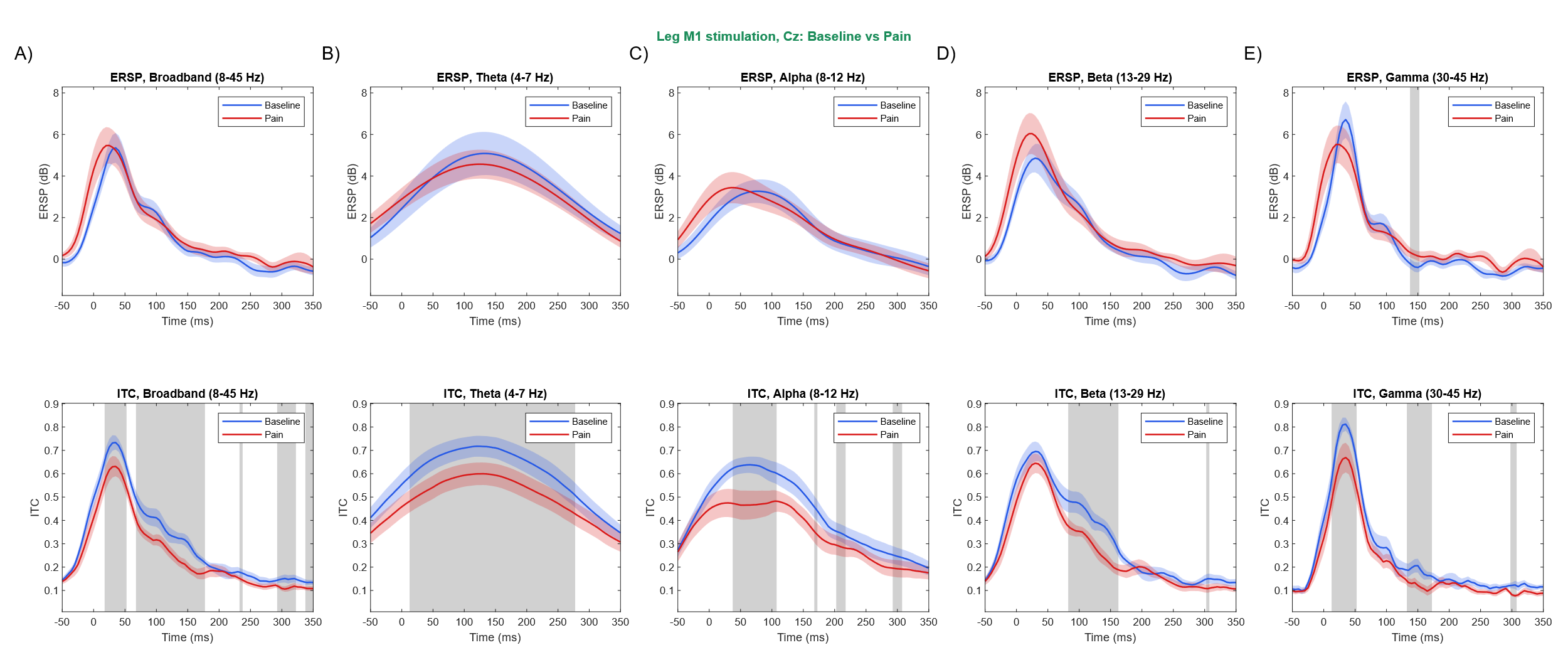

**Fig. S5c ERSP and ITC at Cz.** (c) Leg: ITC lower during Pain in every band, including theta (15–275 ms; min p < .001), broadband (70–175 ms; min p < .001), alpha (40–105 ms), and beta (85–160 ms; min p = .002).

Abbreviations: ERSP, event-related spectral perturbation; ITC, inter-trial coherence; M1, primary motor cortex; SE, standard error of the mean

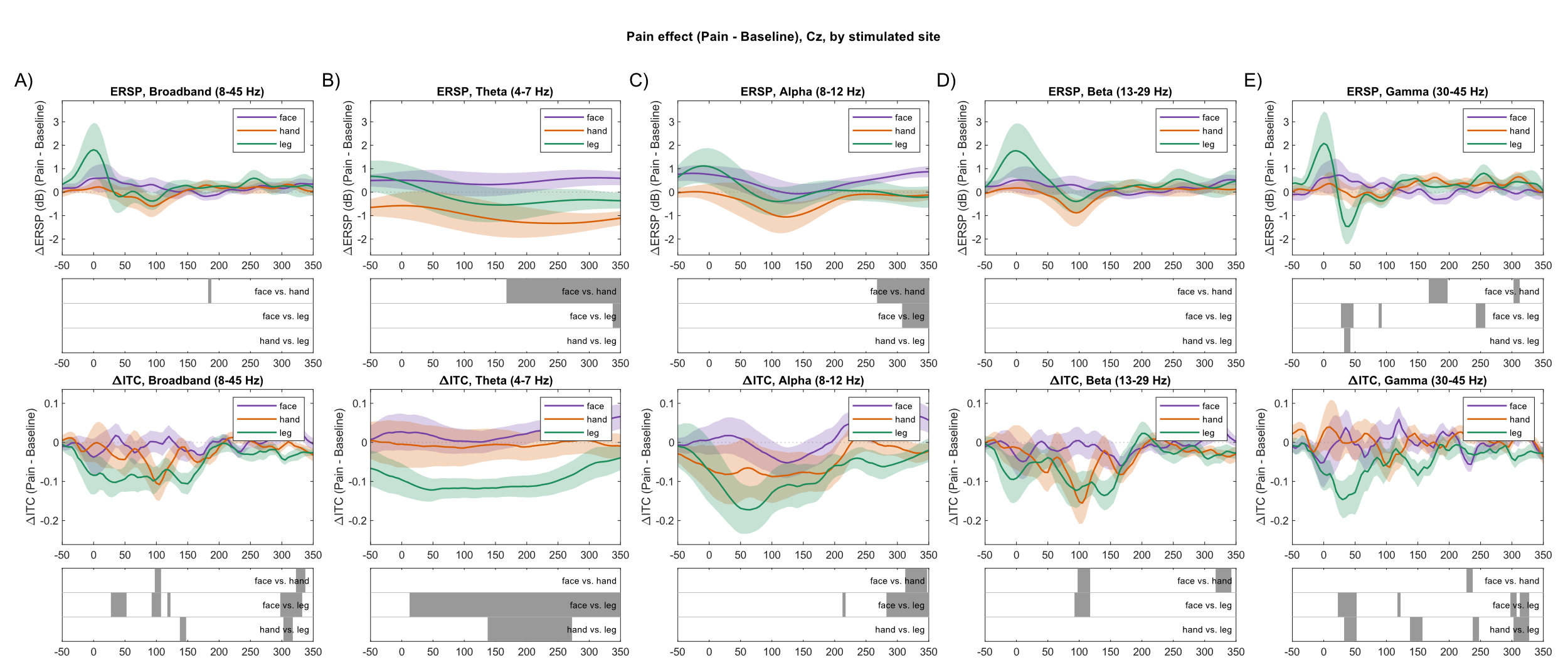

**Fig. S5d ERSP and ITC at Cz.** (d) The change in theta ITC differed between face and leg (15–350 ms; min p = .001) and between hand and leg (140–270 ms; min p = .021).

Abbreviations: ERSP, event-related spectral perturbation; ITC, inter-trial coherence; SE, standard error of the mean; Δ, change from Baseline to Pain (Pain − Baseline)

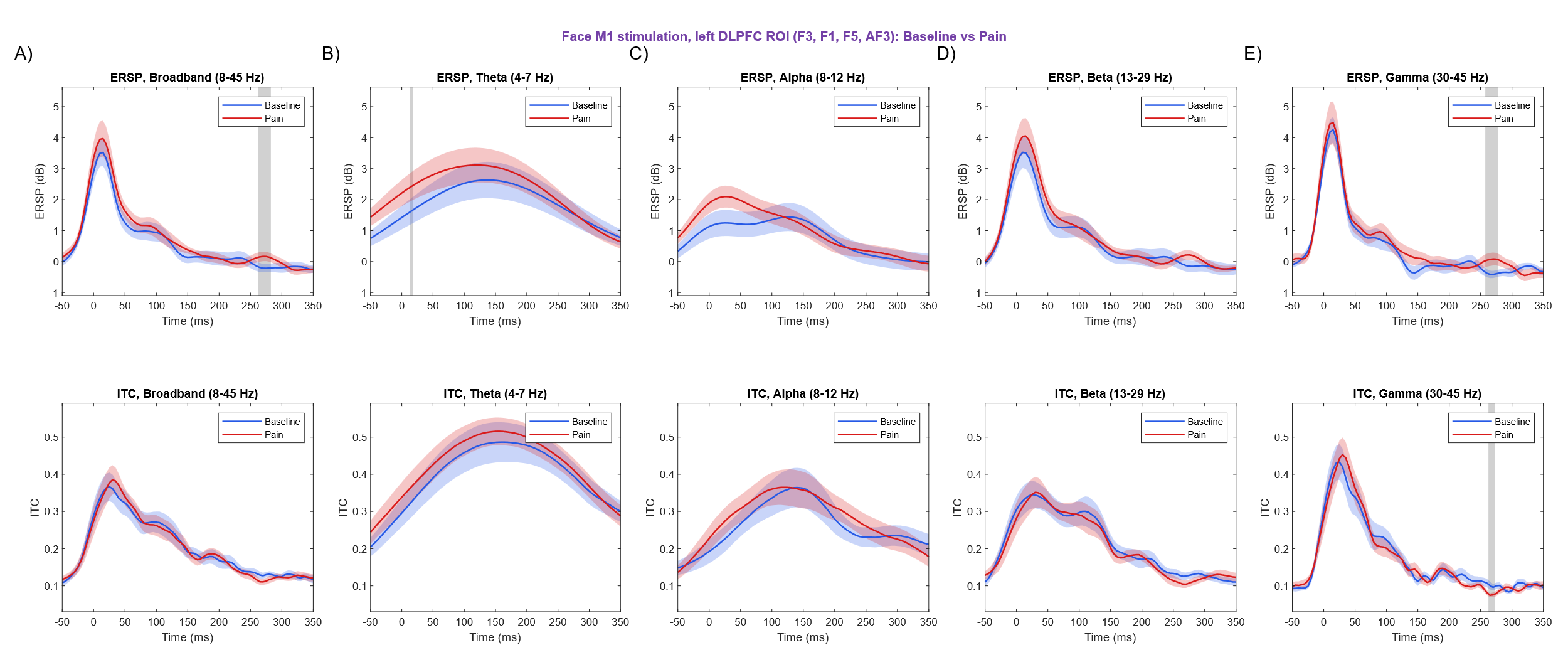

**Fig. S6a ERSP and ITC at the left DLPFC ROI (F3, F1, F5, AF3).** (a) Face: no segment of 25 ms or longer.

Abbreviations: DLPFC, dorsolateral prefrontal cortex; ERSP, event-related spectral perturbation; ITC, inter-trial coherence; M1, primary motor cortex; ROI, region of interest; SE, standard error of the mean

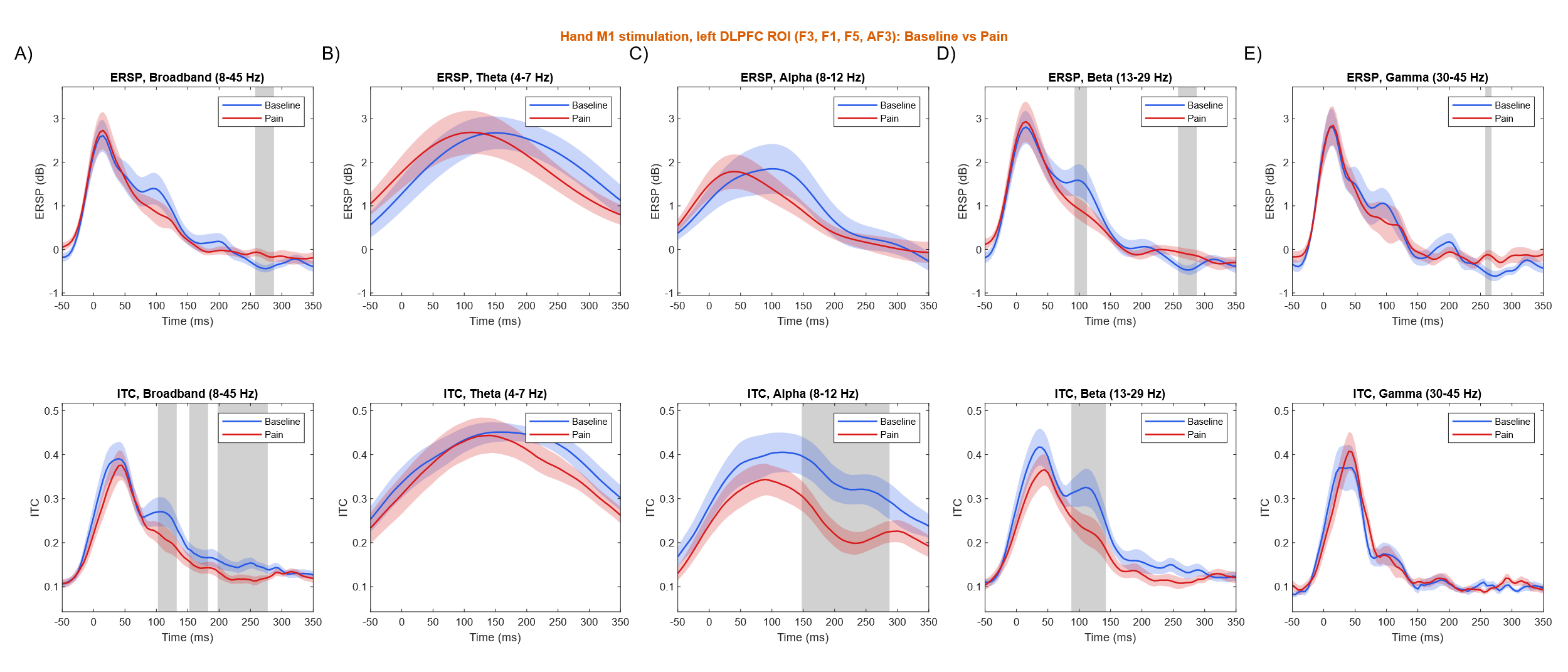

**Fig. S6b ERSP and ITC at the left DLPFC ROI (F3, F1, F5, AF3).** (b) Hand: ITC lower during Pain in the alpha (150–285 ms; min p < .001), beta (90–140 ms; min p = .003) and broadband ranges (105–130, 155–180, and 200–275 ms); broadband and beta ERSP higher at 260–285 ms (min p = .013).

Abbreviations: DLPFC, dorsolateral prefrontal cortex; ERSP, event-related spectral perturbation; ITC, inter-trial coherence; M1, primary motor cortex; ROI, region of interest; SE, standard error of the mean

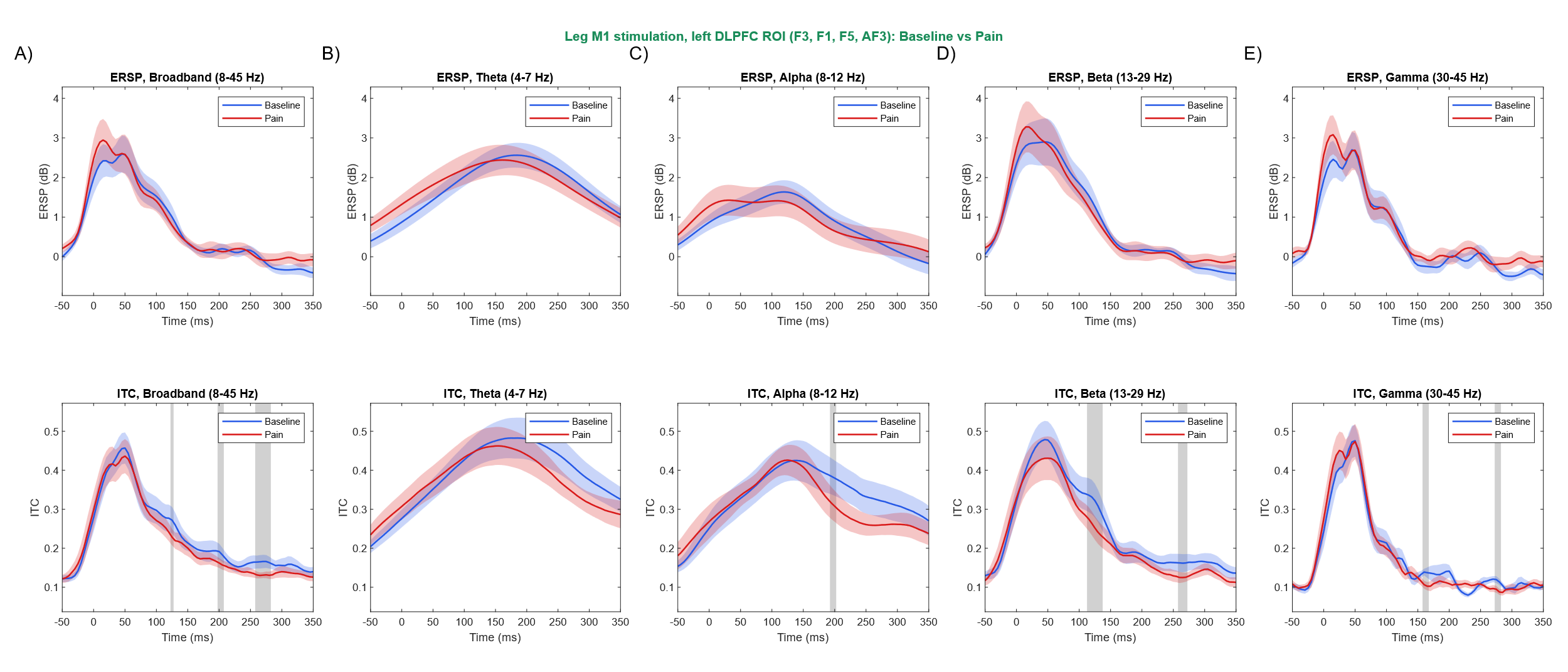

**Fig. S6c ERSP and ITC at the left DLPFC ROI (F3, F1, F5, AF3).** (c) Leg: beta ITC lower at 115–135 ms (min p = .016) and broadband ITC at 260–280 ms.

Abbreviations: DLPFC, dorsolateral prefrontal cortex; ERSP, event-related spectral perturbation; ITC, inter-trial coherence; M1, primary motor cortex; ROI, region of interest; SE, standard error of the mean

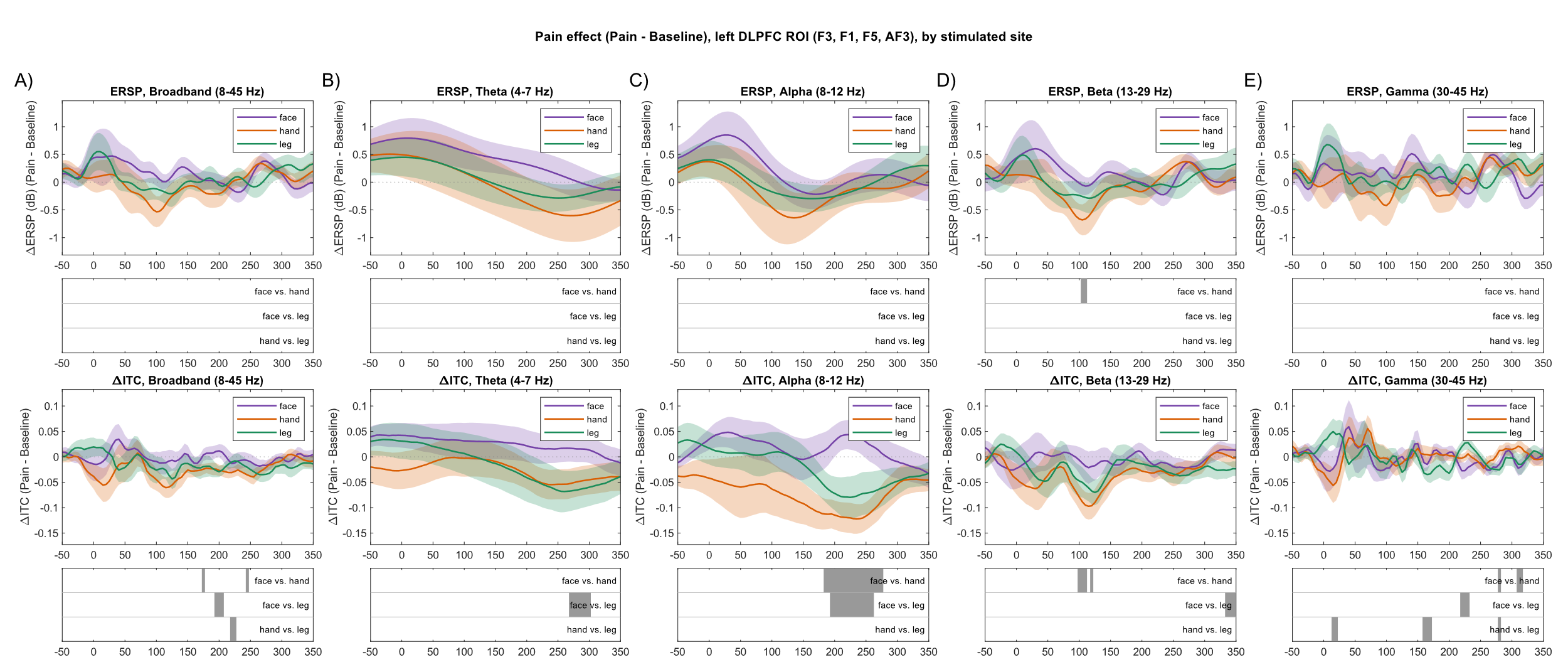

**Fig. S6d ERSP and ITC at the left DLPFC ROI (F3, F1, F5, AF3).** (d) The change in alpha ITC differed between face and hand (185–275 ms; min p < .001) and between face and leg (195–260 ms; min p = .003).

Abbreviations: DLPFC, dorsolateral prefrontal cortex; ERSP, event-related spectral perturbation; ITC, inter-trial coherence; ROI, region of interest; SE, standard error of the mean; Δ, change from Baseline to Pain (Pain − Baseline)

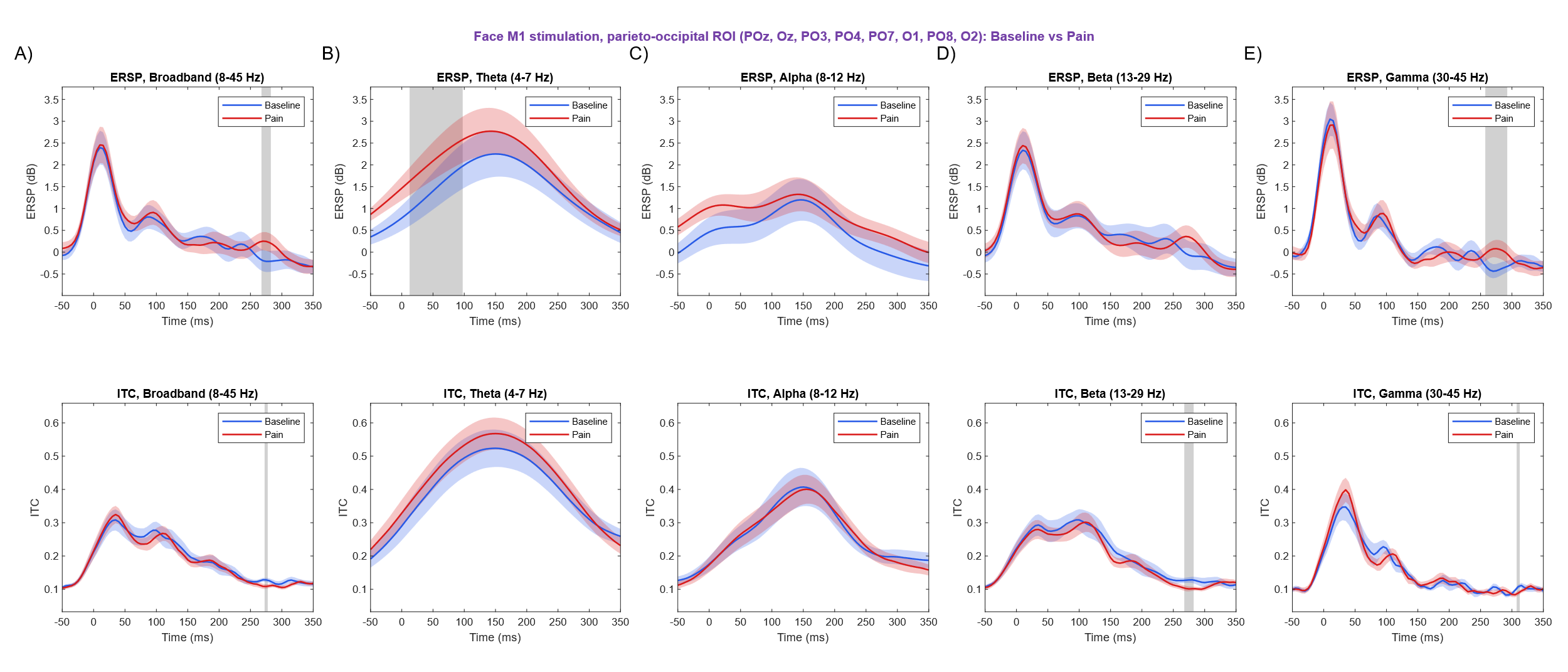

**Fig. S7a ERSP and ITC at the parieto-occipital ROI (POz, Oz, PO3, PO4, PO7, O1, PO8, O2; the three parieto-occipital clusters of De Martino et al.** (2024) **pooled).** (a) Face: theta ERSP higher during Pain at 15–95 ms (min p = .015) and gamma ERSP at 260–290 ms.

Abbreviations: ERSP, event-related spectral perturbation; ITC, inter-trial coherence; M1, primary motor cortex; ROI, region of interest; SE, standard error of the mean

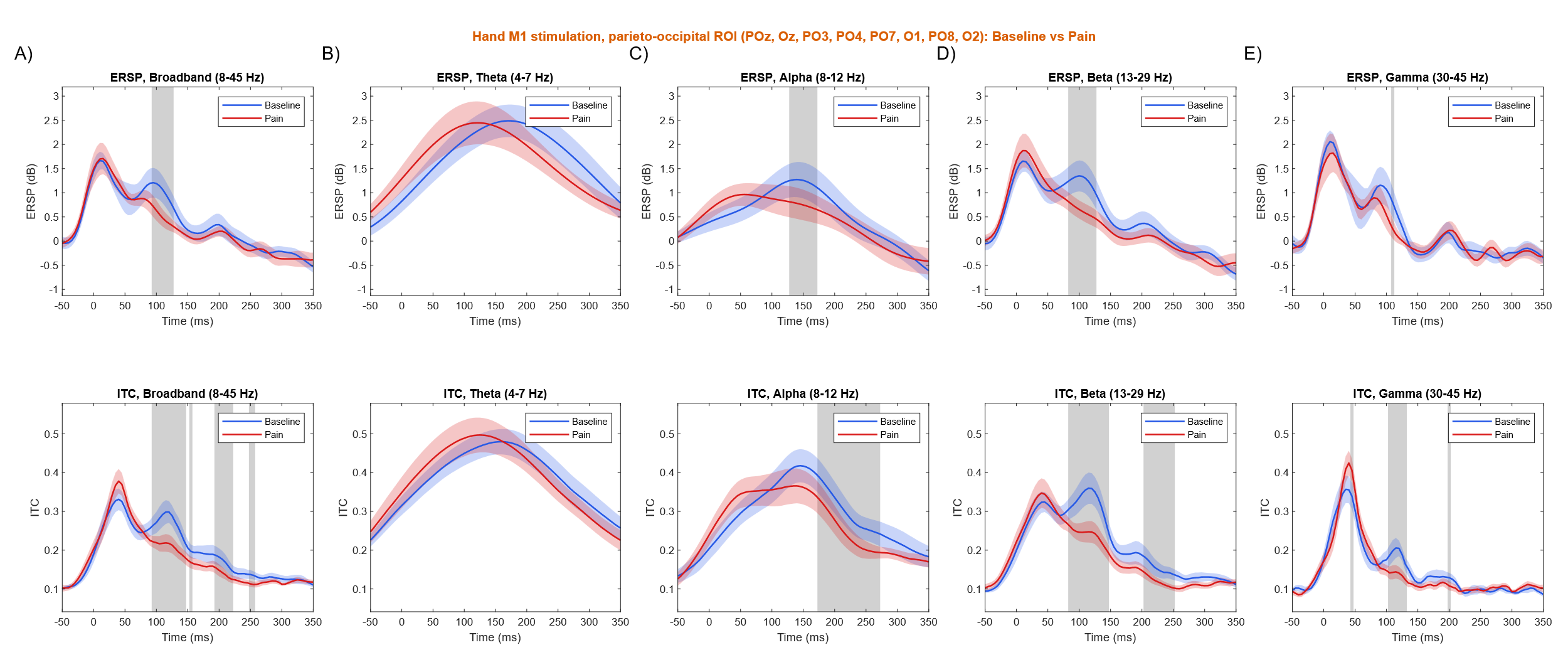

**Fig. S7b ERSP and ITC at the parieto-occipital ROI (POz, Oz, PO3, PO4, PO7, O1, PO8, O2; the three parieto-occipital clusters of De Martino et al.** (2024) **pooled).** (b) Hand: ITC lower during Pain in the beta (85–145 and 205–250 ms; min p < .001), broadband (95–145 and 195–220 ms; min p = .001), alpha (175–270 ms), and gamma ranges (105–130 ms); ERSP lower in the beta (85–125 ms; min p = .003), broadband (95–125 ms), and alpha ranges (130–170 ms).

Abbreviations: ERSP, event-related spectral perturbation; ITC, inter-trial coherence; M1, primary motor cortex; ROI, region of interest; SE, standard error of the mean

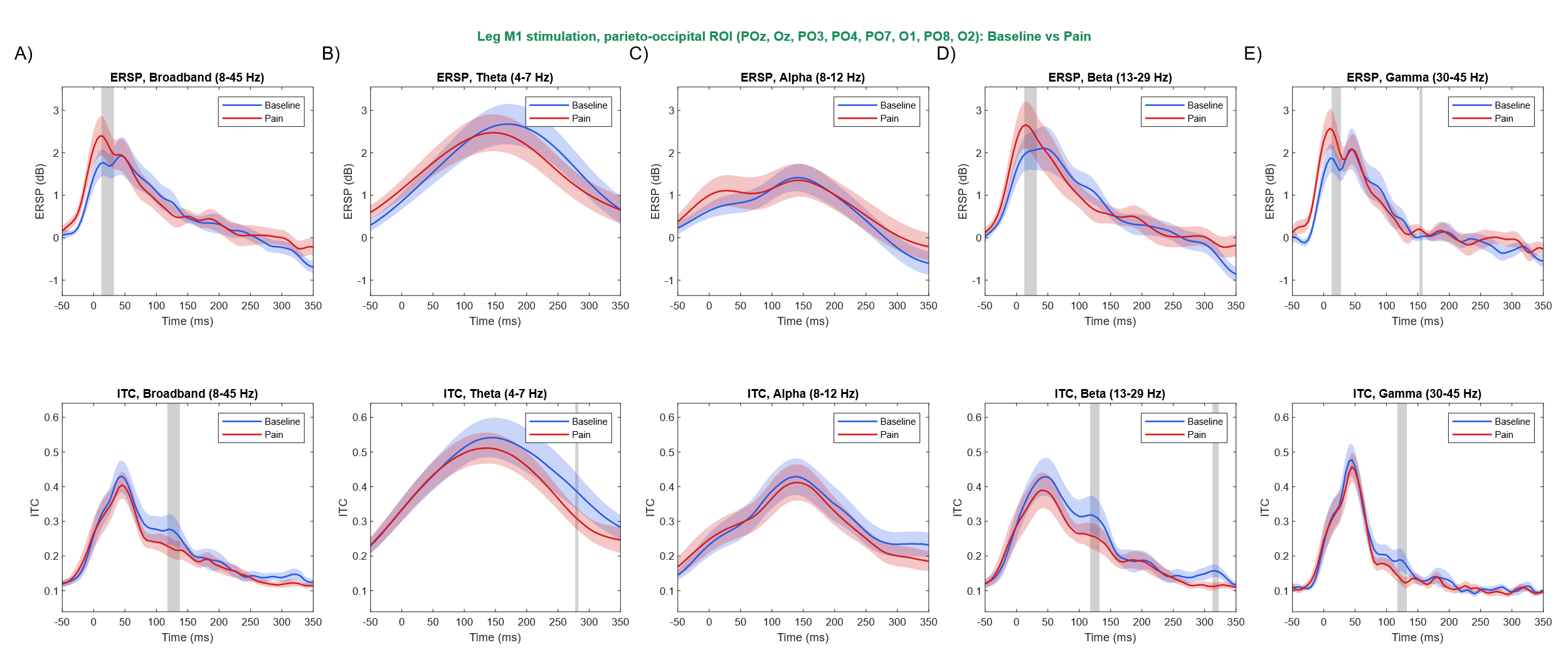

**Fig. S7c ERSP and ITC at the parieto-occipital ROI (POz, Oz, PO3, PO4, PO7, O1, PO8, O2; the three parieto-occipital clusters of De Martino et al.** (2024) **pooled).** (c) Leg: no segment of 25 ms or longer.

Abbreviations: ERSP, event-related spectral perturbation; ITC, inter-trial coherence; M1, primary motor cortex; ROI, region of interest; SE, standard error of the mean

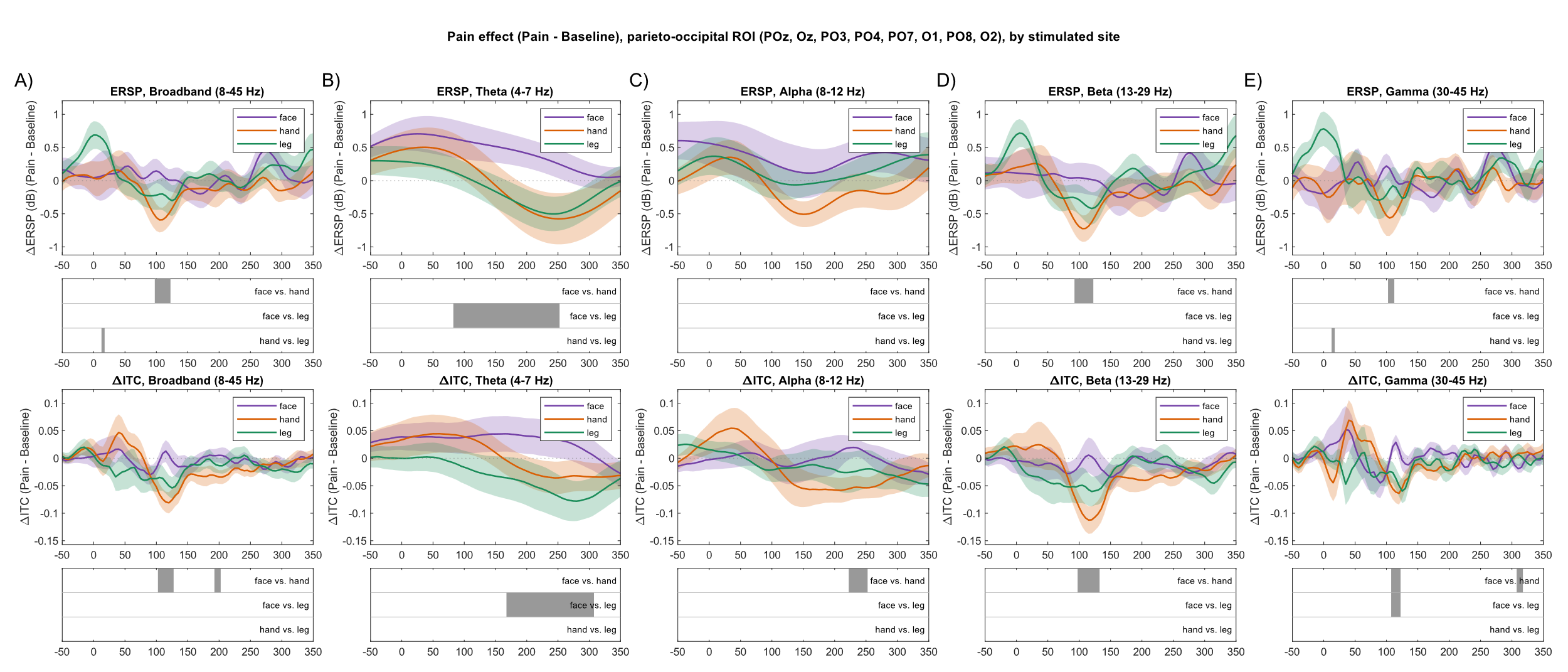

**Fig. S7d ERSP and ITC at the parieto-occipital ROI (POz, Oz, PO3, PO4, PO7, O1, PO8, O2; the three parieto-occipital clusters of De Martino et al.** (2024) **pooled).** (d) The change differed between face and hand in beta and broadband ITC and ERSP at about 95–130 ms (min p = .004), and between face and leg in theta ITC (170–305 ms) and theta ERSP (85–250 ms).

Abbreviations: ERSP, event-related spectral perturbation; ITC, inter-trial coherence; ROI, region of interest; SE, standard error of the mean; Δ, change from Baseline to Pain (Pain − Baseline)

#### Supplementary Results: individual differences in the ITC change

Individual differences were assessed for the Pain − Baseline change in beta ITC (13–29 Hz, all 62 electrodes, 70–190 ms; Supplementary Methods S2). The change was negative in 13 of 14 participants after hand stimulation (sign test p = .002) and in 12 of 14 after leg stimulation (p = .013), but in only 9 of 14 after face stimulation (p = .42; Fig. S8a). The change was moderately reliable across odd and even trials after hand (Spearman ρ = .56, p = .038; Spearman–Brown .72) and leg stimulation (ρ = .64, p = .015; .78), but not after face stimulation (ρ = .42, p = .14; .59; Fig. S8b). The whole-scalp measure agreed with the same measure at the local ROI (ρ = .69–.80). After hand stimulation, participants with higher overall beta ITC showed a larger decrease (Oldham's method: change vs mean of Baseline and Pain, ρ = −.64, p = .015; Fig. S8c); the same direction was not significant after face (ρ = −.46, p = .097) or leg stimulation (ρ = −.36, p = .20). The change was not related to heat pain or warm detection thresholds, rMT, PCS, PANAS, peak or trough pain ratings, or the position of the Pain block at the hand or leg site (all |ρ| ≤ .42, p ≥ .13), nor when the three sites were pooled (all |ρ| ≤ .23, p ≥ .15; Fig. S8d). After face stimulation, the change was larger when the face Pain block came later in the session (ρ = −.62, p = .023, n = 13), one of 36 uncorrected correlations. A participant's change at one site did not predict their change at another (face–hand ρ = .27, face–leg ρ = −.28, hand–leg ρ = .21; all p ≥ .33).

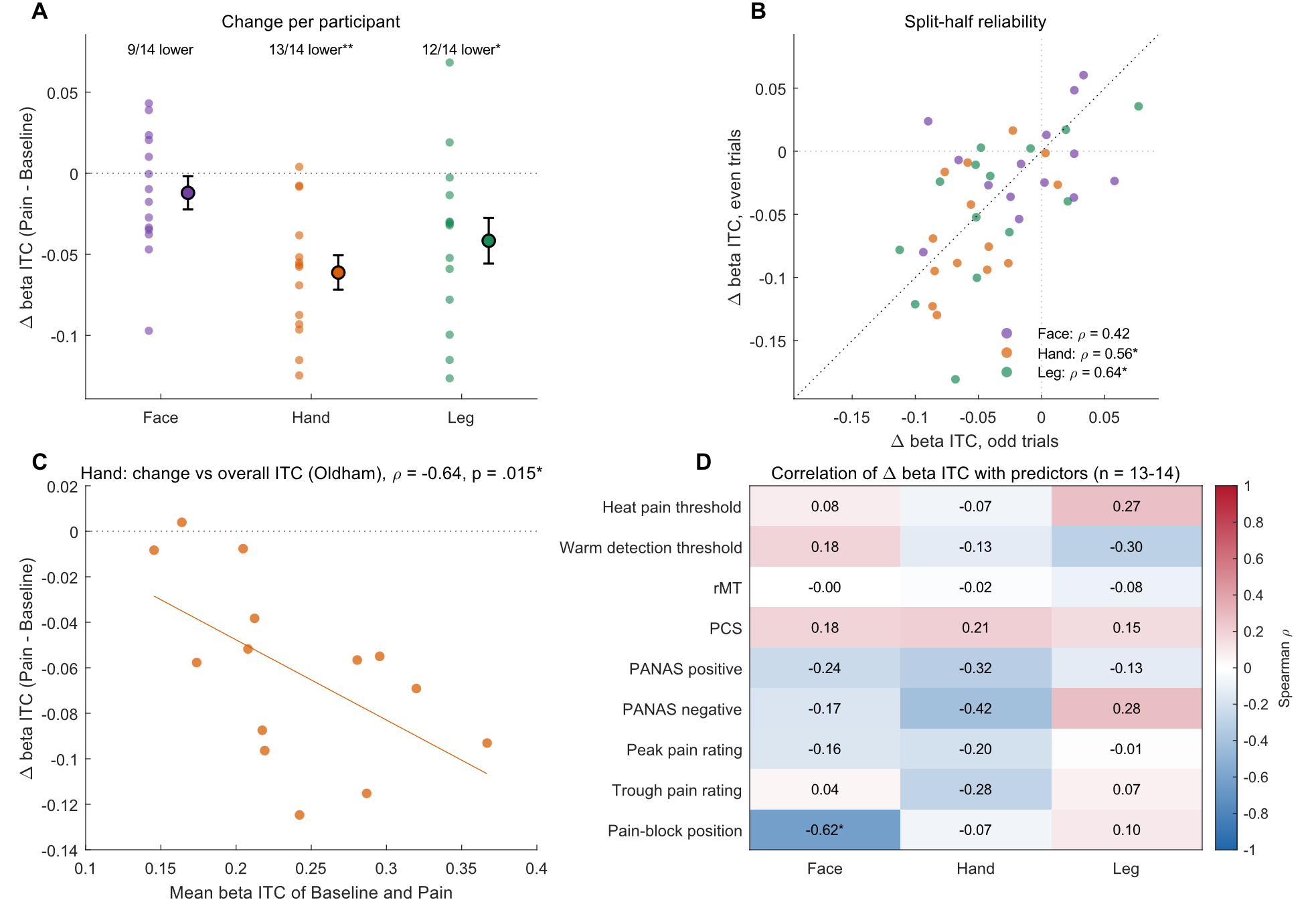

**Fig. S8 Individual differences in the pain-related change in beta ITC.** Change = Pain − Baseline beta ITC (13–29 Hz), mean of all 62 electrodes, 70–190 ms (the band and window of the strongest whole-scalp cluster, Fig. 14b). **(a)** Change for each participant (dots) and mean ± SE per site; the number of participants with a decrease is given above each site (sign test). **(b)** Split-half reliability: change computed from odd vs even trials (the trials used for the main analysis split in two); Spearman ρ per site. Dotted line: identity. **(c)** Hand: change plotted against the mean of Baseline and Pain ITC (Oldham's method, which avoids the bias of correlating a change with its own baseline). Line: least-squares fit for display. **(d)** Spearman ρ between the change and each predictor, per site (n = 14; n = 13 for Pain-block position at the face and leg). Pain ratings: mean over the four ratings of the block. Uncorrected p values; * p < .05, ** p < .01. Exploratory.

Abbreviations: ITC, inter-trial coherence; PANAS, Positive and Negative Affect Schedule; PCS, Pain Catastrophizing Scale; rMT, resting motor threshold; SE, standard error of the mean; Δ, change from Baseline to Pain (Pain − Baseline)

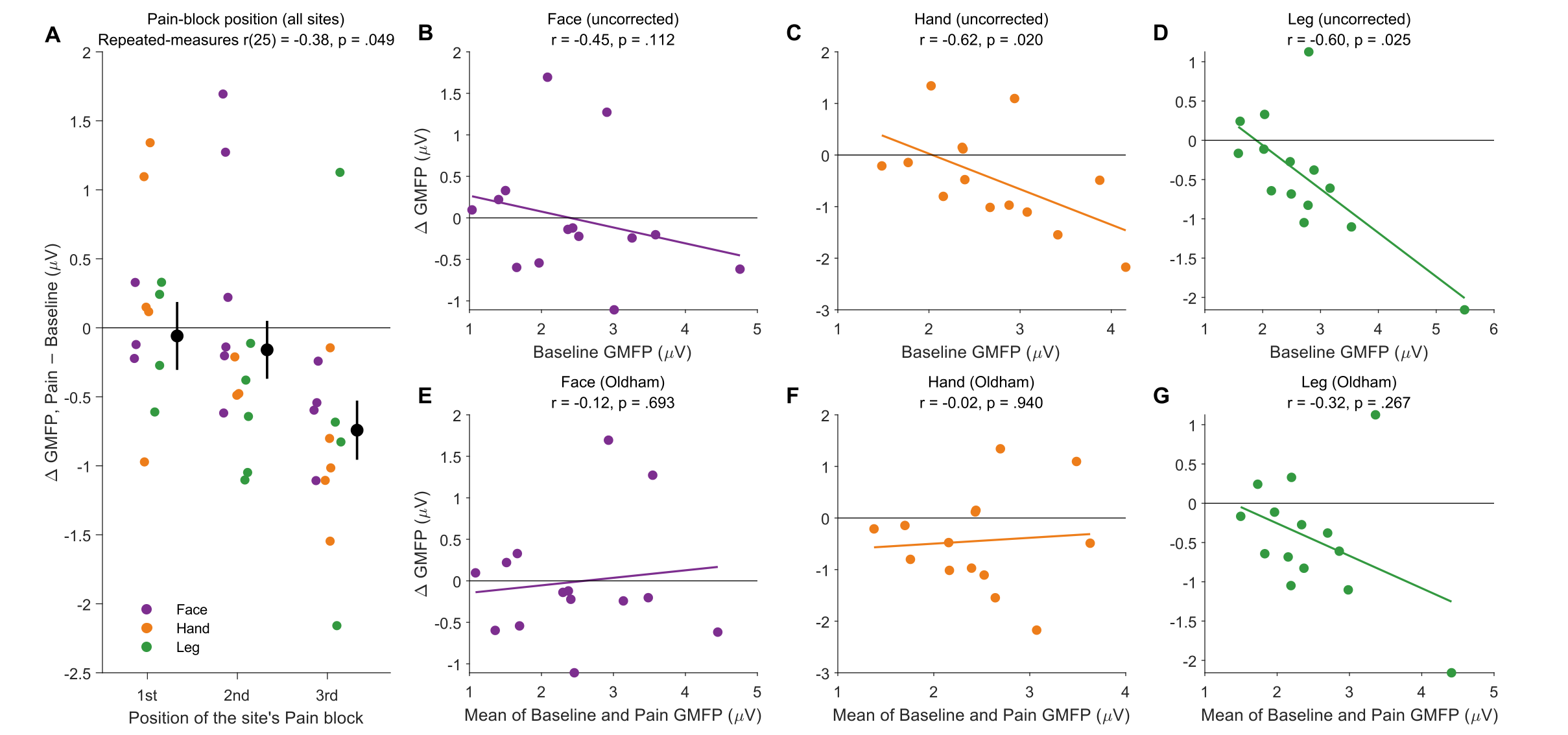

**Fig. S9 The Pain − Baseline change in GMFP depends on the position of the Pain block, not on the size of the Baseline response.** **(a)** Change in GMFP (15–300 ms) by the position of the site's Pain block within the Pain condition, pooled over sites (dots: participants, colored by site; black markers: mean ± SE per position). The later the Pain block, the larger the decrease (repeated-measures correlation r(25) = −.38, p = .049; 40 Pain blocks from 14 participants; mean change −0.06, −0.16 and −0.74 µV for the first, second, and third block). **(b–d)** Change in GMFP plotted against Baseline GMFP for the face, hand, and leg sites (face r = −.45, p = .112; hand r = −.62, p = .020; leg r = −.60, p = .025). Because Baseline enters both variables, this correlation is biased by regression to the mean. **(e–g)** The same with Oldham's correction: change plotted against the mean of Baseline and Pain GMFP (face r = −.12, p = .69; hand r = −.02, p = .94; leg r = −.32, p = .27). Spearman correlations, uncorrected; n = 14 per site. Lines are least-squares fits for display.

Abbreviations: GMFP, global mean field power; SE, standard error of the mean

#### Supplementary Results: contralateral M1 responses and interhemispheric signal propagation

**Stimulated and contralateral activity.** TMS-evoked activity was recorded over the stimulated (left) M1 and the homologous contralateral (right) M1 for each site (Supplementary Methods S1; Fig. S10a–c).

Stimulated M1: activity did not differ between Pain and Baseline at any site (face 1.93 ± 1.90 vs 1.90 ± 1.91 µV, p = .91; hand 2.06 ± 1.04 vs 1.61 ± 0.85 µV, t(13) = −1.74, p = .105; leg 2.83 ± 1.70 vs 2.58 ± 2.24 µV, p = .58; Fig. S10d).

Contralateral M1: activity did not differ significantly between Pain and Baseline after face (1.40 ± 1.16 vs 1.26 ± 1.03 µV; t(13) = −2.06, p = .060), hand (p = .90) or leg stimulation (p = .25; Fig. S10e).

Contralateral vs stimulated M1: at Baseline, contralateral activity was numerically lower than stimulated activity after hand (−0.43 ± 0.88 µV; t(13) = −1.85, p = .087) and face stimulation (−0.53 ± 1.17 µV; p = .115). During Pain, this difference was absent after hand stimulation (+0.05 ± 0.53 µV; p = .72).

**ISP.** ISP did not differ significantly between Pain and Baseline after hand (0.88 ± 0.34 vs 1.09 ± 0.34; t(13) = 2.13, p = .053, d_z_ = 0.57; Wilcoxon p = .068), face (1.05 ± 0.82 vs 0.92 ± 0.50; p = .43) or leg stimulation (0.98 ± 0.27 vs 1.00 ± 0.37; p = .89; Fig. S10f), and the change in ISP did not differ between site pairs (face vs hand p = .105; face vs leg p = .36; hand vs leg p = .21). For the leg, stimulated and contralateral electrodes lie on either side of the midline and ISP remained close to 1 in both conditions; because the leg area projects to the scalp over the opposite hemisphere (see Section 2.6), the right-hemisphere electrodes may also record the stimulated representation, so the leg ISP is not interpretable.

**Stimulated vs contralateral change (hemisphere × condition).** After hand stimulation, the Pain − Baseline change was larger over the stimulated M1 (−0.45 ± 0.96 µV) than over the contralateral M1 (+0.04 ± 1.12 µV; t(13) = −2.35, p = .035). The confidence interval of the contralateral change was wide (95% CI −0.61 to +0.69 µV; Baseline 1.62 µV), so a contralateral change of similar size to the stimulated-side change cannot be excluded. After face stimulation, the changes did not differ between hemispheres (stimulated −0.03 µV, contralateral −0.14 µV; t(13) = 0.38, p = .71; contralateral 95% CI −0.28 to +0.01 µV), and neither did they after leg stimulation (−0.26 and −0.40 µV; t(13) = 0.54, p = .60).

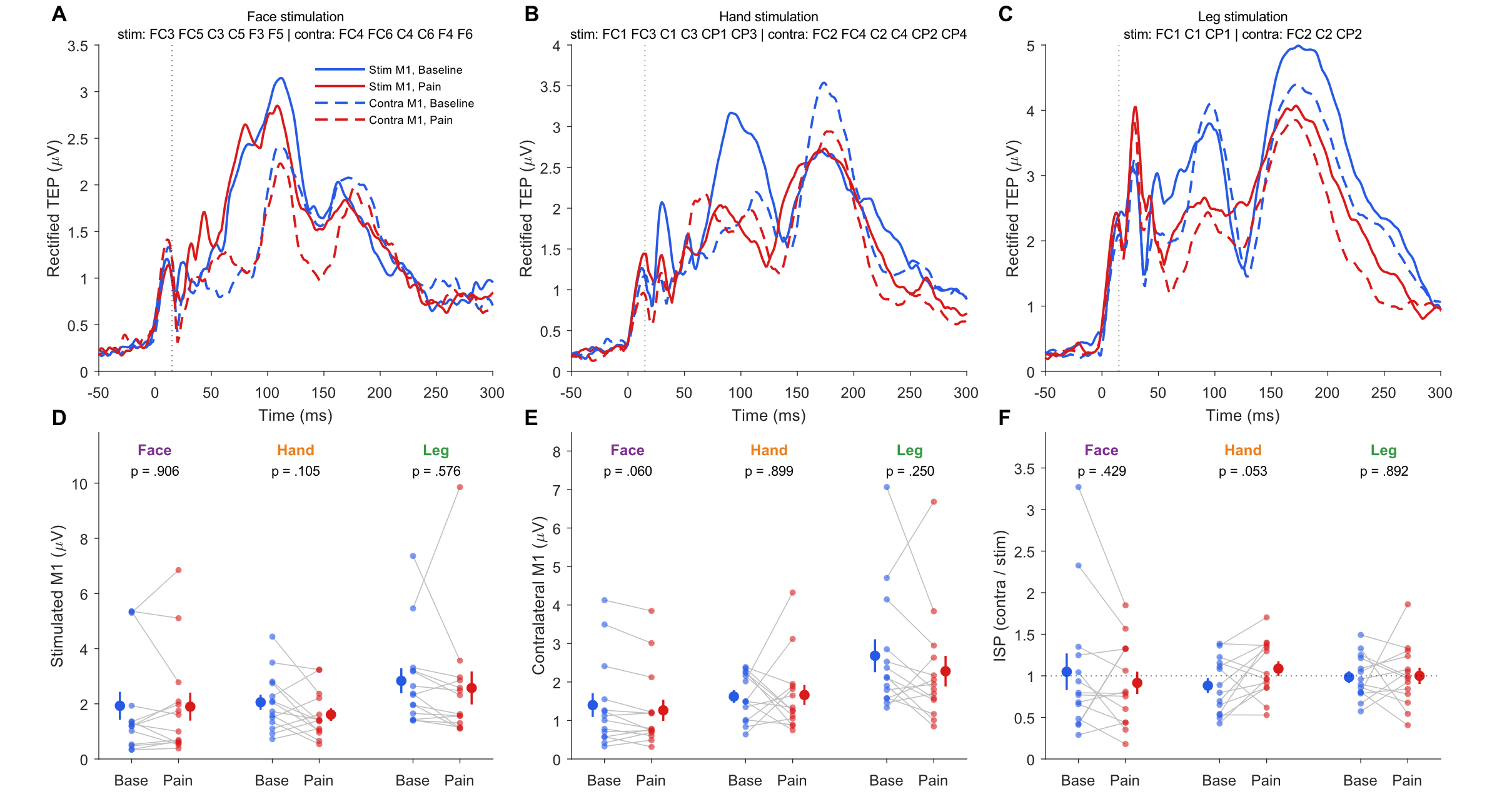

**Fig. S10 Responses over the stimulated and contralateral M1 and interhemispheric signal propagation during Baseline and Pain.** **(a–c)** Rectified TEP over the stimulated (left) M1 (solid lines) and the contralateral (right) M1 (dashed lines) after face (a), hand (b) and leg (c) stimulation; Baseline in blue, Pain in red. Electrodes are given above each panel. **(d, e)** Mean rectified amplitude over the stimulated M1 (15–150 ms; d) and the contralateral M1 (20–160 ms; e) for each participant (small dots; gray lines connect a participant's Baseline and Pain values); large markers show mean ± SE. **(f)** Interhemispheric signal propagation (ISP = contralateral / stimulated activity); the dotted line marks ISP = 1. **Statistics:** paired-sample t-tests, Pain vs Baseline, uncorrected; n = 14. The leg electrodes (paramedian, on either side of the midline) are an adaptation for the mesial leg representation. TEP baseline correction: −100 to −10 ms. * p < .05, ** p < .01, *** p < .001.

Abbreviations: Base, Baseline; contra, contralateral; M1, primary motor cortex; SE, standard error of the mean; stim, stimulated; TEP, TMS-evoked potential; TMS, transcranial magnetic stimulation
